# PhotoBayes: a Bayesian inference tool that shows how precisely individual photosynthetic parameters can be estimated from experimental measurements

**DOI:** 10.64898/2026.12.04.771178

**Authors:** Uriel G. Pérez-Guerrero, Andres Christen, Antonio Capella, Horacio Paz, Aarón I. Vélez-Ramírez

## Abstract

Photosynthetic parameters are inferred by fitting the Farquhar–von Caemmerer–Berry model to dose-response curves. Different parameter sets can predict identical responses. Bayesian analysis considers all parameter combinations consistent with the data and measurement error. Studies have overlooked how the number of jointly estimated parameters and protocol-specific measurement error affect uncertainty. We developed PhotoBayes, a Bayesian tool that infers the posterior from paired CO_2_ and light response curves. We tested PhotoBayes on synthetic and experimental data and used PhoTorch as a non-Bayesian benchmark. Using empty-chamber calibrations, we found that the RACiR error was 2–8 times greater than the steady-state light response error. In synthetic data, the 95% posterior intervals generally contained the true values, including those for weakly constrained parameters. *V_c_* _max_, *R_d_*, and *α* were well inferred, while *θ* and *J*_max_ were not. *T_p_* _max_ was only estimated as a lower bound. PhoTorch reproduced the dose-response curves equally well, but its point estimate could be far from the true value for several parameters. In wheat plants, the posteriors resolved *α* well, while *T_p_* _max_ was typically determined only as a lower bound. Quantifying uncertainty shows which biochemical parameters can be resolved sufficiently for comparisons across leaves and, potentially, across populations, phenotypes or species.

## 1 Introduction

To study variation in leaf photosynthesis, we need more than a measurement of net CO_2_ exchange rate; we need to relate the observed rates to the biochemical and biophysical processes that drive them. The Farquhar–von Caemmerer–Berry (FvCB) model provides a quantitative link between net CO_2_ assimilation rate in C_3_ leaves and the underlying biochemical processes [Farquhar et al., 1980]. Extensions of the model incorporate triose phosphate utilization (*A_p_*), alongside Rubisco carboxylation (*A_c_*) and electron transport (*A_j_*), as potential rate-limiting steps for assimilation [Busch et al., 2024]

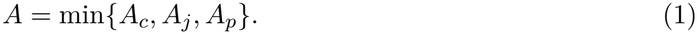

Gas exchange systems measure CO_2_ and water vapor concentrations and the resulting net fluxes across the leaf chamber; they do not directly measure the intrinsic biochemical processes that the FvCB model defines as parameters. Instead, they measure dose-response curves of net CO_2_ assimilation rate against intercellular CO_2_ mole fraction (*C_i_*) and incident photosynthetically active irradiance (*I*). These measurements are then used to fit the model and infer the parameters [Busch et al., 2024]. In the basic 3-limitation FvCB model, the inferred parameters include maximum Rubisco carboxylation capacity (*V_c_* _max_), maximum electron transport rate (*J*_max_), maximum triose phosphate utilization rate (*T_p_* _max_), and the rate of mitochondrial respiratory CO_2_ release in the light (*R_d_*). The light response parameter *α* combines leaf absorptance, the partitioning of absorbed photons to PSII, and the maximum quantum efficiency of PSII electron transport. Finally, *θ* is a curvature parameter with no biochemical interpretation [Busch et al., 2024].

The uncertainty and physiological significance of parameter estimates depend on the model’s mechanistic representation of photosynthesis, the quality and type of data available for parameter estimation, and the mathematical procedure used to infer them. For example, using *C_i_* in place of the chloroplastic CO_2_ mole fraction (*C_c_*) implicitly assumes infinite mesophyll conductance and yields *’apparent’* parameter estimates that reflect not only the biochemical capacity for photosynthesis but also the resistance to CO_2_ diffusion from the intercellular air spaces to the chloroplasts [Busch et al., 2024]. Concurrent chlorophyll fluorescence measurements can provide additional information on the PSII electron transport rate beyond gas-exchange measurements alone. For instance, Yin et al. [2009] showed that combining gas exchange and fluorescence data yields a more robust estimate of photosynthetic parameters in wheat. In this study, we keep the model fixed and focus on the mathematical procedure used to infer the parameters and on one aspect of the model’s mechanistic representation of photosynthesis that is often overlooked: the measurement error of each gas-exchange protocol.

As the interpretability of any fitted parameter depends on the observations constraining it and the assumptions imposed during fitting, particular caution is required when using the inferred parameters to compare species or genotypes, attribute a response to a physiological mechanism, or feed values into crop models [Patrick et al., 2009; Yin et al., 2022]. If we take a parameter estimate weakly inferred from data and treat it as precise, we may interpret underlying uncertainty as a real biological difference. Similarly, when a single fitted parameter vector is used as input for crop model forward calculations, its uncertainty is lost. Assessing how much each parameter is informed by the observations, and how much uncertainty remains in its inferred value, is therefore essential in any physiological analysis.

Most fitting procedures return a single parameter vector, the one that minimizes a (possibly weighted) sum of squared residuals or, equivalently under Gaussian errors, maximizes a likelihood. Even an exact optimum can leave individual parameters weakly constrained: several different parameter combinations can produce model predicted A values that are practically indistinguishable under the measurement conditions. This is a practical identifiability problem, and close agreement between fitted and observed curves does not reveal it. Xiao et al. [2021] showed that, for the FvCB model, parameter uncertainty can be large.

Available fitting tools differ in their model assumptions, optimization procedures, and how they treat uncertainty. Many perform staged procedures that estimate a subset of parameters and then carry those estimates into subsequent fits, so later steps cannot correct earlier estimates (Section 4.6). The Excel spreadsheet published by Sharkey et al. [2007] requires the user to specify which biochemical process is limiting at each point on the *A*–*C_i_* curve. In contrast, the default fitting routine in Plantecophys [Duursma, 2015] automatically identifies transitions between limitations from the fitted component rates. Across four C_3_ crops, Wei et al. [2026] found that the choice of which rate is limiting and how mesophyll conductance is treated were the two main sources of variation in parameter estimates across fitting configurations. Some tools also report uncertainty; for example, PhotoGEA [Lochocki et al., 2025] goes further and computes non-Gaussian, likelihood-based confidence intervals for the parameters of each *A*–*C_i_* curve. These intervals, however, describe each parameter separately; they do not provide a joint distribution over all parameters that preserves their trade-offs or interdependencies and can be propagated into model predictions.

Bayesian inference offers a natural way to obtain such a joint distribution. Bayesian inference of FvCB model parameters is well documented. For instance, Patrick et al. [2009] developed a hierarchical Bayesian approach to estimate parameters from combined CO_2_ response and light response data. They showed that including light response data yields better estimates of respiration parameters and allows more explicit quantification of parameter uncertainty. More recently, Xiao et al. [2021] combined gas exchange and chlorophyll fluorescence data in a Bayesian framework. They validated their approach with both synthetic and real rice data and showed how posterior distributions can assess parameter identifiability and guide experimental design. Two aspects, however, have received less attention. First, the measurement-error model in the likelihood is usually assumed rather than measured; Xiao et al. [2021], for example, used a fixed assimilation error scale. Because the error scale sets how strongly each residual is weighted, an underestimated error yields posterior distributions that are too narrow. Second, to our knowledge, no study has systematically quantified how identifiability degrades as more parameters are inferred jointly from the standard paired *A*–*C_i_* and *A*–*I* curves.

Bayesian inference combines a prior probability density function (PDF) for the parameter vector with the data likelihood to obtain a joint posterior PDF, which describes parameter uncertainty [van de Schoot et al., 2021]. Markov chain Monte Carlo (MCMC) methods draw samples from this posterior, from which marginal distributions of individual parameters and model predictions are readily obtained (Section 2.6). The width and shape of each marginal posterior PDF show how strongly the data constrain that parameter, and a marginal posterior PDF can remain broad relative to its prior even when the joint fit has very low residual error. When the priors are uniform over wide, physiologically plausible ranges, the contraction of each marginal posterior PDF relative to its prior provides a direct measure of identifiability.

Here we present PhotoBayes, a Python tool that jointly infers FvCB parameters from paired *A*–*C_i_* and *A*–*I* curves using the t-walk MCMC sampler [Christen and Fox, 2010]. Its likelihood is built on protocol-specific measurement errors, which we characterized experimentally with empty-chamber measurements for steady-state light response curves and for rapid *A*–*C_i_* (RACiR) curves. Using paired synthetic curves generated from known parameter values, we inferred six nested parameter sets: starting with *V_c_* _max_, we added *R_d_*, *α*, *θ*, *J*_max_ and *T_p_* _max_ one at a time, inferring all free parameters jointly at each step. This design quantifies how identifiability changes as the inferred parameter vector grows. We repeated the full six-parameter inference for two further synthetic scenarios and, as a proof of concept, applied it to 36 wheat plants from 12 lines of the High Biomass Association Panel I Molero et al. [2019].

As a point-estimation benchmark, we used PhoTorch [Lei et al., 2025], which uses PyTorch optimization routines [Paszke et al., 2019] to fit the *A*–*C_i_* and *A*–*I* curves from the same leaf simultaneously, with biochemical and light-response parameters shared between the two curves. Because it avoids staged fitting, PhoTorch is a favorable case for point estimation, so the differences we observe reflect what a single fitted parameter vector cannot convey rather than shortcomings of staged procedures. The two tools describe uncertainty in different ways: PhotoBayes returns a posterior distribution conditional on one observed dataset, whereas for PhoTorch we estimated the variation of its estimates by refitting 250 simulated repetitions of the same leaf. We show that both tools reproduce the observed responses closely even when some parameters are weakly constrained, and that the posterior distribution reveals which parameters the data actually resolve. We therefore advise against interpreting physiological differences from fitted point estimates alone, without considering the uncertainty in each parameter.

## 2 Materials and Methods

### 2.1 Reference photosynthesis model

Throughout this study, we use the three-limitation C_3_ photosynthesis model of Farquhar, von Caemmerer and Berry (FvCB) [Farquhar et al., 1980; von Caemmerer, 2000], implemented in PhotoBayes as model GEX-018. The nomenclature follows Busch et al. [2024]; all symbols and their units are listed in Table 1. Net CO_2_ assimilation is the minimum of the three component rates (Eq. 1),

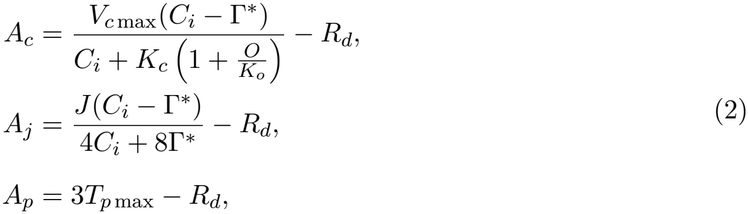

where the electron transport rate *J* depends on incident irradiance through a non-rectangular hyperbola,

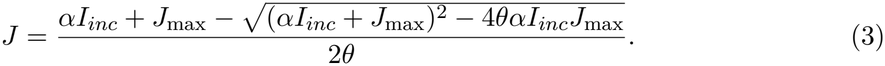

**Table 1:** Symbols used in the photosynthesis model equations.

| **Symbol** | **Description** | **Units** |
|---|---|---|
| *A* | Net CO<sub>2</sub> assimilation rate | *μ*mol m<sup>−2</sup> s<sup>−1</sup> |
| *A<sub>c</sub>* | Rubisco-limited net CO<sub>2</sub> assimilation rate | *μ*mol m<sup>−2</sup> s<sup>−1</sup> |
| *A<sub>j</sub>* | Electron-transport-limited net CO<sub>2</sub> assimilation rate | *μ*mol m<sup>−2</sup> s<sup>−1</sup> |
| *A<sub>p</sub>* | Triose phosphate utilization-limited net CO<sub>2</sub> assimila-tion rate | *μ*mol m<sup>−2</sup> s<sup>−1</sup> |
| *A*<sub>**Θ**</sub> | Net CO<sub>2</sub> assimilation predicted by Eqs. 1, 2 and 4–3 as a function of *C<sub>i</sub>*, *I<sub>inc</sub>* and *T<sub>leaf</sub>* for parameter vector **Θ** | *μ*mol m<sup>−2</sup> s<sup>−1</sup> |
| *A<sup>obs</sup><sub>C<sub>i</sub>,k</sub>* | Observed net CO<sub>2</sub> assimilation for the *k*th *A*-*C<sub>i</sub>* obser-vation | *μ*mol m<sup>−2</sup> s<sup>−1</sup> |
| *A<sup>obs</sup><sub>I,j</sub>* | Observed net CO<sub>2</sub> assimilation for the *j*th *A*-*I* observa-tion | *μ*mol m<sup>−2</sup> s<sup>−1</sup> |
| *μ<sub>C<sub>i</sub>,k</sub>*(**Θ**) | Conditional mean assimilation predicted for the *k*th *A*-*C<sub>i</sub>* observation | *μ*mol m<sup>−2</sup> s<sup>−1</sup> |
| *μ<sub>I,j</sub>*(**Θ**) | Conditional mean assimilation predicted for the *j*th *A*-*I* observation | *μ*mol m<sup>−2</sup> s<sup>−1</sup> |
| *A<sub>k</sub>* | Apparent assimilation caused by diffusion leakage | *μ*mol m<sup>−2</sup> s<sup>−1</sup> |
| **Θ** | Vector of inferred model parameters | Parameter-specific |
| Θ<sub>*i*</sub> | The *i*th element of **Θ** | Parameter-specific |
| *n*<sub>Θ</sub> | Number of parameters inferred jointly in **Θ** for a given fit | Dimensionless |
| Θ<sub>*i*,low</sub> | Lower bound of the uniform prior for Θ<sub>*i*</sub> | Parameter-specific |
| Θ<sub>*i*,high</sub> | Upper bound of the uniform prior for Θ<sub>*i*</sub> | Parameter-specific |
| *ε<sub>C<sub>i</sub>,k</sub>* | Additive measurement error for the *k*th *A*-*C<sub>i</sub>* observa-tion | *μ*mol m<sup>−2</sup> s<sup>−1</sup> |
| *ε<sub>I,j</sub>* | Additive measurement error for the *j*th *A*-*I* observation | *μ*mol m<sup>−2</sup> s<sup>−1</sup> |
| *σ<sub>C<sub>i</sub>,k</sub>* | Standard deviation of the Gaussian measurement error for the *k*th *A*-*C<sub>i</sub>* observation | *μ*mol m<sup>−2</sup> s<sup>−1</sup> |
| *σ<sub>I,j</sub>* | Standard deviation of the Gaussian measurement error for the *j*th *A*-*I* observation | *μ*mol m<sup>−2</sup> s<sup>−1</sup> |
| **x** | Combined *A*-*C<sub>i</sub>* and *A*-*I* assimilation dataset used for inference | *μ*mol m<sup>−2</sup> s<sup>−1</sup> |
| *L*(**x** \| **Θ**) | Likelihood of the observed assimilation data given **Θ** | Probability den-sity |
| *p*(**Θ**) | Prior density for **Θ** | Probability den-sity |
| *p*(**Θ** \| **x**) | Posterior density for **Θ** given the data | Probability den-sity |
| *C<sub>i</sub>* | Intercellular CO<sub>2</sub> mole fraction | *μ*mol CO<sub>2</sub> mol<sup>−1</sup> air |
| *C<sub>c</sub>* | Chloroplastic CO<sub>2</sub> mole fraction | *μ*mol CO<sub>2</sub> mol<sup>−1</sup> air |
| *C<sub>a</sub>* | Ambient or reference air CO<sub>2</sub> mole fraction used in gas-exchange protocols and leakage correction | *μ*mol CO<sub>2</sub> mol<sup>−1</sup> air |
| *C<sub>s</sub>* | Sample-cell or chamber CO<sub>2</sub> mole fraction used in leak-age correction | *μ*mol CO<sub>2</sub> mol<sup>−1</sup> air |
| *C<sub>r</sub>* | Reference CO<sub>2</sub> mole fraction used in empty-chamber leakage measurements | ppm or *μ*mol mol<sup>−1</sup> |
| *S* | Leaf area used in the leakage-correction equation | cm<sup>2</sup> |
| *k* | Diffusion leak rate constant for the instrument | Instrument-specific |
| *g<sub>m</sub>* | Mesophyll conductance to CO<sub>2</sub> | mol m<sup>−2</sup> s<sup>−1</sup> |
| *J* | Potential rate of electron transport at a given incident irradiance | *μ*mol m<sup>−2</sup> s<sup>−1</sup> |
| *J*<sub>max</sub> | Maximum rate of electron transport | *μ*mol m<sup>−2</sup> s<sup>−1</sup> |
| *I<sub>inc</sub>* | Flux density of incident photosynthetically active radi-ation | *μ*mol m<sup>−2</sup> s<sup>−1</sup> |
| *α* | Lumped light-response parameter for the non-rectangular hyperbola | Dimensionless |
| *θ* | Curvature factor of the non-rectangular hyperbolic light response | Dimensionless |
| *V*<sub>*c* max</sub> | Maximum rate of carboxylation by Rubisco | *μ*mol m<sup>−2</sup> s<sup>−1</sup> |
| *T*<sub>*p* max</sub> | Maximum rate of triose phosphate utilization | *μ*mol m<sup>−2</sup> s<sup>−1</sup> |
| *R<sub>d</sub>* | Rate of respiratory CO<sub>2</sub> release from mitochondria used as the model respiration term | *μ*mol m<sup>−2</sup> s<sup>−1</sup> |
| *K<sub>c</sub>* | Michaelis–Menten constant of Rubisco for CO<sub>2</sub> | *μ*mol mol<sup>−1</sup> |
| *K<sub>o</sub>* | Michaelis–Menten constant of Rubisco for O<sub>2</sub> | mmol mol<sup>−1</sup> |
| Γ<sup>*</sup> | CO<sub>2</sub> compensation point in the absence of *R<sub>d</sub>* | *μ*mol CO<sub>2</sub> mol<sup>−1</sup> air |
| *S<sub>c/o</sub>* | Rubisco CO<sub>2</sub>/O<sub>2</sub> specificity factor (gas phase) | mol mol<sup>−1</sup> |
| *P*(*T<sub>leaf</sub>*) | Temperature-adjusted value of a Rubisco kinetic param-eter at leaf temperature *T<sub>leaf</sub>* | Parameter-specific |
| *P*<sub>25</sub> | Value of a Rubisco kinetic parameter at 25°C | Parameter-specific |
| *E<sub>a</sub>* | Activation energy for the Arrhenius temperature re-sponse of a Rubisco kinetic parameter | kJ mol<sup>−1</sup> |
| ℛ | Universal gas constant used in the Arrhenius temperature-response function | kJ mol<sup>−1</sup> K<sup>−1</sup> |
| *T<sub>leaf</sub>* | Leaf temperature used to adjust Rubisco kinetic con-stants | °C |
| *O* | Fixed atmospheric O<sub>2</sub> mole fraction used in the Rubisco-limited term | mmol O<sub>2</sub> mol<sup>−1</sup> air |

We assume that the chloroplastic and intercellular CO_2_ mole fractions are equal,

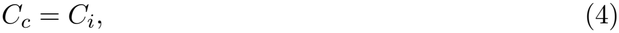

which implies infinite mesophyll conductance (*g_m_* → ∞). The estimated biochemical parameters must therefore be interpreted as apparent parameters [Busch et al., 2024]. Accordingly, we use the apparent *C_i_*-based values of Γ^∗^, *K_c_* and *K_o_* and their activation energies from Bernacchi et al. [2001] (Table 2), with *O* = 210 mmol mol^−1^. Under a closed photorespiratory pathway, in which one CO_2_ is released per two Rubisco oxygenations, Γ^∗^ = 0.5 *O/S_c/o_*, where *S_c/o_* is the Rubisco CO_2_/O_2_ specificity factor [von Caemmerer, 2000]. We did not estimate *S_c/o_* separately: the value of Γ^∗^ in Table 2 corresponds to an implicit gas-phase *S_c/o_* ≈ 2456 at 25 ^◦^C, and Γ^∗^ scales in proportion to *O*. Γ^∗^, *K_c_* and *K_o_* are adjusted to leaf temperature with the Arrhenius function [Bernacchi et al., 2001; Yin and Struik, 2009]

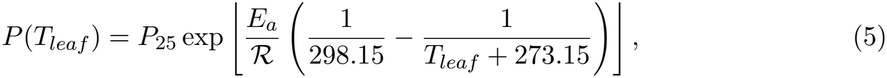

with *T_leaf_* in ^◦^C, *E_a_* in kJ mol^−1^ and R ≃ 0.008 314 462 618 kJ mol^−1^ K^−1^.

**Table 2:** Apparent, *C_i_*-based Rubisco kinetic constants and activation energies selected for the reference model GEX-018, from Table 1 of Bernacchi et al. [2001]. Temperature adjustment uses Eq. 5, with *E_a_* and ℛ both expressed in kilojoules. *K_c_* and *K_o_* are also denoted *K_mc_* and *K_mo_*, respectively.

| Parameter | *P*<sub>25</sub> | *E<sub>a</sub>* |
|---|---|---|
| Γ<sup>*</sup> | 42.75 *µ*mol CO<sub>2</sub> mol<sup>−1</sup> | 37.83 kJ mol<sup>−1</sup> |
| *K<sub>c</sub>* | 404.9 *µ*mol CO<sub>2</sub> mol<sup>−1</sup> | 79.43 kJ mol<sup>−1</sup> |
| *K<sub>o</sub>* | 278.4 mmol O<sub>2</sub> mol<sup>−1</sup> | 36.38 kJ mol<sup>−1</sup> |

All other quantities in Eqs. 2–5 are either measured inputs (*C_i_*, *I_inc_*, *T_leaf_* ) or fixed constants.

The vector of parameters inferred from the paired *A*–*C_i_* and *A*–*I* curves is therefore

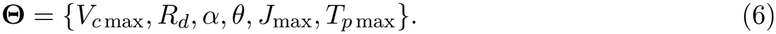

### 2.2 Stochastic measurement-error model for gas-exchange assimilation data

We model each observed net CO_2_ assimilation rate as the FvCB prediction plus an additive measurement error. For the *k*th observation on the *A*–*C_i_* curve and the *j*th observation on the *A*–*I* curve (Table 1),

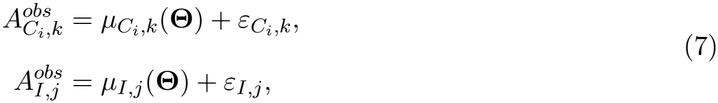

where the conditional means are the reference model predictions (Section 2.1) for a given **Θ**, evaluated at the measured inputs for each observation:

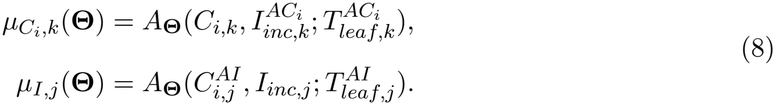

The errors are assumed to be independent and Gaussian with zero mean,

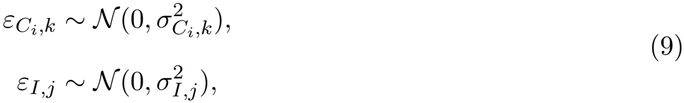

so that, given **Θ**, each observation is normally distributed around its model prediction. This defines the likelihood used for inference (Eq. 16, Section 2.6).

The standard deviations *σ_Ci,k_* and *σ_I,j_* are not estimated during inference. Instead, they are fixed in advance from empty-chamber calibrations specific to each measurement protocol (Section 2.3): conventional steady-state *A*–*I* curves or rapid *A*–*C_i_* response (RACiR) curves [Stinziano et al., 2017]. Within a protocol, *σ* can vary between observations according to the measurement conditions, such as airflow or reference CO_2_.

### 2.3 Experimental characterization of the stochastic measurement error

We took empty-chamber measurements with an LI-6800 Portable Photosynthesis System (LI-COR Biosciences, Lincoln, NE, USA) for two purposes: to correct *A*–*I* observations for diffusion leakage and to estimate the measurement error for each protocol.

First, to characterize the diffusion leak, we took empty-chamber measurements at reference CO2 (*C_r_*) values of 0, 50, 100, 200, 400, 600, 800, 1000, 1500 and 2000 µmol mol^−1^, each at air flows of 50, 75, 100, 150, 200, 300, 400, 500 and 600 µmol s^−1^. We made measurements in a closed room (no people, no windows) to minimize variation in room CO2 (*C_a_*), which we measured by passing room air at 1200 µmol s^−1^ directly into the reference analyzer, bypassing the CO2 scrubber. Following the manual for the previous instrument version (LI-6400/LI-6400XT) [LI-, 2008], we took the sample–reference difference (*C_s_* − *C_r_*) to be proportional to the leak, driven by the room-to-sample gradient (*C_a_* − *C_s_*):

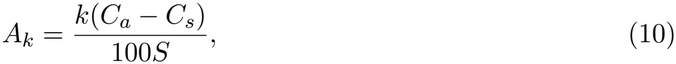

where *k* is an instrument-specific leak constant (Table 1), which we estimated from these measurements following the same manual. We corrected each *A*–*I* observation by adding *A_k_* to the assimilation rate calculated by the LI-6800. RACiR observations were corrected for leakage by the LI-6800 software, and the remaining offset was removed by the calibration described below (Eq. 12).

Second, to estimate the error of the steady-state *A*–*I* protocol, we accounted for the fact that CO_2_ uptake increases with irradiance. To keep the reference-to-sample difference (*C_r_* −*C_s_*) below 30 *µ*mol mol^−1^, we increased the air flow at higher irradiances. We therefore treated nominal flow as a categorical predictor of *A*–*I* measurement error, so irradiance affects the error only through the flow used for each observation. We estimated one standard deviation per flow level from 91 steady-state, leak-corrected empty-chamber measurements at *C_r_* ≈ 350 *µ*mol mol^−1^ and nominal flows of 275, 350 and 400 *µ*mol s^−1^ (31, 30 and 30 measurements, respectively):

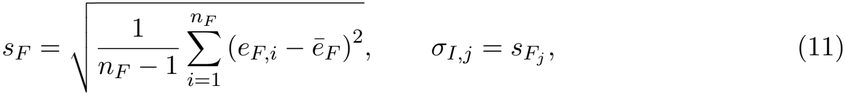

where *e_F,i_* are the measurements at flow *F* , *ē_F_* is their mean, *n_F_* is their number, and *F_j_* is the flow used for *A*–*I* observation *j*.

Third, to estimate the error of the RACiR protocol, we used 10 empty-chamber RACiR ramps, run with the same settings as the leaf measurements (Section 2.9), each with 67 observations (670 in total; Figure S1). Empty-chamber apparent assimilation showed an offset that varied with *C_r_* (Figure S1), so we estimated a linear calibration mean, used to remove this residual offset from the RACiR observations, jointly with a *C_r_*-dependent standard deviation:

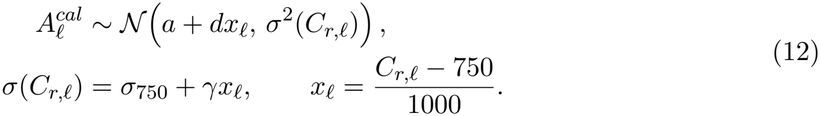

Here, *a* and *d* define the calibration mean, *σ*_750_ is the error standard deviation at *C_r_* = 750 *µ*mol mol^−1^, and *γ* is its change per 1000 *µ*mol mol^−1^ (both in *µ*mol CO_2_ m^−2^ s^−1^). We estimated the four parameters by Gaussian maximum likelihood with SciPy and NumPy, constraining *σ* to remain positive over the measured range of *C_r_* (53.82–1427.10 *µ*mol mol^−1^). The error scale assigned to each *A*–*C_i_* observation was *σ_Ci,k_* = *σ̂*(*C_r,k_*).

### 2.4 Synthetic data-generation model

We generated paired synthetic *A*–*I* and RACiR curves by evaluating the reference model (Section 2.1) at a leaf temperature of 25 ^◦^C and a fixed parameter vector, and then adding measurement errors with the protocol-specific standard deviations estimated in Section 2.3. For the six nested fits, we fixed the parameter vector (in the order of Eq. 6) at the high-nitrogen reference values in Table 3,

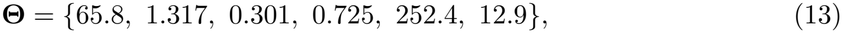

**Table 3:** Generating values for the three synthetic wheat scenarios and the common uniform prior bounds. The six nested fits use the high-nitrogen reference column.

|  |  | Generating value |  |  | Prior bounds |  |
| Parameter | Units | Yin, high N | Yin, low N | P35L4C | Lower | Upper |
|---|---|---|---|---|---|---|
| *V*<sub>*c* max</sub> | *µ*mol CO<sub>2</sub> m<sup>−2</sup> s<sup>−1</sup> | 65.8 | 58.5 | 79.602 | 10 | 200 |
| *R*<sub>*d*</sub> | *µ*mol CO<sub>2</sub> m<sup>−2</sup> s<sup>−1</sup> | 1.317 | 0.939 | 0.694 | 0 | 5 |
| *α* | mol electrons mol<sup>−1</sup> photons | 0.301 | 0.284 | 0.191 | 0 | 1 |
| *θ* | dimensionless | 0.725 | 0.780 | 0.958 | 0 | 1 |
| *J*<sub>max</sub> | *µ*mol electrons m<sup>−2</sup> s<sup>−1</sup> | 252.4 | 204.7 | 123.753 | 2 | 500 |
| *T*<sub>*p* max</sub> | *µ*mol triose phosphate m<sup>−2</sup> s<sup>−1</sup> | 12.9 | 11.1 | 8.424 | 1 | 30 |

High- and low-N values are from wheat flag leaves measured at 25 °C during flowering [Yin et al., 2009]. Yin et al. allowed mesophyll conductance to vary. The simulations assume *C*<sub>*c*</sub> = *C*<sub>*i*</sub>. P35L4C values are joint PhotoBayes MAP estimates, rounded for display (Figure S28).

which we call the *synthetic-true* parameter values.

The synthetic *A*–*I* curve had ten irradiances: 0, 40, 80, 120, 260, 400, 700, 1000, 1500 and 2000 *µ*mol photons m^−2^ s^−1^. Intercellular CO_2_ was held constant at *C_i_*= 265.49 *µ*mol mol^−1^, the value given by the empirical *C_r_*-to-*C_i_* mapping (Figure S2) at *C_r_*= 380 *µ*mol mol^−1^. Following the instrument program, nominal flows of 275, 350, and 400 *µ*mol s^−1^ were assigned to irradiances of 0–120, 260–1000, and 1500–2000 *µ*mol photons m^−2^ s^−1^, respectively, and the corresponding flow-specific error (Eq. 11) was assigned for each observation.

The synthetic RACiR curve was generated at *I_inc_* = 1000 *µ*mol photons m^−2^ s^−1^, mimicking the leaf protocol (Section 2.9): *C_r_* decreased from 1500 to 0 *µ*mol mol^−1^ at 250 *µ*mol mol^−1^ min^−1^, with one reading every 5 s. After discarding the first five readings, 67 observations remained, equally spaced in *C_r_* from about 1427.1 to 53.8 *µ*mol mol^−1^, within the domains of both the *C_r_*-to-*C_i_* mapping and the error calibration. Because the model takes *C_i_* as input, we converted each *C_r_* to *C_i_* with the empirical mapping fitted to the wheat measurements (Figure S2). Each observation received the error standard deviation *σ̂*(*C_r_*) (Eq. 12; Figure 1D).

**Figure 1.**
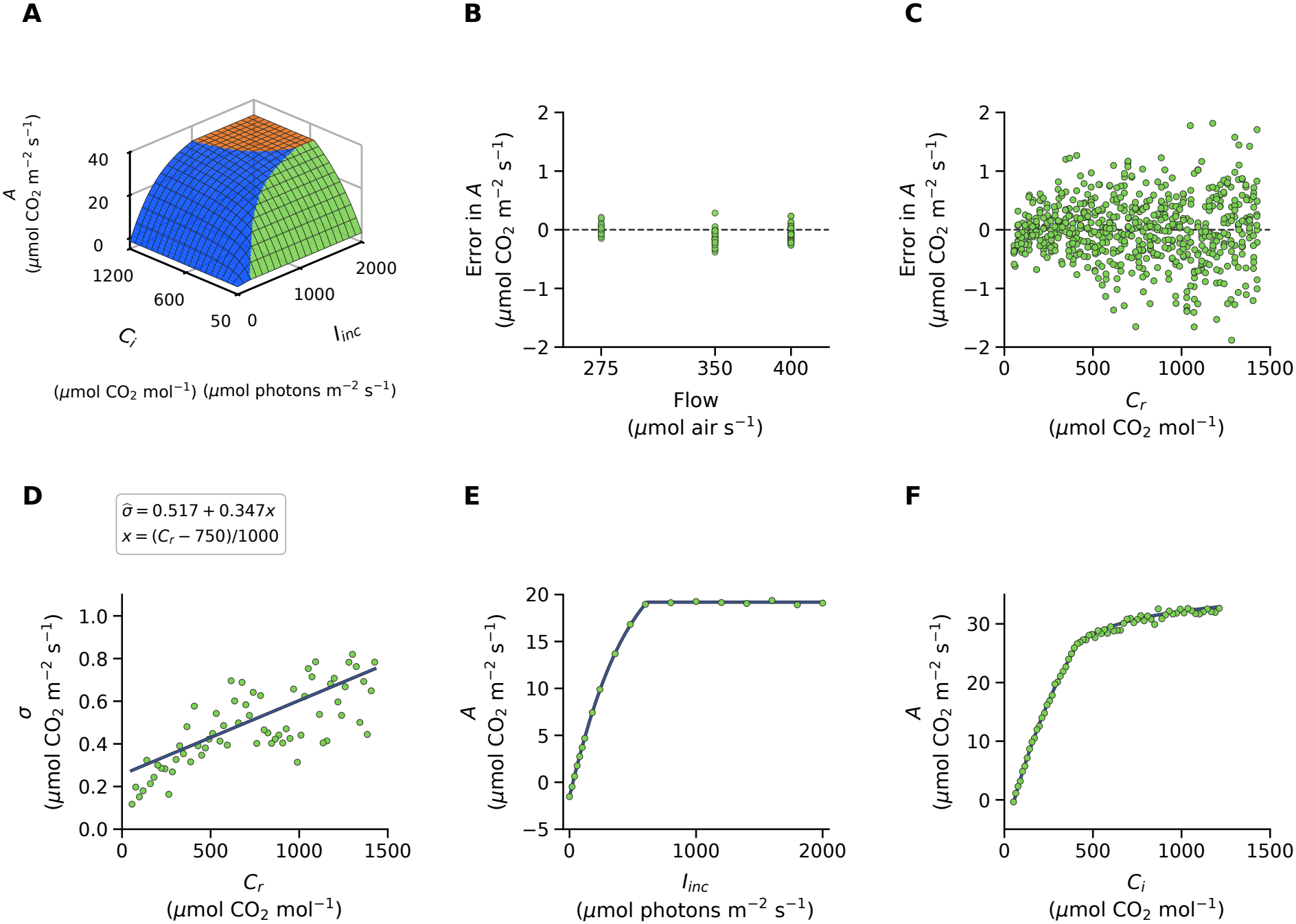
Synthetic data-generation model and measurement-error calibration. A: Noise-free assimilation surface predicted by PhotoBayes GEX-018 at 25 ^◦^C as a function of intercellular CO_2_ (*C_i_*) and incident irradiance. The color at the center of each mesh cell indicates whether assimilation is limited by Rubisco carboxylation (*A_c_*, green), RuBP regeneration (*A_j_*, blue) or triose phosphate utilization (*A_p_*, orange); the solid mesh lines show the plotting grid. **B:** Leak-corrected apparent assimilation in the empty chamber versus air flow, at nominal flows of 275, 350 and 400 *µ*mol s^−1^ and a reference CO_2_ (*C_r_*) of 350 *µ*mol mol^−1^ (green circles). **C:** Residual apparent assimilation versus *C_r_* for ten empty-chamber RACiR ramps, after subtracting the linear calibration mean shown in Figure S1 (green circles). **D:** Measurement-error standard deviation (*σ*) versus *C_r_*. Green circles are the standard deviations of the residuals across the ten ramps at each of the 67 sampling positions, plotted against the mean *C_r_* at that position; the solid blue line is the linear model for *σ*, fitted jointly with the calibration mean to all individual observations. **E:** Synthetic light response at *C_i_* = 285 *µ*mol mol^−1^. Observations (green circles) were generated by adding independent, zero-mean Gaussian errors with the flow-specific standard deviations from panel B to the noise-free response (solid blue line). **F:** Synthetic RACiR CO_2_ response at an irradiance of 1000 *µ*mol photons m^−2^ s^−1^. Observations (green circles) were generated by adding independent, zero-mean Gaussian errors with the *C_r_*-dependent standard deviations from panel D to the noise-free response (solid blue line); *C_i_* was derived from *C_r_* with the mapping in Figure S2. In panels B and C, the dashed horizontal line marks zero. Panels A, E and F use illustrative parameter values: *V_c_* _max_ = 85, *R_d_*= 1.5, *J*_max_ = 200 and *T_p_* _max_ = 11.5 *µ*mol m^−2^ s^−1^, *α* = 0.35 and *θ* = 0.6.

We supplied the observation-specific standard deviations for both protocols through the Error field of PhotoBayes, and generated the complete reference dataset of 77 observations (10 *A*–*I* and 67 *A*–*C_i_*) in a single vectorized call to its SimData function, using NumPy’s RandomState (MT19937) generator with seed 20261009. The dataset was saved and supplied unchanged to PhotoBayes and PhoTorch for all six nested parameter sets (Section 2.5).

### 2.5 Synthetic parameter inference sets

We fitted six nested parameter sets with both PhotoBayes and PhoTorch, adding one parameter at each step. We started with *V_c_* _max_ alone (Set A), then added *R_d_* (Set B), which shifts every observation of both curves by the same amount. We then added the light-response parameters: first its initial slope (*α*, Set C) and then its curvature (*θ*, Set D). Finally, we added *J*_max_ (Set E), which limits electron transport at high irradiance, and *T_p_* _max_ (Set F), which can limit assimilation at high CO_2_. This order is one of several possible; the intermediate sets depend on it through the parameters held fixed at each step, but the full set (Set F) does not. Parameters omitted from a set were fixed at their synthetic-true values.

To test whether our results were dependent on the reference parameter values inferred from a high-nitrogen treatment, we repeated the simulations using two other sets of parameter values that were both physiologically plausible for wheat (see Table 3). For each of these sets, we generated paired CO_2_ and light response curves under the same measurement conditions and with the same error model as in Section 2.4. The first used the values reported by Yin et al. [2009] for the low-nitrogen treatment at flowering. The second used the joint PhotoBayes maximum a posteriori (MAP) estimate for wheat plant P35L4C (Section 2.9), chosen as a realistic case in which all six parameters were well constrained. Both scenarios were fitted with all six parameters (as in Set F).

### 2.6 Bayesian joint inference

Let **x** denote the combined dataset of one leaf, synthetic or measured, containing the *A*–*C_i_* observations {*A^obs^_Cᵢ,k_*}_*k*=1_^*nC*^ and the *A*–*I* observations {*A^obs^_I,j_*}_*j*=1_^*nI*^ . Bayes’ theorem updates our knowledge of the parameter vector **Θ** after observing **x**:

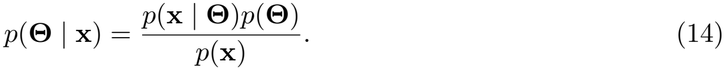

Here *p*(**Θ**) is the prior PDF of the inferred parameters, *p*(**Θ** | **x**) is their joint posterior PDF, and *p*(**x** | **Θ**) is the likelihood *L*, which measures how well a given parameter vector accounts for the observed *A*–*C_i_* and *A*–*I* curves. The model evidence *p*(**x**) is the integral of *p*(**x** | **Θ**)*p*(**Θ**) over the parameter space. It does not depend on **Θ** and acts only as a normalizing constant, so

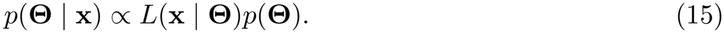

For nonlinear, multi-dimensional models such as the FvCB model, this posterior has no closed form. We therefore sample it numerically with Markov chain Monte Carlo (MCMC), which requires only the right-hand side of Eq. 15 and not *p*(**x**).

Under the observation model of Section 2.2 (Eqs. 7 and 9), with independent errors, the likelihood is

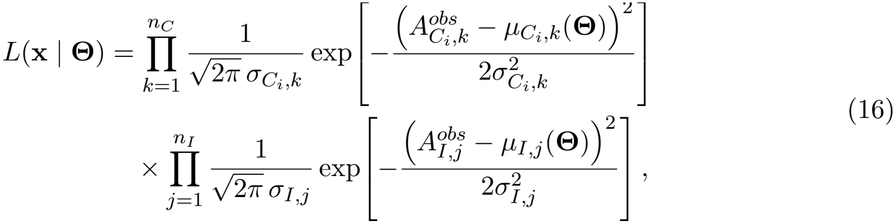

where *n_C_* and *n_I_* are the numbers of *A*–*C_i_* and *A*–*I* observations, respectively.

We assigned independent uniform priors to the inferred parameters,

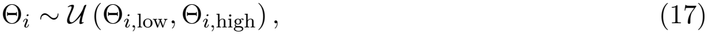

with the bounds given in Table 3. In each nested set, priors applied only to the free parameters; the remaining parameters were fixed at their synthetic-true values (Section 2.5). We used the same bounds for the alternative synthetic scenarios and for the wheat data.

We generated joint posterior draws with the t-walk [Christen and Fox, 2010], a general-purpose MCMC sampler for continuous distributions, implemented in the Python package pytwalk (version 2.0.1). The t-walk moves two points in parameter space simultaneously, using Metropolis–Hastings acceptance, and therefore requires two starting states. It needs no tuning and is invariant to affine transformations of the parameters, which suits parameters on very different scales, such as *α* and *J*_max_. For each synthetic set, we ran 1.2 million iterations, discarded the first 200,000 as burn-in, and applied no thinning, retaining one million draws. The two starting states were set at 0.85 and 1.15 times the synthetic-true values of the free parameters, and seeds 20261012 to 20261017 correspond to Sets A to F, respectively. The two alternative synthetic scenarios and the wheat data used the same settings. For the alternative scenarios, the starting states were set from their synthetic-true values; for each wheat plant, which has no known true values, they were set at 0.85 and 1.15 times the MAP estimate from a preliminary optimization.

We assessed sampling efficiency using the integrated autocorrelation time (IAT; Geyer, 1992) of the energy trace (the negative log posterior), divided by the number of inferred parameters (*n*_Θ_) to compare sets of different dimensions, and the corresponding effective sample size (ESS). We also inspected the trace plots of all runs visually for convergence and mixing.

The marginal posterior PDF of each parameter integrates the joint posterior over the other free parameters, thus accounting for their uncertainty; parameters fixed in a set are not integrated out. For display, we smoothed each marginal with the kernel density estimation (KDE) function in PhotoBayes, using univariate Gaussian kernels with Scott’s rule for the bandwidth (Seaborn and SciPy). We computed posterior intervals and the sample MAP directly from the draws, not from the smoothed curves (Section 2.8).

### 2.7 Point-estimation benchmark (PhoTorch)

As the point-estimation benchmark, we used PhoTorch 1.4.7 [Lei et al., 2025] with PyTorch 2.13.0. We fitted each pair of *A*–*C_i_* and *A*–*I* curves jointly with one shared parameter vector, assigning both curves to one FittingGroup with separate CurveID values and the light-response identifier supplied through lightresp_id. We turned off the preprocess option, so all observations were retained without smoothing or trimming.

We used the settings onefit=True, LightResp_type=2 and TempResp_type=0, with capacities interpreted at the common measurement temperature of 25 ^◦^C. A custom allparams object supplied the same kinetic constants and O_2_ mole fraction as in Section 2.1, with activation energies converted to the PhoTorch kilojoule convention, and the photorespiratory return parameter fixed at zero, consistent with the closed photorespiratory pathway assumed there. We did not fit mesophyll conductance or kinetic parameters, preserving *C_c_* = *C_i_*. We used fitRd=True and fitRdratio=False, so that *R_d_* was fitted independently of *V_c_* _max_. In each nested set, only the free parameters were inferred and the others were fixed at their synthetic-true values.

Each nested set was fitted independently for 20,000 iterations, with a learning rate starting at 0.08 and decreasing by 20% every 5,000 iterations; loss-based early stopping was disabled (minloss=0). Free parameters started at the PhoTorch defaults of 100, 1.5, 0.5, 0.7, 200 and 25, in the order of Eq. 6, with one initialization per set and seeds 20261030–20261035. The same settings were used for the alternative synthetic scenarios and the wheat data; *R_d_* was additionally constrained to be non-negative after each parameter update. Forward predictions were computed by PhoTorch from the returned parameters.

PhoTorch retained its native objective: unweighted mean squared assimilation residuals plus physiological penalties, some of whose weights change during optimization (Lei et al., 2025, Eqs. 14–17). It did not use the experimentally obtained measurement errors as weights or the PhotoBayes prior bounds. The comparison therefore keeps the observations, model, fixed constants and parameter subsets identical, while each tool uses its own objective and inference procedure. For both the returned PhoTorch parameters and the PhotoBayes sample MAP, we report unweighted SSE and RMSE for the two curves pooled and for each curve separately.

### 2.8 Parameter recovery, uncertainty intervals and response predictions

PhotoBayes and PhoTorch received identical data, inputs and constants for every synthetic fit (Section 2.7). To assess how PhoTorch estimates vary across repeated measurements, we performed a Monte Carlo simulation that mimics measuring the same synthetic leaf 250 times. Each realization kept the light-response and CO_2_-response inputs, the synthetic-true parameters and the calibrated observation-specific errors, and differed from the others only in the randomly realized measurement error. We generated realizations with PhotoBayes SimData, using master seed 20261014 and realization-specific MT19937 seeds derived with NumPy SeedSequence. We fitted the 250 datasets for each of the six nested sets, and for the full set of each alternative scenario, keeping optimizer seeds fixed within each set to isolate measurement-realization variability. PhoTorch fitted all datasets successfully, and we included all estimates. From the 250 estimates per set, we calculated bias, sample standard deviation, RMSE and the 95% sampling interval (P2.5–P97.5). Because each PhotoBayes run used 1.2 million iterations, we did not repeat the Bayesian inference over the 250 realizations; we applied PhotoBayes only to the single reference dataset.

The two kinds of interval therefore answer different questions. The PhotoBayes 95% posterior interval, computed from the P2.5 and P97.5 of the one million retained draws, describes the uncertainty in a parameter given one observed dataset. The PhoTorch 95% sampling interval describes how the point estimate varies across repeated measurements of the same leaf. We assessed identifiability by examining the width and shape of each marginal posterior relative to its prior support, and used inclusion of the synthetic-true value in each interval as a check of parameter recovery.

We generated *A*–*C_i_* and *A*–*I* response predictions on identical 301-point grids spanning *C_i_* = 51.7–1212.9 *µ*mol mol^−1^ and *I_inc_*= 0–2000 *µ*mol photons m^−2^ s^−1^, interpolating irradiance along the *A*–*C_i_* curve and *C_i_* along the *A*–*I* curve from the paired observations. For PhotoBayes, we evaluated 10,000 parameter vectors sampled without replacement from the retained joint draws of each set, using the same vectors for both response types, and summarized them as the response at the sample MAP and nested central intervals (P40–P60, P25–P75 and P2.5–P97.5). For PhoTorch, we evaluated the response at the parameters fitted to the reference dataset and the same central intervals across the 250 Monte Carlo fits, without adding new measurement error.

### 2.9 Experimental gas-exchange measurements used for proof of concept

As a proof of concept for the inference workflow, we measured 36 wheat plants: three plants from each of 12 lines selected from the High Biomass Association Panel I (HiBAP-I; Molero et al., 2019). Seeds were sown on 4 March 2022, six per container, and seedlings were thinned to three plants per container. Containers were white nursery bags (19 cm long × 16 cm wide × 30 cm high) filled with the general-use substrate described by Vélez-Ramírez et al. [2025], arranged in a greenhouse in a completely randomized block design. Plants were irrigated manually with 0.5 L per day until one week after emergence, and thereafter by an automated drip system with self-compensating emitters (2 L h^−1^), adjusting the number and duration of irrigation cycles weekly to plant size. Approximately 1 g of NPK 16-16-16 was applied to each container 20 days after emergence.

Gas exchange was measured on days 38–47 after emergence on the youngest fully expanded leaf (usually the fourth or fifth), using the LI-6800 with the open-source LED lamp described by Vélez-Ramírez et al. [2025] and a 3 × 1 cm (3 cm^2^) leaf area. Leaf temperature was kept at 25 ^◦^C and leaf-to-air vapor pressure deficit at approximately 1.2 kPa. *A*–*I* curves were measured at *C_r_* = 350 *µ*mol mol^−1^ with nominal irradiance setpoints of 0, 40, 80, 120, 260, 400, 700, 1000, 1500 and 2000 *µ*mol photons m^−2^ s^−1^; air flow was increased with irradiance (275, 350 and 400 *µ*mol s^−1^) to keep *C_r_* − *C_s_* below 30 *µ*mol mol^−1^, and observations were corrected for diffusion leakage (Section 2.3). *A*–*C_i_* curves were measured with the RACiR method [Stinziano et al., 2017]: *C_r_* was held at 1500 *µ*mol mol^−1^ for 2 min for stabilization and then decreased to 0 at 250 *µ*mol mol^−1^ min^−1^, with one observation every 5 s; the first five readings were discarded, leaving 67 observations per curve. We removed the residual offset from the RACiR observations with the calibration mean and assigned each the error standard deviation *σ̂*(*C_r_*) (Eq. 12). Nine light-response observations in total had negative *C_i_* and were excluded.

For each plant, we inferred all six parameters jointly from its paired curves with PhotoBayes and PhoTorch, as in Set F (Sections 2.6 and 2.7). Marginal posteriors, 95% intervals and response predictions were obtained as for the synthetic data (Section 2.8), over the observed ranges and at the measured leaf temperature. Because the Monte Carlo replication was done only for synthetic data, PhoTorch provides point predictions for the wheat plants.

## 3 Results

### 3.1 The model reproduces the expected photosynthetic responses to CO_2_ and irradiance

The noise-free assimilation surface reproduced the classic photosynthetic response (Figure 1A). Assimilation increased with *C_i_* under CO_2_-limiting conditions and with irradiance under light-limiting conditions, and saturated at high levels of both. When one resource was limiting, increasing the other had only a small effect on assimilation.

### 3.2 Measurement error varies with protocol, flow setting and reference CO_2_

In the empty-chamber measurements for the *A*–*I* protocol, the standard deviations of apparent assimilation were 0.091, 0.134 and 0.116 *µ*mol CO_2_ m^−2^ s^−1^ at flows of 275, 350 and 400 *µ*mol s^−1^, respectively, with the greatest dispersion at the intermediate flow (Figure 1B).

Empty-chamber RACiR measurements showed a positive offset that varied with *C_r_* (Figure S1). The calibration mean removed this trend, but the residual dispersion increased with *C_r_* (Figure 1C): the fitted standard deviation rose from 0.275 to 0.752 *µ*mol CO_2_ m^−2^ s^−1^ across the calibration interval (Figure 1D). RACiR error was therefore two to eight times larger than steady-state *A*–*I* error.

### 3.3 Synthetic data reproduce the calibrated error structure

We created synthetic observations by adding independent, zero-mean Gaussian errors to the deterministic model predictions. As shown in Figures 1E and 1F the synthetic data followed the model response curves, with the scatter reflecting the measurement error. For the *A*–*I* response curve, the error scale applied to each observation was appropriate for its flow setting. For the *A*–*C_i_* response curve, the error scale was *σ*(*C_r_*) (Figure 1D), resulting in increased dispersion at higher CO_2_ concentrations. The *C_r_*-to-*C_i_* mapping in Figure S2 supplied the *C_i_* input to the assimilation model. The synthetic datasets thus reproduced the model response and the protocol-specific error structure measured during calibration (Figure 1E and 1F).

### 3.4 PhotoBayes infers the parameter vector and its uncertainty from a single synthetic dataset

For each nested set, PhotoBayes returned one million joint posterior draws of the free parameters, from which we obtained the marginal posterior PDFs shown in Figure 2. In Set A, the posterior of *V_c_* _max_ alone (Figure 2A) describes the range of *V_c_* _max_ values compatible with the synthetic dataset, given the model, the calibrated error scales and the prior, and with all other parameters fixed at their synthetic-true values. Its width therefore measures the uncertainty in *V_c_* _max_ that arises from this particular realization of noisy data. The posteriors of Sets B–F have the same interpretation, but each is conditional on fewer fixed parameters, because more parameters are inferred jointly (Figure 2B–F). Sampling was efficient in all six sets: the IAT*/n*_Θ_ of the energy trace ranged from 8.40 to 28.25, and the ESS from 8,898 to 49,423 (Table S1).

**Figure 2.**
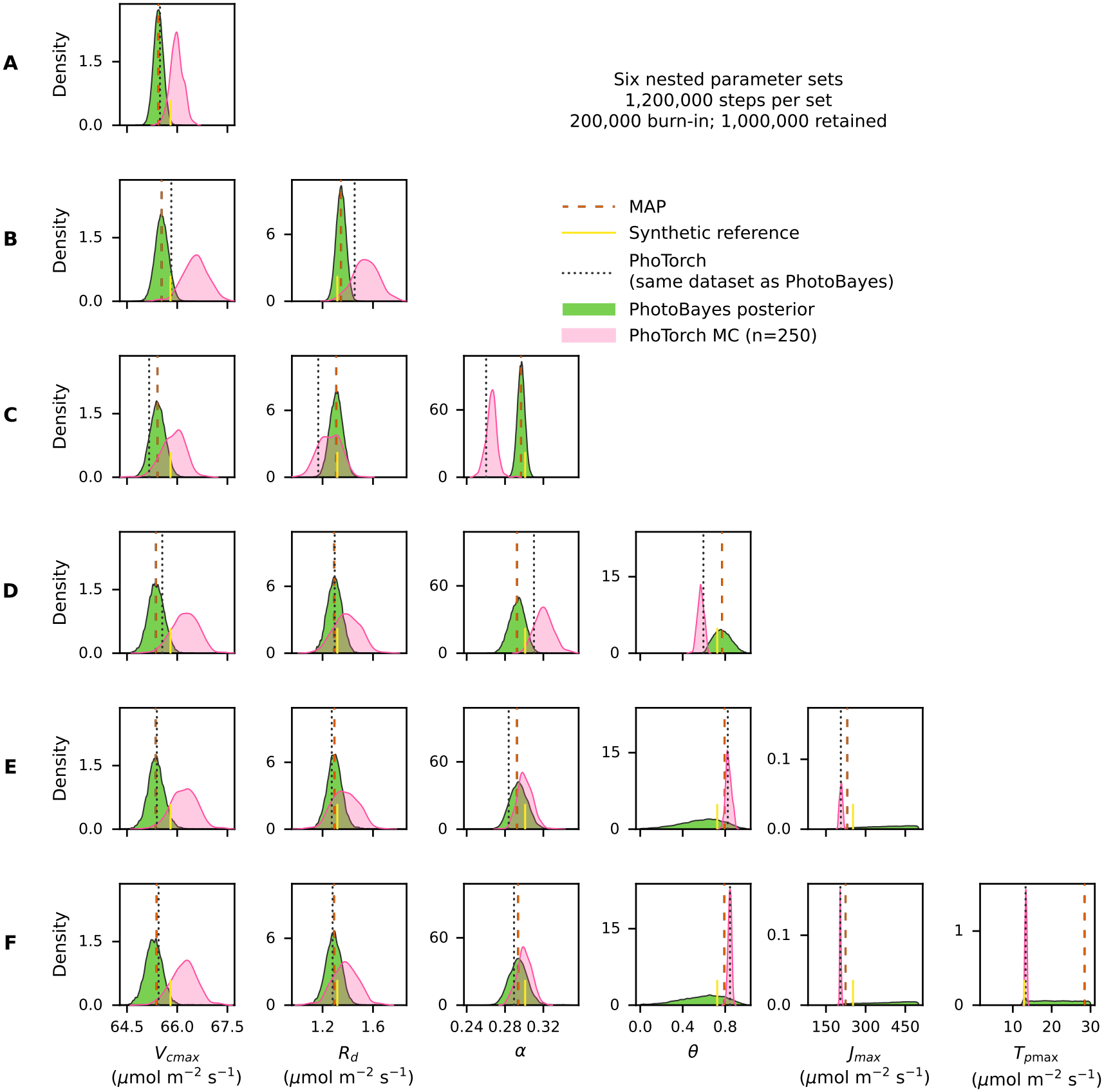
PhotoBayes marginal posterior PDFs and PhoTorch sampling distributions for six nested parameter sets. All sets use the same synthetic CO_2_ and light response curves; parameters excluded from a set were fixed at their synthetic-true values. Green densities are the PhotoBayes marginal posterior PDFs. Fuchsia densities are the PhoTorch sampling distributions, obtained from fits to 250 simulated repeated measurements of the same synthetic leaf. Orange dashed vertical lines mark the coordinates of the joint sample MAP (the retained parameter vector with the highest posterior density); these need not coincide with the peaks of the marginal PDFs. Short solid yellow lines mark the synthetic-true values, and dark gray dotted lines mark the PhoTorch estimates from the same dataset used by PhotoBayes. Rows correspond to Sets A–F, in which one parameter is added at each step: **A**, *V_c_* _max_ alone; **B**, *V_c_* _max_ and *R_d_*; **C**, plus *α*; **D**, plus *θ*; **E**, plus *J*_max_; **F**, all six parameters, adding *T_p_* _max_. Columns correspond to individual parameters. Figure 3 shows the corresponding response predictions.

### 3.5 Joint inference of additional parameters broadens several marginal posterior PDFs

As more parameters were inferred jointly, the marginal posterior PDFs generally became less concentrated, although the degree of this change varied among parameters (Figure 2; Table 4). The 95% posterior interval for *α* was narrow when *α* was first inferred in Set C ([0.289, 0.305] mol electrons mol^−1^ photons) and broadened to [0.277, 0.308] when *θ* was also inferred in Set D. The posterior for *V_c_* _max_ likewise broadened with each added parameter, whereas that for *R_d_* changed little. In Sets E and F, several posteriors were broad and asymmetric: *θ*’s marginal posterior extended toward low values, and that of *J*_max_ spread over much of its prior range, with a Set F 95% interval of [215.342, 495.364] *µ*mol electrons m^−2^ s^−1^. The posterior of *T_p_* _max_ in Set F had a different shape: it rose sharply near 12.8 *µ*mol triose phosphate m^−2^ s^−1^, close to the true value of 12.9, and remained approximately flat up to the upper prior bound of 30 (95% interval [12.833, 29.543]).

**Table 4:** Point estimates, PhotoBayes 95% posterior intervals, PhoTorch 95% sampling intervals, and absolute errors relative to the synthetic reference values. MAP denotes the highest-posterior retained PhotoBayes joint draw. Only parameters estimated in each row are listed; the others were fixed. For each set, interval endpoints are the 2.5th and 97.5th percentiles of 1,000,000 posterior draws (PhotoBayes) or of parameter estimates from 250 independently simulated datasets (PhoTorch). An asterisk marks intervals that contain the synthetic value before rounding. Units follow Table 3.

| Row | Parameter | Reference | MAP | \|error\| | PhotoBayes<br>95% posterior<br>interval | PhoTorch | \|error\| | PhoTorch<br>95% sampling<br>interval |
|---|---|---|---|---|---|---|---|---|
| A | *V*<sub>*c* max</sub> | 65.800 | 65.440 | 0.360 | [65.155, 65.727] | 65.487 | 0.313 | [65.609, 66.340]<sup>*</sup> |
| B | *V*<sub>*c* max</sub> | 65.800 | 65.535 | 0.265 | [65.158, 65.924]<sup>*</sup> | 65.824 | 0.024 | [65.854, 67.224] |
| B | *R*<sub>*d*</sub> | 1.317 | 1.346 | 0.029 | [1.271, 1.422]<sup>*</sup> | 1.454 | 0.137 | [1.348, 1.736] |
| C | *V*<sub>*c* max</sub> | 65.800 | 65.412 | 0.388 | [64.976, 65.859]<sup>*</sup> | 65.162 | 0.638 | [65.220, 66.493]<sup>*</sup> |
| C | *R*<sub>*d*</sub> | 1.317 | 1.308 | 0.009 | [1.206, 1.412]<sup>*</sup> | 1.166 | 0.151 | [1.087, 1.405]<sup>*</sup> |
| C | *α* | 0.301 | 0.297 | 0.004 | [0.289, 0.305]<sup>*</sup> | 0.260 | 0.041 | [0.254, 0.275] |
| D | *V*<sub>*c* max</sub> | 65.800 | 65.364 | 0.436 | [64.903, 65.847]<sup>*</sup> | 65.554 | 0.246 | [65.490, 66.922]<sup>*</sup> |
| D | *R*<sub>*d*</sub> | 1.317 | 1.292 | 0.025 | [1.180, 1.408]<sup>*</sup> | 1.296 | 0.021 | [1.205, 1.575]<sup>*</sup> |
| D | *α* | 0.301 | 0.292 | 0.009 | [0.277, 0.308]<sup>*</sup> | 0.310 | 0.009 | [0.303, 0.340] |
| D | *θ* | 0.725 | 0.770 | 0.045 | [0.633, 0.935]<sup>*</sup> | 0.595 | 0.130 | [0.514, 0.620] |
| E | *V*<sub>*c* max</sub> | 65.800 | 65.357 | 0.443 | [64.872, 65.909]<sup>*</sup> | 65.393 | 0.407 | [65.432, 66.865]<sup>*</sup> |
| E | *R*<sub>*d*</sub> | 1.317 | 1.294 | 0.023 | [1.175, 1.438]<sup>*</sup> | 1.273 | 0.044 | [1.210, 1.563]<sup>*</sup> |
| E | *α* | 0.301 | 0.292 | 0.009 | [0.277, 0.317]<sup>*</sup> | 0.284 | 0.017 | [0.287, 0.317]<sup>*</sup> |
| E | *θ* | 0.725 | 0.794 | 0.069 | [0.133, 0.908]<sup>*</sup> | 0.825 | 0.100 | [0.783, 0.883] |
| E | *J*<sub>max</sub> | 252.400 | 230.536 | 21.864 | [228.004, 495.157]<sup>*</sup> | 206.247 | 46.153 | [197.205, 216.431] |
| F | *V*<sub>*c* max</sub> | 65.800 | 65.383 | 0.417 | [64.776, 65.819]<sup>*</sup> | 65.444 | 0.356 | [65.450, 66.835]<sup>*</sup> |
| F | *R*<sub>*d*</sub> | 1.317 | 1.291 | 0.026 | [1.158, 1.419]<sup>*</sup> | 1.280 | 0.037 | [1.212, 1.549]<sup>*</sup> |
| F | *α* | 0.301 | 0.294 | 0.007 | [0.275, 0.315]<sup>*</sup> | 0.289 | 0.012 | [0.285, 0.315]<sup>*</sup> |
| F | *θ* | 0.725 | 0.791 | 0.066 | [0.132, 0.919]<sup>*</sup> | 0.845 | 0.120 | [0.811, 0.872] |
| F | *J*<sub>max</sub> | 252.400 | 224.122 | 28.278 | [215.342, 495.364]<sup>*</sup> | 204.468 | 47.932 | [200.985, 210.217] |
| F | *T*<sub>*p* max</sub> | 12.900 | 28.478 | 15.578 | [12.833, 29.543]<sup>*</sup> | 13.281 | 0.381 | [12.967, 13.716] |

### 3.6 PhoTorch residual errors exceed those of the sample MAP

Unlike PhotoBayes, PhoTorch returns a single value per inferred parameter, that is, one to six values across Sets A–F. In Figure 2, these values are shown as full-height dark gray dotted lines, fitted to the same synthetic realization as PhotoBayes, alongside the synthetic-true values (short yellow lines). Whereas the PhotoBayes posterior consists of one million parameter combinations whose spread reflects the uncertainty given the data and the inference assumptions, each PhoTorch fit provides no measure of this uncertainty.

To compare how closely each tool fitted the data, we used the parameter vector returned by PhoTorch and the PhotoBayes sample MAP, the retained joint draw with the highest posterior density. Table S2 reports their unweighted SSE and RMSE for the two curves pooled and for each curve separately. The pooled SSE of the sample MAP remained between 15.66 and 16.04 in all six sets. That of PhoTorch was higher in every set: only slightly in Sets A and B (15.99 and 16.93), but markedly increased once the light-response parameters were inferred, ranging from 18.49 to 29.04 in Sets C–F, with its maximum in Set E. In Set C, most of the difference came from the light-response curve, with SSEs of 1.78 for PhoTorch and 0.05 for the sample MAP.

### 3.7 Recovery of the synthetic-true values

In the six nested fits, the PhotoBayes 95% posterior intervals contained the synthetic-true value in 20 of 21 parameter–set combinations (Figure 2A–F; Table 4), including every parameter inferred in Sets B–F. The exception was *V_c_* _max_ in Set A, whose true value (65.8 *µ*mol CO_2_ m^−2^ s^−1^) lay 0.073 above the posterior interval [65.155, 65.727]; the PhoTorch sampling interval for that case, [65.609, 66.340], contained it. Inclusion held even as the posteriors widened with the number of inferred parameters (Section 3.5), and for both well-constrained and weakly constrained parameters: the narrow Set C interval for *α*, [0.289, 0.305], contained the true value of 0.301, and so did the wide Set F interval for *J*_max_, [215.342, 495.364] *µ*mol electrons m^−2^ s^−1^, which contained 252.4.

For PhoTorch, we fitted 250 simulated repetitions of the same synthetic leaf in each set (1,500 fits in total). The resulting 95% sampling intervals describe how the point estimate varies across repeated measurements, whereas the PhotoBayes posterior intervals describe the uncertainty given a single dataset. The PhoTorch sampling intervals excluded the synthetic-true value in 10 of the 21 combinations: *V_c_* _max_ and *R_d_* in Set B; *α* in Set C; *α* and *θ* in Set D; *θ* and *J*_max_ in Set E; and *θ*, *J*_max_ and *T_p_* _max_ in Set F (Figure 2B–F; Table 4). In these cases, the systematic deviation of the PhoTorch estimates from the true value was larger than their variation across repetitions. For example, the true *α* (0.301) lay above the Set C interval [0.254, 0.275], and the true *J*_max_ (252.4 *µ*mol electrons m^−2^ s^−1^) lay above the Set F interval [200.985, 210.217].

To test whether these results depended on the generating parameter values, we repeated the six-parameter fit for the two alternative scenarios: the low-N wheat values of Yin et al. [2009] and the MAP estimate of wheat plant P35L4C, whose posteriors were narrow for all six parameters (Figure S28). The PhotoBayes intervals contained all six true values for the low-N scenario and four for P35L4C; the corresponding PhoTorch intervals contained five and three (Figure S3; Table S3).

### 3.8 Predicted responses closely follow the observations, even when parameters are poorly constrained

In all sets, the predicted responses of both tools closely followed the synthetic observations, with no clear improvement as more parameters were inferred (Figure 3). This held in Sets E and F, where several marginal posteriors were broad. The PhotoBayes bands in Figure 3 propagate the joint posterior uncertainty given one dataset, whereas the PhoTorch bands show the variation across the 250 Monte Carlo fits; neither should be confused with the parameter intervals in Table 4. Close agreement with the data did not imply accurate parameters: in Set F, the PhoTorch light-response RMSE was 0.0725 *µ*mol CO_2_ m^−2^ s^−1^ (0.0684 for the sample MAP; Table S2), while its *J*_max_ estimate was 204.468 *µ*mol electrons m^−2^ s^−1^, compared with the true value of 252.4 (Table 4). Both tools also closely reproduced the responses in the two alternative scenarios (Figure S4).

**Figure 3.**
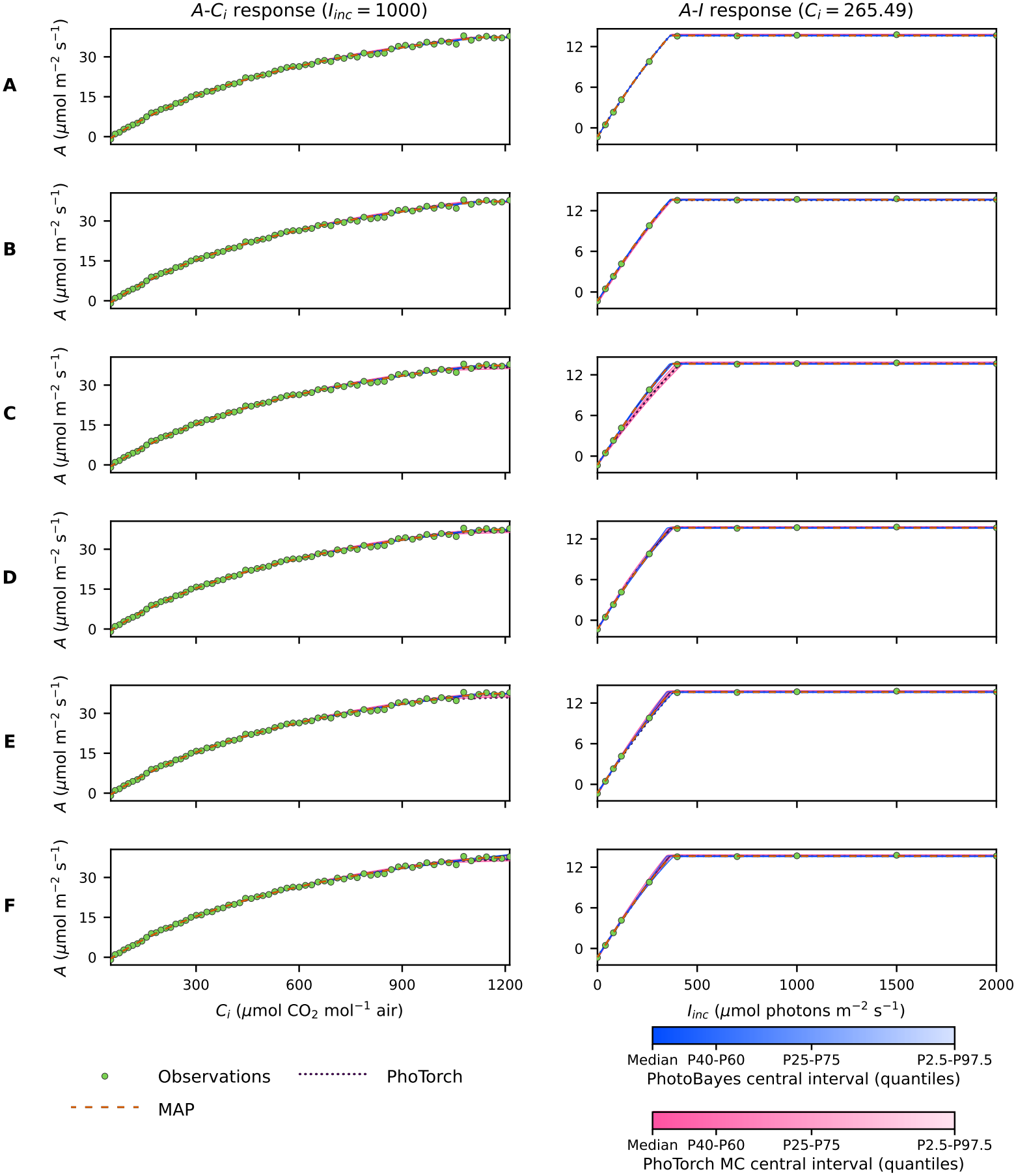
Photosynthetic response predictions from PhotoBayes and PhoTorch across six nested parameter sets. In each row, the left panel shows the RACiR CO_2_ response at an irradiance of 1000 *µ*mol photons m^−2^ s^−1^, and the right panel shows the light response at *C_i_* = 265.49 *µ*mol mol^−1^. Green circles are the synthetic observations used in Figure 2. Orange dashed curves are predictions at the joint sample MAP, solid violet curves are pointwise PhotoBayes posterior medians, and dotted violet curves are PhoTorch predictions fitted to the same observations. Blue bands are pointwise posterior intervals of the predicted response, calculated from 10,000 joint posterior draws; fuchsia bands show the variation in predicted responses across the PhoTorch fits to 250 simulated repeated measurements. In both, darker shading indicates narrower central intervals, and the outer boundaries enclose the central 95% (P2.5–P97.5). The blue bands therefore describe posterior uncertainty given one dataset, whereas the fuchsia bands describe variation across repeated measurements. Rows **A**–**F** correspond to Sets A–F in Figure 2; parameters excluded from a set were fixed at their synthetic-true values.

### 3.9 The position of biochemical transitions varies among posterior draws

Along the *A*–*C_i_* curve, all 10,000 posterior draws of Set A predicted a transition from Rubisco to TPU limitation, but the *C_i_* at which it occurred varied among draws (Figure S5A, left). Around *C_i_* = 1130 *µ*mol mol^−1^, some draws already predicted TPU limitation while others still predicted Rubisco limitation, and as *C_i_* increased, the fraction of Rubisco-limited draws fell while that of TPU-limited draws rose. Sets B–E showed the same pattern, with a small fraction of RuBP-regeneration-limited draws at high *C_i_* in Sets D and E (Figure S5B–E). In Set F, where *T_p_* _max_ was also inferred, this transition largely disappeared: at the highest *C_i_*, about 80% of draws remained Rubisco-limited, with the rest split between TPU and RuBP regeneration (Figure S5F, left). This is consistent with the shape of the *T_p_* _max_ posterior (Section 3.5): most draws lie on its flat upper part, where *A_p_* exceeds *A_c_* throughout the measured *C_i_* range.

Along the *A*–*I* curve, RuBP regeneration was the most frequent limitation at low irradiance and Rubisco at high irradiance in all six sets (Figure S5, right). When only *V_c_* _max_ was inferred, all draws placed this transition near 365 *µ*mol photons m^−2^ s^−1^ (Figure S5A). As more parameters were inferred, the transition remained near the same irradiance, but a small fraction of draws predicted Rubisco limitation from much lower irradiances, down to about 107–127 *µ*mol photons m^−2^ s^−1^ in Sets E and F (Figure S5E–F). In the two alternative scenarios, draws also differed in the limiting process: along the *A*–*C_i_* curve, the low-N scenario changed from Rubisco to a mixture of RuBP-regeneration (about two-thirds of draws) and TPU limitation above *C_i_* ≈ 950 *µ*mol mol^−1^, and in P35L4C about 15% of draws became TPU-limited above *C_i_* ≈ 800 *µ*mol mol^−1^ (Figure S4C–D).

### 3.10 PhotoBayes distinguishes well-constrained and weakly constrained parameters in wheat measurements

Across the 36 wheat plants, the paired curves constrained some parameters much more than others (Figure 4; Figures S6–S40; Tables S4 and S5). The marginal posteriors for *α* were narrow, whereas those for *T_p_* _max_ typically showed the one-sided shape seen in Set F: in 34 of the 36 plants, the 95% posterior interval spanned at least half the width of the prior, with the posterior rising at a lower bound and remaining approximately flat up to the upper prior bound. A single PhoTorch estimate per parameter does not convey these differences.

**Figure 4.**
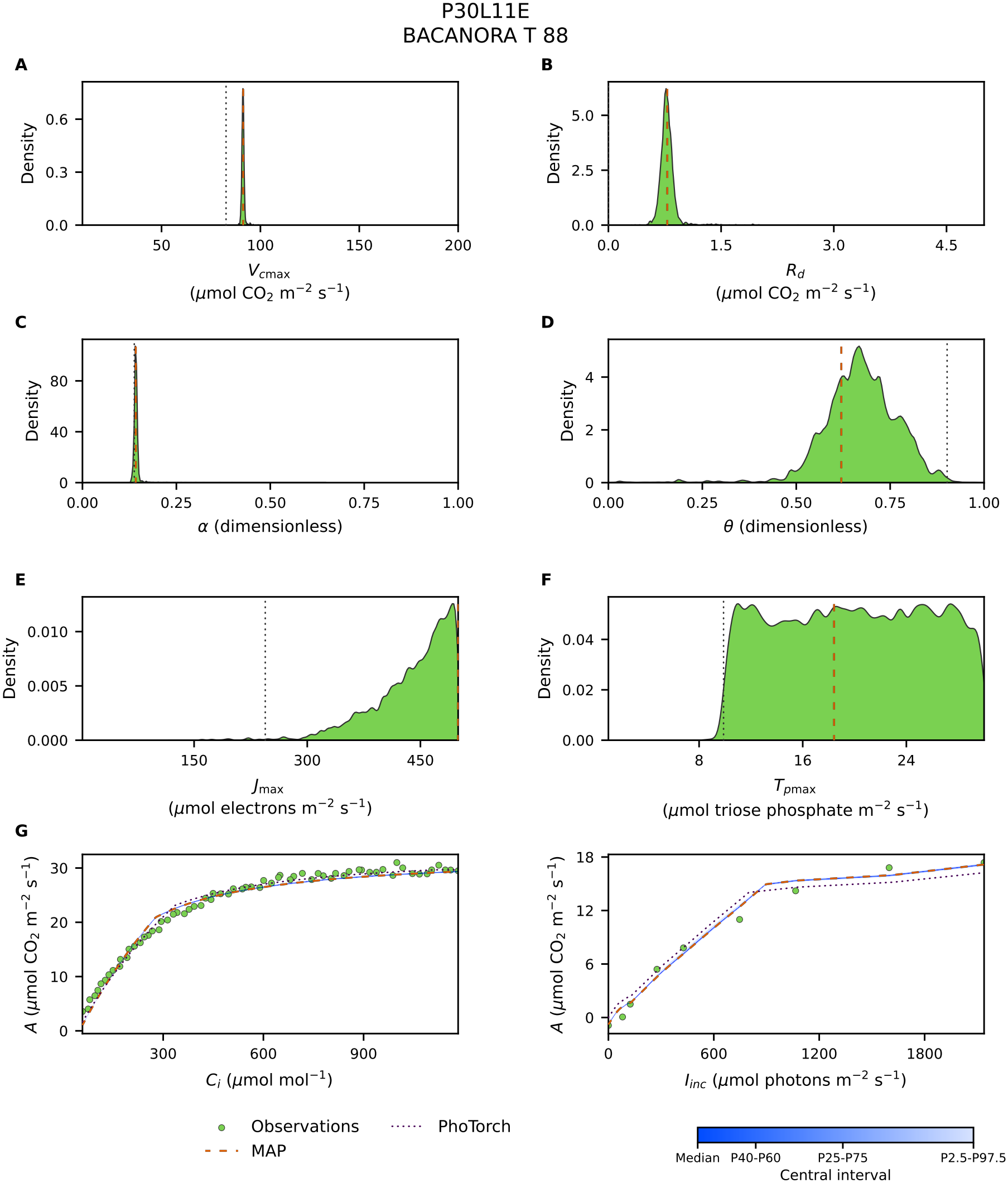
Joint estimation of six photosynthetic parameters for wheat cultivar BACANORA T 88, plant P30L11E, using PhotoBayes and PhoTorch. Both methods use the same RACiR CO_2_-response and light-response observations. The joint maximum a posteriori (MAP) estimate is the retained PhotoBayes parameter vector with the highest posterior density. **A:** Marginal posterior probability density function (PDF) of *V_c_* _max_. **B:** Marginal posterior PDF of *R_d_*. **C:** Marginal posterior PDF of *α*. **D:** Marginal posterior PDF of *θ*. **E:** Marginal posterior PDF of *J*_max_. **F:** Marginal posterior PDF of *T_p_* _max_. For all marginal PDFs (panels A to F), the green density shows the PhotoBayes posterior, the orange dashed vertical line marks the corresponding parameter coordinate of the joint MAP estimate, and the dark gray dotted vertical line marks the PhoTorch estimate. **G:** Fitted CO_2_ response (left) and light response (right). Green circles represent the experimental observations, orange dashed curves show predictions from the joint MAP estimate, and violet dotted curves show the PhoTorch fits. Blue shading shows pointwise posterior response intervals calculated from 10,000 joint posterior draws, with darker shading indicating narrower central intervals and outer boundaries enclosing the central 95% (P2.5–P97.5). PhoTorch is represented by a single fitted curve without an uncertainty band.

Figure 4 shows one plant of the CIMMYT check cultivar BACANORA (P30L11E) with 67 *A*– *C_i_* and 9 *A*–*I* observations. The marginal posteriors for *V_c_* _max_, *R_d_* and *α* all occupied very narrow regions of their priors (Figure 4A–C). The 95% posterior intervals were [90.074, 92.387] and [0.630, 0.968] *µ*mol CO_2_ m^−2^ s^−1^ for *V_c_* _max_ and *R_d_*, respectively, and [0.135, 0.157] mol electrons mol^−1^ photons for *α*. *θ* was less well constrained (95% interval [0.486, 0.843], Figure 4D). The marginal posterior density for *J*_max_ increased towards the upper prior bound of 500 *µ*mol electrons m^−2^ s^−1^ (95% interval [318.279, 498.266], Figure 4E). The posterior density for *T_p_* _max_ rose near 10 *µ*mol triose phosphate m^−2^ s^−1^ and remained fairly flat up to the upper prior bound (95% interval [10.454, 29.461], Figure 4F). Both the posterior median (20.004) and the sample MAP estimate for *T_p_* _max_ (18.420) fall on the flat part of the posterior and therefore carry little information.

For this plant, the pooled unweighted RMSE over the 76 observations was 1.071 *µ*mol CO_2_ m^−2^ s^−1^ for the PhotoBayes sample MAP and 0.947 for PhoTorch (Figure 4G, Table S4). For the light-response curve, the RMSE was 0.845 and 1.231, respectively, and for the CO_2_-response curve, 1.098 and 0.902. Each tool therefore fitted one curve more closely than the other. The PhotoBayes bands in Figure 4G show how the joint posterior parameter uncertainty propagates into the predicted response curves.

## 4 Discussion

### 4.1 A point estimate may provide an erroneous sense of precision

The fitted responses in the nested synthetic analyses closely reproduced the synthetic assimilation rates, even when some individual parameters differed substantially from the values used to generate the data (Figure 3). In Set F, for instance, the PhoTorch light-response fit had an RMSE of 0.0725 *µ*mol CO_2_ m^−2^ s^−1^, but its *J*_max_ estimate was 204.47 *µ*mol electrons m^−2^ s^−1^, compared with the synthetic value of 252.4 *µ*mol electrons m^−2^ s^−1^. This is not specific to PhoTorch: the PhotoBayes sample MAP, a commonly used reference vector among the posterior draws, also missed the true values, with *J*_max_ = 224.1 instead of 252.4 *µ*mol electrons m^−2^ s^−1^ and *T_p_* _max_ = 28.5 instead of 12.9 *µ*mol triose phosphate m^−2^ s^−1^. Any single vector, whether PhoTorch’s or our own MAP, can be far from the true values of poorly determined parameters, and only the posterior reveals this. In this synthetic experiment we know the true values; in a real experiment we would not, and a single inferred value would give a false sense of precision. In contrast, the wide posterior PDF for *J*_max_ shows directly that the model and measurement conditions cannot infer this parameter well (Figures 2 and 3).

More generally, as more parameters were inferred, several marginal posterior PDFs broadened while the residual error changed little: the RMSE at the PhotoBayes sample MAP remained around 0.45 *µ*mol CO_2_ m^−2^ s^−1^ in all six sets (Section 3.5; Table S2). The same holds for real measurements: in the wheat dataset, the paired light and CO_2_ response curves infer some parameters much better than others. The posteriors for *α* were narrow, whereas for *T_p_* _max_ the data typically set only a lower bound; in 34 of the 36 plants, its 95% posterior interval spanned at least half the width of the prior (Table S5; Section 4.2). Agreement between fitted and observed curves is therefore not sufficient to support a physiological interpretation of point parameter estimates.

### 4.2 What PDFs reveal beyond point estimates

The nested comparison shows how fixing versus inferring parameters affects the resulting uncertainty. Across Sets A–F, we inferred one additional parameter at each step while holding the others at their synthetic-true values. As more parameters were inferred jointly, the 95% P30L11E BACANORA T 88 posterior intervals widened for several parameters, including *V_c_* _max_. With more free parameters, more combinations of parameter values fit the curves equally well. This widening is not tuned or calibrated manually; it follows directly from Bayes’ theorem [Eq. 14; van de Schoot et al., 2021]. Conversely, fixing a parameter at an assumed value yields narrower intervals for the others, but these are conditional on the assumed value being correct (see also Section 4.6).

Marginal posterior PDFs summarize the uncertainty in each parameter after integrating over the others. The width, skewness and position of each marginal relative to its prior bounds show how much the observations have updated our knowledge of that parameter, and how much uncertainty remains. Earlier Bayesian analyses of photosynthesis measurements already showed the value of this approach for quantifying parameter uncertainty [Patrick et al., 2009; Xiao et al., 2021]. The joint posterior also preserves dependencies among parameters, allowing individual parameters to vary while their combination still produces a very similar predicted response. Predictions drawn from the joint posterior, such as the bands in Figure 3, calculated from 10,000 joint draws per set, therefore carry parameter uncertainty into the predicted response.

The interpretation of a marginal posterior also depends on the prior bounds. In the full synthetic model, the 97.5th percentile of *J*_max_ was close to its upper prior bound of 500 *µ*mol electrons m^−2^ s^−1^ (Tables 3 and 4), so it should not be interpreted as a physiological upper limit, as it may partly reflect the chosen prior. In contrast, a narrow posterior interval obtained under a wide prior can be taken as evidence of a well-inferred parameter.

*T_p_* _max_ represents a different case. It affects assimilation only through the minimum in Eq. 1: once *A_p_* exceeds *A_c_* and *A_j_*, any larger value of *T_p_* _max_ produces exactly the same predicted response. Hence, the likelihood is then flat above that threshold, and the posterior can only establish a lower bound, above which it remains approximately flat up to the upper prior bound. In all three synthetic scenarios, this lower bound lay within 3% of the true value (Tables 4 and S3), whereas the upper part of the posterior was set by the prior. This also explains why the transition from Rubisco to TPU limitation largely disappeared along the *A*–*C_i_* curve in Set F: most draws lie on the flat part of the *T_p_* _max_ posterior, where TPU does not limit within the measured range (Figure S5F). In the wheat plants, the *T_p_* _max_ posteriors typically had the same one-sided shape (Section 3.10). A point estimate of such a parameter, whether a MAP, a median or a least-squares fit, falls at an arbitrary position on this plateau; a one-sided bound (e.g., the 2.5th percentile) is the appropriate summary.

### 4.3 Sequential fitting can mask uncertainty in parameter estimates

Sequential fitting makes parameter estimation easier because it fits the data in steps. The problem is that if a parameter affects more than one part of the data, fixing its value in the first steps prevents later parts of the data from improving its estimate. A classic example is estimating *R_d_* from a light response curve before fitting the CO_2_ response curve. The Kok method [Kok, 1948] estimates apparent respiration in the light by extrapolating the linear portion of the low-light response above the light compensation point to zero irradiance [Busch et al., 2024]. When *R_d_* is estimated from the low-light intercept and held fixed while fitting the *A*–*C_i_* curve, the estimates of *V_c_* _max_ and *J*_max_ are conditional on the assigned *R_d_* value [for example, Yin et al., 2009; Vélez-Ramírez et al., 2014]. A second example is splitting a single *A*–*C_i_* curve into regions. Dubois et al. [2007, Fig. 3] estimated *V_c_* _max_ and *R_d_* from the low-*C_i_* observations of a soybean leaf and then held *R_d_* fixed while estimating *J* from the high-*C_i_* observations. The sequential and joint estimates were very close when the cutoff was near the transition point inferred from the full curve, but moving one observation into the low-*C_i_* subset reduced both the *V_c_* _max_ and *J* estimates. Moreover, after evaluating six fitting procedures, Miao et al. [2009] recommended estimating the parameters jointly from the full *A*–*C_c_* curve.

We therefore recommend fitting the full dataset of each leaf in one joint fit, so that all observations from one or more curves contribute to the parameters they share. One approach is to infer all free parameters together, as PhoTorch and PhotoBayes do. Another is to update groups of parameters sequentially, using the same criterion for the full dataset at each step and returning to each group after the others have been updated [Grippo and Sciandrone, 2000]. In the respiration example, the light response curve could provide an initial estimate of *R_d_*, which both curves would then refine.

### 4.4 Assigning a single biochemical limitation to each observation masks uncertainty in parameter estimates

Even when the full *A*–*C_i_* curve is fitted jointly, parameter estimates can be sensitive to how the fitting procedure decides which biochemical process limits assimilation at each observation. In the classic Excel-based tool of Sharkey et al. [2007], the user must assign each observation to Rubisco, RuBP regeneration or TPU limitation. Near the transition from Rubisco to RuBP regeneration limitation, that assignment determines whether the observed assimilation rate is compared with *A_c_* or *A_j_*, and thus whether the observation contributes to the estimate of *V_c_* _max_ or of *J* . As Busch et al. [2024] point out, different fitting tools make this decision differently. The default routine in Plantecophys derives the transition from the fitted component rates across the full curve, without requiring the user to specify a cutoff [Duursma, 2015]. The photosynthesis R package evaluates a range of candidate transition points and then assesses the resulting fits for physiological plausibility [Stinziano et al., 2021].

Methods that assign a single limitation to each observation must retain one assignment in the final fit, even when the data support more than one. Whether the user makes that choice or the fitting routine selects the assignment that minimizes the residual sum of squares, the reported parameter estimates are conditional on it. PhotoBayes makes no assignment: for each posterior draw, the minimum of *A_c_*, *A_j_* and *A_p_* (Eq. 1) determines the predicted assimilation at each observation, with no added penalties. If the measurements do not clearly locate a transition, draws with different limiting processes fit the data similarly well, and all of them contribute to the marginal posterior of each parameter according to their relative support.

Our results show this uncertainty in the six nested sets and the two alternative scenarios (Section 3.9). Along the *A*–*C_i_* curve, the *C_i_* at which limitation shifted from Rubisco to TPU varied among draws in Sets A–E (Figure S5A–E, left), and in the low-N scenario, draws above *C_i_* ≈ 950 *µ*mol mol^−1^ were divided between RuBP regeneration and TPU limitation (Figure S4C). Along the *A*–*I* curve, the transition from RuBP regeneration to Rubisco limitation remained near the same irradiance in all sets, but as more parameters were inferred, a small fraction of draws predicted Rubisco limitation from much lower irradiances (Figure S5E–F, right).

### 4.5 Residual error and the sampling distribution of point estimates do not quantify parameter uncertainty

When only *V_c_* _max_ was inferred, PhotoBayes and PhoTorch gave very similar pooled residual errors (Table S2). As more parameters were inferred, the RMSE at the PhotoBayes sample MAP remained around 0.45 *µ*mol CO_2_ m^−2^ s^−1^, whereas PhoTorch’s increased in Sets C–F. PhoTorch gives equal weight to all squared assimilation residuals and adds penalties that favor an expected sequence of biochemical limitations along the *A*–*C_i_* curve (Lei et al., 2025, Eqs. 14– 17). In addition, PhoTorch version 1.4.7 modified the published penalty rules: it now favors an electron-transport-limited rate (*A_j_*) at or below the Rubisco-limited rate (*A_c_*) over a range of intermediate *C_i_*, and reduces the weight of some transition penalties during optimization. We suspect that, with more free parameters, PhoTorch favored parameter combinations that bring the limiting rates closer to their expected order, even at the cost of a higher RMSE. PhotoBayes, by contrast, uses a Gaussian likelihood (Eq. 16) that weights each squared residual by the inverse of its measurement error variance (Eq. 9). This difference in weighting is also consistent with the results in Figure 4G, where each tool fitted one curve more closely. The 67 *A*–*C_i_* observations dominate the unweighted SSE in both fits, whereas the smaller measurement error variance of the steady-state protocol gives each of the 9 *A*–*I* observations greater weight in the PhotoBayes likelihood.

The 250-resampling Monte Carlo study provided the sampling distribution of the PhoTorch estimates, that is, how the point estimate varies across repeated measurements of the same leaf. This distribution gives some idea of the estimator’s variability, but it is not a suitable basis for conclusions about the parameters. The central 95% sampling interval for the PhoTorch estimates excluded the true value in 10 of the 21 parameter–set combinations and was, in several cases, much narrower than the corresponding 95% posterior interval from PhotoBayes (Table 4). These exclusions show that even an idealized replication of the experiment 250 times, which is impossible in practice, does not turn a point estimator into a reliable measure of uncertainty.

The posterior answers a different question. It describes the uncertainty in the parameters given one observed dataset, and the effect of measurement noise is already included through the observation model in the likelihood. Repeated curves on the same leaf are therefore not needed to quantify this measurement-derived uncertainty. Biological replication remains necessary, however, because the posterior of one leaf does not describe variation among the population. Each synthetic dataset analyzed here is itself one realization of the simulated observations, and the three synthetic scenarios provide independent realizations. Across them, the PhotoBayes 95% posterior intervals contained the generating value in all but three cases, each lying just outside its interval: *V_c_* _max_ in Set A, by 0.073 *µ*mol CO_2_ m^−2^ s^−1^, and *V_c_* _max_ and *R_d_* in the P35L4C scenario, both of which enter *A_c_* and therefore deviate together. Occasional exclusions of this kind are expected from 95% intervals. For *T_p_* _max_, including the true value is less informative because of the one-sided shape of its posterior (Section 4.2); the relevant check is that its lower bound lies close to the true value, which it did in all three scenarios.

### 4.6 Measurement error must be characterized for each protocol

Posterior uncertainty is driven by both the photosynthesis model and the observation model. The assimilation error standard deviations obtained from the empty-chamber calibrations were 0.091 to 0.134 *µ*mol CO_2_ m^−2^ s^−1^ for the steady-state protocol and 0.275 to 0.752 *µ*mol CO_2_ m^−2^ s^−1^ for the RACiR protocol (Figure 1B–D). These protocol-specific ranges show that separate error scales must be applied to the two protocols.

The LI-6800 manual [LI-COR, Inc., 2026] states that the CO_2_ analyzer signal noise is no greater than 0.1 *µ*mol mol^−1^ root mean square over a 4 s period at a reference concentration of 400 *µ*mol mol^−1^; however, this is only the inherent noise of the CO_2_ concentration measurement. How it propagates into the assimilation-rate error depends on the actual measurement conditions. In their simulation framework, Xiao et al. [2021] used a truncated Gaussian error model with an assimilation error scale of 0.1 *µ*mol m^−2^ s^−1^, substantially lower than the error we observed for the RACiR protocol. In Bayesian inference, an error scale that is too low over-weights residual differences in the likelihood and can lead to posterior distributions that are unrealistically narrow and potentially misleading.

### 4.7 Implications and outlook

Reporting fitted parameters without their uncertainty can be misleading about their precision, which in turn affects how we compare genotypes, treatments, or environments. A difference between parameters inferred under two conditions could reflect genuine biological variation, but it could equally result from each dataset being compatible with a range of parameter combinations. The same applies when a single fitted parameter vector is used in crop growth models. Instead, drawing parameter vectors from the joint posterior propagates the uncertainty into the predicted assimilation rate, and the same draws give the probability of each biochemical limitation at a given *C_i_* or irradiance (Figure S5). In the wheat lines analyzed here, PhotoBayes showed which parameters the paired curves resolved well enough to compare across leaves, such as *V_c_* _max_ and *α*, and which they did not, such as *T_p_* _max_.

From these results, we make four recommendations for estimating and reporting photosynthetic parameters from gas-exchange data: (i) characterize the measurement error of each protocol; (ii) when *T_p_* _max_ is of interest, include measurements under conditions in which TPU limits assimilation; (iii) fit all curves of a leaf jointly; and (iv) report whole posterior distributions and probability intervals, or one-sided bounds for parameters such as *T_p_* _max_, rather than point estimates alone.

PhotoBayes currently analyzes one leaf at a time. We are developing a hierarchical Bayesian extension that will carry the uncertainty of individual leaf estimates into population-level comparisons. Joint inference also gives greater freedom in how gas exchange data are collected. Because PhotoBayes uses the t-walk to fit the nonlinear photosynthesis model directly, observations do not need to be arranged into classic dose-response curves. Xiao et al. [2021] showed that adding low-CO_2_ measurements at low irradiance improved parameter estimation. We are developing alternative protocols that take advantage of this flexibility by varying CO_2_ and irradiance within the same measurement sequence.

## Acknowledgments

This work was supported by UNAM-PAPIIT grants IA207519, IA207021, and IN221126. The Consejo Nacional de Ciencia y Tecnología (CONACYT) funded the LI-6800 photosynthesis system through infrastructure grant 294511. UGPG thanks the Posgrado en Ciencias Biológicas at the Universidad Nacional Autónoma de México for supporting his MSc research and the Consejo Nacional de Humanidades, Ciencias y Tecnologías (CONAHCYT) for his MSc fellowship. JAC and AC are partially founded by a ONRG grant N62909-24-1-2016. We thank Matthew Reynolds (CIMMYT) for providing the wheat lines and for productive discussions.

## Author Contributions

JAC, ACK, HAPH and AIVR conceived the study. UGPG, JAC and ACK developed the software. UGPG and AIVR grew the wheat plants, measured leaf gas exchange and analyzed the data. All authors reviewed and approved the final manuscript. AIVR secured funding and coordinated the project.

## Data Availability Statement

The Photo-Bayes GitHub repository contains the Python code, installation instructions, and leaf gas exchange data used in this work. The data directory contains one CSV file per plant with both the CO_2_-response and light-response data for each of the 36 wheat plants. An accompanying data dictionary defines each column. The gas exchange variable names and units follow the published reporting conventions Ely et al. [2021]. A worked example shows how to fit both response curves simultaneously for a single plant, how to check the Markov chain, and how to visualize uncertainty in the parameter estimates and fitted curves.

## References

C. J. Bernacchi, E. L. Singsaas, C. Pimentel, A. R. Portis, Jr., and S. P. Long. Improved temperature response functions for models of Rubisco-limited photosynthesis. Plant, Cell & Environment, 24:253–259, 2001. doi: 10.1111/j.1365-3040.2001.00668.x. URL 10.1111/j.1365-3040.2001.00668.x.

Florian A. Busch, Elizabeth A. Ainsworth, Anna Amtmann, Amanda P. Cavanagh, Steven M. Driever, John N. Ferguson, Johannes Kromdijk, Tracy Lawson, Andrew D. B. Leakey, Jack S. A. Matthews, Katherine Meacham-Hensold, Richard L. Vath, Silvere Vialet-Chabrand, Berkley J. Walker, and Maria Papanatsiou. A guide to photosynthetic gas exchange measurements: Fundamental principles, best practice and potential pitfalls. Plant, Cell & Environment, 47(9):3344–3364, September 2024. ISSN 0140-7791. doi: 10.1111/pce.14815. URL https://doi.org/10.1111/pce.14815.

J. A. Christen and C. Fox. A general purpose sampling algorithm for continuous distributions (the t-walk). Bayesian Analysis, 5(2):263–281, June 2010. doi: 10.1214/10-BA603. URL https://doi.org/10.1214/10-BA603.

Jean-Jacques B. Dubois, Edwin L. Fiscus, Fitzgerald L. Booker, Michael D. Flowers, and Chantal D. Reid. Optimizing the statistical estimation of the parameters of the Farquhar–von Caemmerer–Berry model of photosynthesis. New Phytologist, 176(2):402–414, 2007. doi: 10.1111/j.1469-8137.2007.02182.x. URL https://doi.org/10.1111/j.1469-8137.2007.02182.x.

Remko A. Duursma. Plantecophys – an R package for analysing and modelling leaf gas exchange data. PLOS ONE, 10(11):e0143346, 2015. doi: 10.1371/journal.pone.0143346. URL https://doi.org/10.1371/journal.pone.0143346.

Kim S. Ely, Alistair Rogers, Deborah A. Agarwal, Elizabeth A. Ainsworth, Loren P. Albert, Ashehad Ali, Jeremiah Anderson, Michael J. Aspinwall, Chandra Bellasio, Carl Bernacchi, Steve Bonnage, Thomas N. Buckley, James Bunce, Angela C. Burnett, Florian A. Busch, Amanda Cavanagh, Lucas A. Cernusak, Robert Crystal-Ornelas, Joan Damerow, Kenneth J. Davidson, Martin G. De Kauwe, Michael C. Dietze, Tomas F. Domingues, Mirindi Eric Dusenge, David S. Ellsworth, John R. Evans, Paul P.G. Gauthier, Bruno O. Gimenez, Elizabeth P. Gordon, Christopher M. Gough, Aud H. Halbritter, David T. Hanson, Mary Heskel, J. Aaron Hogan, Jason R. Hupp, Kolby Jardine, Jens Kattge, Trevor Keenan, Johannes Kromdijk, Dushan P. Kumarathunge, Julien Lamour, Andrew D.B. Leakey, David S. LeBauer, Qianyu Li, Marjorie R. Lundgren, Nate McDowell, Katherine Meacham-Hensold, Belinda E. Medlyn, David J.P. Moore, Robinson Negrón-Juárez, Ülo Niinemets, Colin P. Osborne, Alexandria L. Pivovaroff, Hendrik Poorter, Sasha C. Reed, Youngryel Ryu, Alvaro Sanz-Saez, Stephanie C. Schmiege, Shawn P. Serbin, Thomas D. Sharkey, Martijn Slot, Nicholas G. Smith, Balasaheb V. Sonawane, Paul F. South, Daisy C. Souza, Joseph Ronald Stinziano, Ellen Stuart-Haëntjens, Samuel H. Taylor, Mauricio D. Tejera, Johan Uddling, Vigdis Vandvik, Charuleka Varadharajan, Anthony P. Walker, Berkley J. Walker, Jeffrey M. Warren, Danielle A. Way, Brett T. Wolfe, Jin Wu, Stan D. Wullschleger, Chonggang Xu, Zhengbing Yan, and Dedi Yang. A reporting format for leaf-level gas exchange data and metadata. Ecological Informatics, 61:101232, March 2021. ISSN 1574-9541. doi: 10.1016/j.ecoinf.2021.101232. URL https://www.sciencedirect.com/science/article/pii/S1574954121000236.

G. D. Farquhar, S. von Caemmerer, and J. A. Berry. A biochemical model of photosynthetic CO2 assimilation in leaves of C3 species. Planta, 149(1):78–90, June 1980. ISSN 1432-2048. doi: 10.1007/BF00386231. URL https://doi.org/10.1007/BF00386231.

Charles J Geyer. Practical markov chain monte carlo. Statistical science, pages 473–483, 1992.

Luigi Grippo and Marco Sciandrone. On the convergence of the block nonlinear Gauss–Seidel method under convex constraints. Operations Research Letters, 26(3):127–136, 2000. doi: 10.1016/S0167-6377(99)00074-7. URL https://doi.org/10.1016/S0167-6377(99)00074-7.

Bessel Kok. A critical consideration of the quantum yield of Chlorella-photosynthesis. Enzymologia, 13:1–56, 1948.

Tong Lei, Kyle T. Rizzo, and Brian N. Bailey. PhoTorch: a robust and generalized biochemical photosynthesis model fitting package based on PyTorch. Photosynthesis Research, 163(2):21, March 2025. ISSN 1573-5079. doi: 10.1007/s11120-025-01136-7. URL https://doi.org/10.1007/s11120-025-01136-7.

Using the LI-6400/LI-6400XT Portable Photosynthesis System, Version 6. LI-COR Biosciences, Lincoln, NE, USA, 2008. Section on diffusion leaks.

LI-COR, Inc. *Using the LI*-*6800 Portable Photosynthesis System firmware v2.2*, 2026. URL https://www.licor.com/support/LI-6800/manuals.html. Document 984-19739. See the Specifications for analyzer signal noise.

Edward B. Lochocki, Coralie E. Salesse-Smith, and Justin M. McGrath. PhotoGEA: An R package for closer fitting of photosynthetic gas exchange data with non-gaussian confidence interval estimation. Plant, Cell & Environment, 48(7):5104–5119, 2025. doi: 10.1111/pce.15501. URL https://doi.org/10.1111/pce.15501.

Zewei Miao, Ming Xu, Richard G. Lathrop, Jr., and Yufei Wang. Comparison of the *A*–*C_c_* curve fitting methods in determining maximum ribulose 1·5-bisphosphate carboxylase/oxygenase carboxylation rate, potential light saturated electron transport rate and leaf dark respiration. *Plant*, Cell & Environment, 32(2):109–122, 2009. doi: 10.1111/j.1365-3040.2008.01900.x. URL https://doi.org/10.1111/j.1365-3040.2008.01900.x.

Gemma Molero, Ryan Joynson, Francisco J. Pinera-Chavez, Laura-Jayne Gardiner, Carolina Rivera-Amado, Anthony Hall, and Matthew P. Reynolds. Elucidating the genetic basis of biomass accumulation and radiation use efficiency in spring wheat and its role in yield potential. Plant Biotechnology Journal, 17(7):1276–1288, July 2019. ISSN 1467-7644. doi: 10.1111/pbi.13052. URL https://doi.org/10.1111/pbi.13052.

Adam Paszke, Sam Gross, Francisco Massa, Adam Lerer, James Bradbury, Gregory Chanan, Trevor Killeen, Zeming Lin, Natalia Gimelshein, Luca Antiga, Alban Desmaison, Andreas Köpf, Edward Yang, Zach DeVito, Martin Raison, Alykhan Tejani, Sasank Chilamkurthy, Benoit Steiner, Lu Fang, Junjie Bai, and Soumith Chintala. Pytorch: An imperative style, high-performance deep learning library, 2019. URL https://arxiv.org/abs/1912.01703.

L. D. Patrick, K. Ogle, and D. T. Tissue. A hierarchical Bayesian approach for estimation of photosynthetic parameters of C3 plants. Plant, Cell & Environment, 32(12):1695– 1709, 2009. doi: 10.1111/j.1365-3040.2009.02029.x. URL https://doi.org/10.1111/j.1365-3040.2009.02029.x.

Thomas D. Sharkey, Carl J. Bernacchi, Graham D. Farquhar, and Eric L. Singsaas. Fitting photosynthetic carbon dioxide response curves for C_3_ leaves. Plant, Cell & Environment, 30(9):1035–1040, 2007. doi: 10.1111/j.1365-3040.2007.01710.x. URL https://doi.org/10.1111/j.1365-3040.2007.01710.x.

Joseph R. Stinziano, Patrick B. Morgan, Douglas J. Lynch, Aaron J. Saathoff, Dayle K. McDer-mitt, and David T. Hanson. The rapid A–Ci response: photosynthesis in the phenomic era. Plant, Cell & Environment, 40(8):1256–1262, August 2017. ISSN 0140-7791. doi: 10.1111/pce.12911. URL https://doi.org/10.1111/pce.12911.

Joseph R. Stinziano, Cassaundra Roback, Demi Sargent, Bridget K. Murphy, Patrick J. Hud-son, and Christopher D. Muir. Principles of resilient coding for plant ecophysiologists. AoB PLANTS, 13(5):plab059, 2021. doi: 10.1093/aobpla/plab059. URL https://doi.org/10.1093/aobpla/plab059.

R. van de Schoot, S. Depaoli, R. King, B. Kramer, K. Märtens, M. G. Tadesse, M. Vannucci, A. Gelman, D. Veen, J. Willemsen, and C. Yau. Bayesian statistics and modelling. Nature Reviews Methods Primers, 1(1):1, 2021. doi: 10.1038/s43586-020-00001-2. URL https://doi.org/10.1038/s43586-020-00001-21.

Aarón I. Vélez-Ramírez, Wim van Ieperen, Dick Vreugdenhil, Pieter M. J. A. van Poppel, Ep Heuvelink, and Frank F. Millenaar. A single locus confers tolerance to continuous light and allows substantial yield increase in tomato. Nature Communications, 5:4549, 2014. doi: 10.1038/ncomms5549. URL https://doi.org/10.1038/ncomms5549.

Susanne von Caemmerer. Biochemical models of leaf photosynthesis. Number 2 in Techniques in Plant Sciences. CSIRO, Collingwood, Australia, 2000. ISBN 0 643 06379 X.

Aarón I. Vélez-Ramírez, Juan de Dios Moreno, Uriel G. Pérez-Guerrero, Antonio M. Juarez, Hector Castillo-Arriaga, Josefina Vázquez-Medrano, and Ilane Hernández-Morales. An open-source LED lamp for use with the LI-6800 photosynthesis system. Applications in Plant Sciences, 13(1):e11622, January 2025. ISSN 2168-0450. doi: 10.1002/aps3.11622. URL https://doi.org/10.1002/aps3.11622.

Yingnan Wei, Zipiao Ye, Chongya Jiang, Carl J. Bernacchi, Chutao Liang, Gang Zhao, Ning Yao, Xinyi Fan, Qiang Yu, and Genghong Wu. Leaf CO_2_ response curve fitting method matters: cross-tool assumptions spread photosynthetic parameters and bias leaf–canopy photosynthesis. New Phytologist, 251(5):2427–2445, 2026. doi: 10.1111/nph.71358. URL https://doi.org/10.1111/nph.71358.

Yi Xiao, Jen Sloan, Chris Hepworth, Colin P. Osborne, Andrew J. Fleming, Xingyuan Chen, and Xin-Guang Zhu. Estimating uncertainty: A Bayesian approach to modelling photosynthesis in C3 leaves. Plant, Cell & Environment, 44(5):1436–1450, May 2021. ISSN 0140-7791. doi: 10.1111/pce.13995. URL https://doi.org/10.1111/pce.13995.

X. Yin and P.C. Struik. C3 and C4 photosynthesis models: An overview from the perspective of crop modelling. Recent Advances in Crop Growth Modelling, 57(1):27–38, December 2009. ISSN 1573-5214. doi: 10.1016/j.njas.2009.07.001. URL https://www.sciencedirect.com/science/article/pii/S1573521409000025.

X. Yin, J. Gu, M. Dingkuhn, and P. C. Struik. A model-guided holistic review of exploiting natural variation of photosynthesis traits in crop improvement. Journal of Experimental Botany, 73(10):3173–3188, 2022. doi: 10.1093/jxb/erac109. URL https://doi.org/10.1093/jxb/erac109.

Xinyou Yin, Paul C. Struik, Pascual Romero, Jeremy Harbinson, Jochem B. Evers, Peter E. L. Van Der Putten, and Jan Vos. Using combined measurements of gas exchange and chlorophyll fluorescence to estimate parameters of a biochemical C3 photosynthesis model: a critical appraisal and a new integrated approach applied to leaves in a wheat (Triticum aestivum) canopy. Plant, Cell & Environment, 32(5):448–464, May 2009. ISSN 0140-7791. doi: 10.1111/j.1365-3040.2009.01934.x. URL https://doi.org/10.1111/j.1365-3040.2009.01934.x.

