## Supporting Information for "PhotoBayes: a Bayesian inference tool that shows how precisely individual photosynthetic parameters can be estimated from experimental measurements"

### Contents



**Calibration**
Figure S1: Empty-chamber zero calibration
Figure S2: Reference and corrected intercellular $CO_2$

**Synthetic inference**
Figure S3: Parameter estimates for two additional synthetic scenarios
Figure S4: Response predictions for two additional synthetic scenarios
Figure S5: Posterior probabilities of biochemical limitation in the nested fits
Table S1: Posterior-energy MCMC diagnostics for the eight synthetic analyses
Table S2: Synthetic residual fit summaries
Table S3: Parameter recovery in the two additional synthetic scenarios

**Empirical summary**
Table S4: Empirical residual fit summaries
Table S5: Empirical parameter estimates

**Individual-plant results**
Figures S6–S40: Individual-plant inference catalog

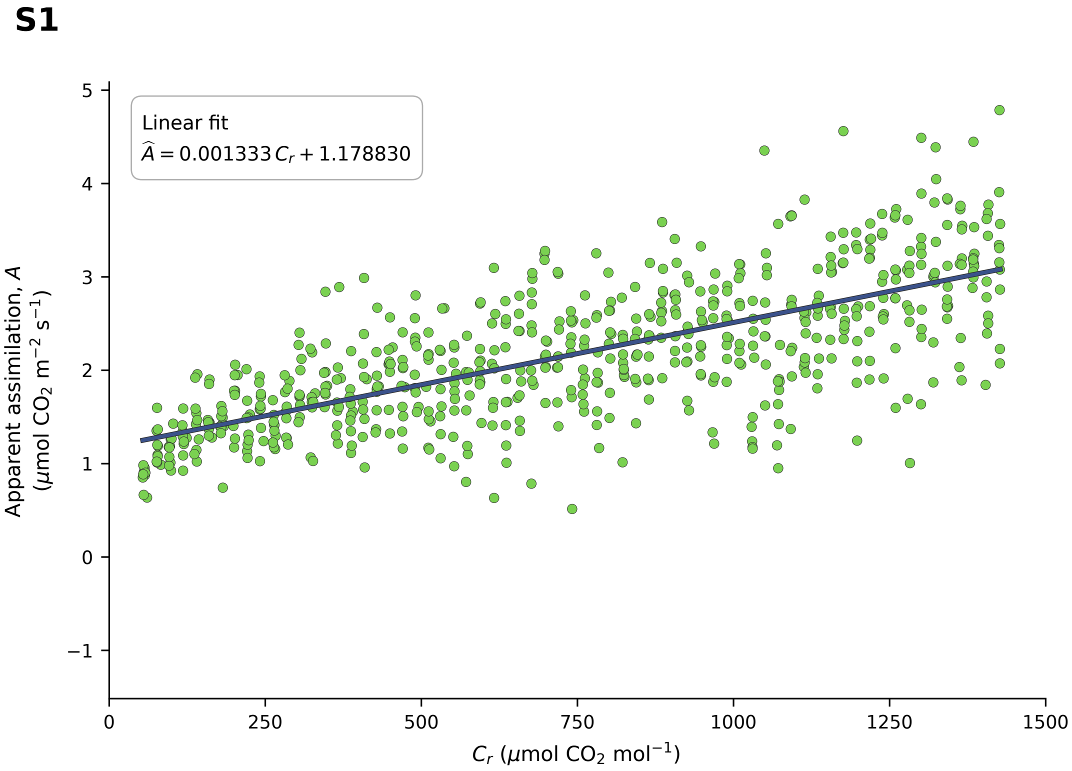


Figure S1: **Linear calibration of empty-chamber apparent assimilation against reference $CO_2$ ($C_r$).** Green circles are the observations from ten pooled empty-chamber RACiR ramps, after the first five readings of each ramp were removed. The solid blue line is the linear least-squares regression of apparent assimilation ($A$) on $C_r$, and the inset gives the fitted equation ($\widehat{A}$, predicted apparent assimilation). The residuals from this fit are shown in Figure **??**C.

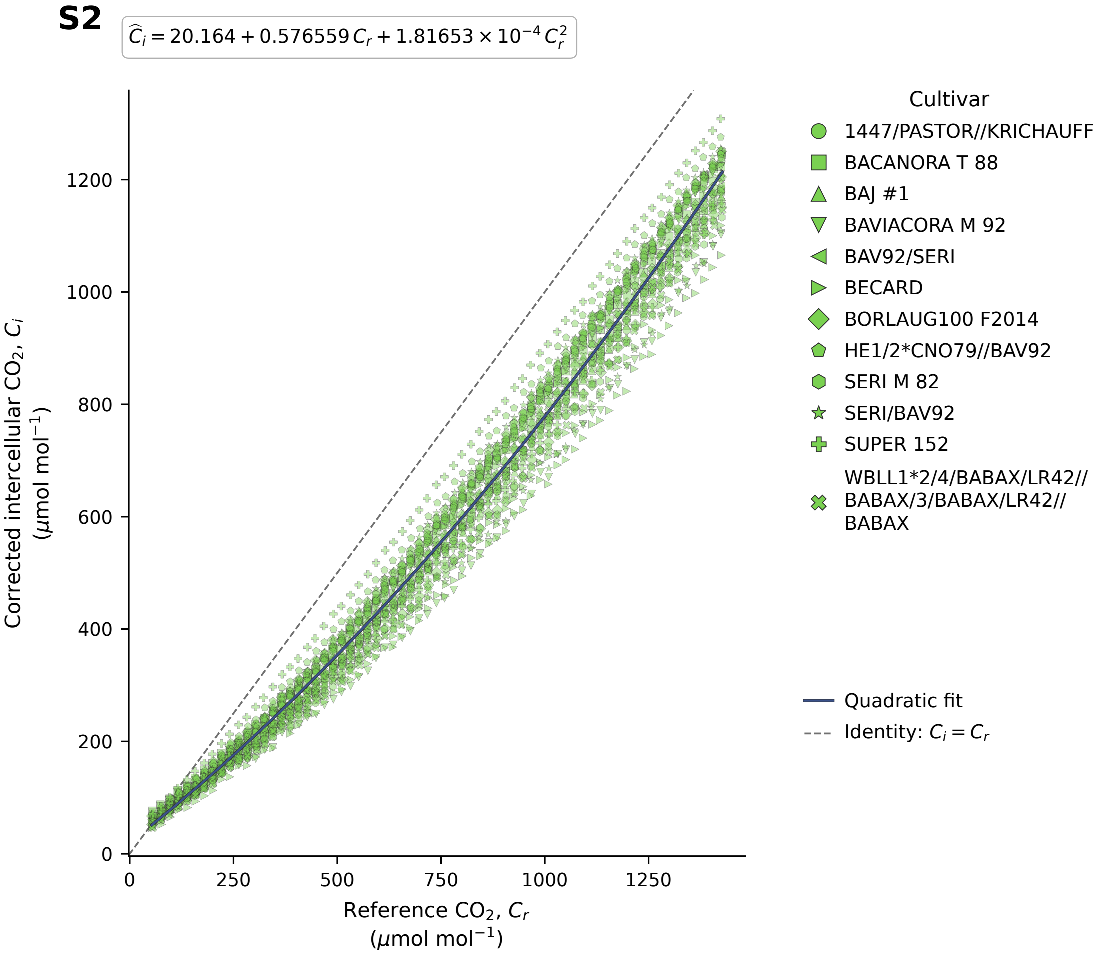



Figure S2: **Mapping from reference $CO_2$ ($C_r$) to intercellular $CO_2$ ($C_i$) in RACiR measurements, pooled across wheat lines.** Green symbols are the observations from 36 plants of 12 wheat lines; the symbol shape identifies the line (see legend). The solid blue curve is the quadratic ordinary least-squares regression of $C_i$ on $C_r$, fitted to all observations pooled across plants and lines, and the inset gives its equation. The dashed gray line is the identity line ($C_i = C_r$). The fitted curve is the $C_r$-to-$C_i$ mapping used to generate the synthetic RACiR observations (Section 2.4; Figure **??**F).

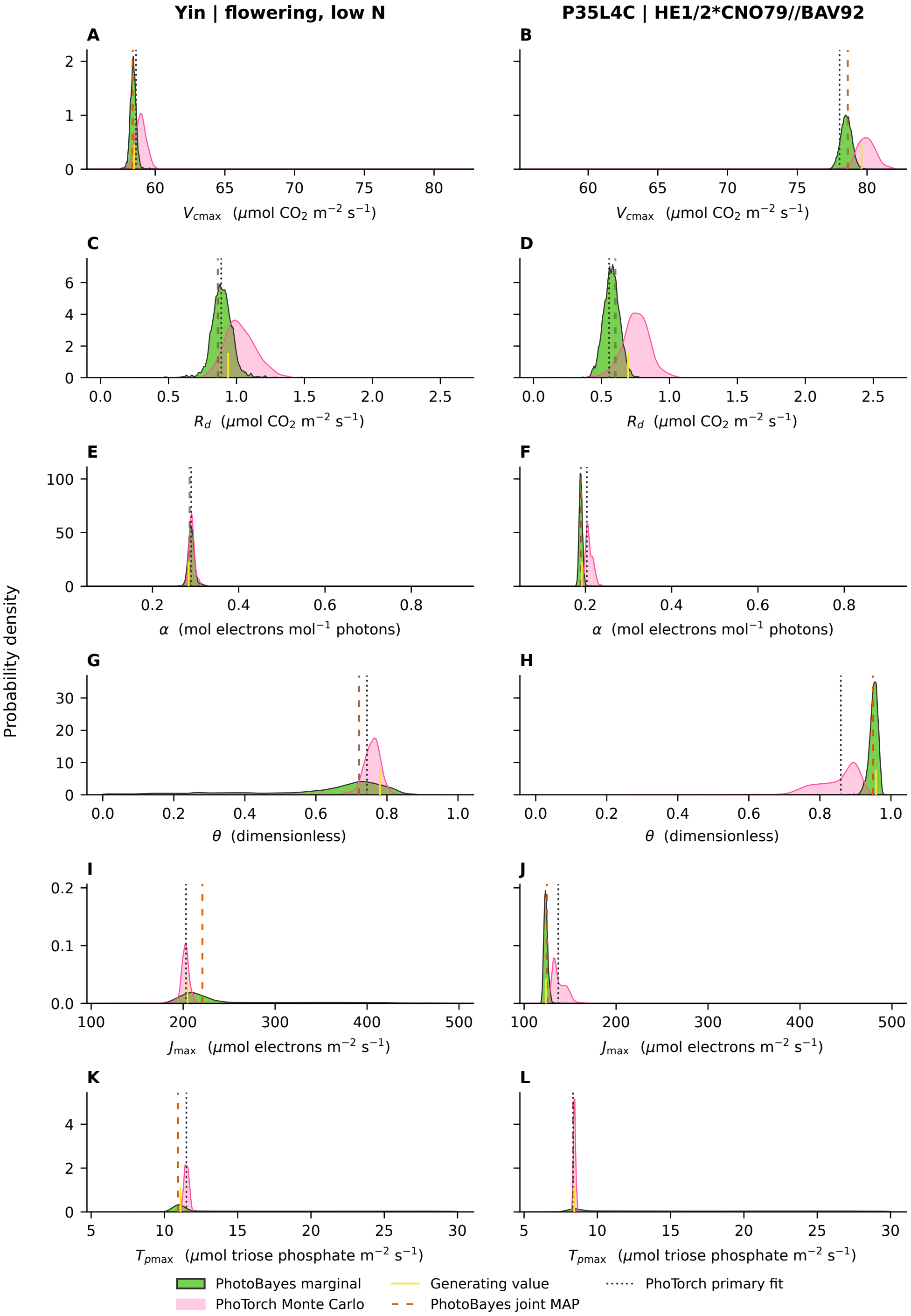


Figure S3: **Joint parameter inference for two additional synthetic wheat scenarios.** The left column uses the low-nitrogen wheat values from Yin et al. and the right column uses the joint PhotoBayes MAP estimate for plant P35L4C as the generating vector. Panels A–B show $V_{c\,\mathrm{max}}$, C–D show $R_d$, E–F show $\alpha$, G–H show $\theta$, I–J show $J_{\mathrm{max}}$, and K–L show $T_{p\,\mathrm{max}}$. Green densities represent PhotoBayes marginal posteriors from one million retained draws per scenario. Fuchsia densities represent PhoTorch estimates from 250 independent realizations of measurement noise per scenario. Short yellow markers identify the generating values, orange dashed lines indicate the coordinates of the joint PhotoBayes MAP, and dark gray dotted lines indicate the PhoTorch fit to the primary dataset.

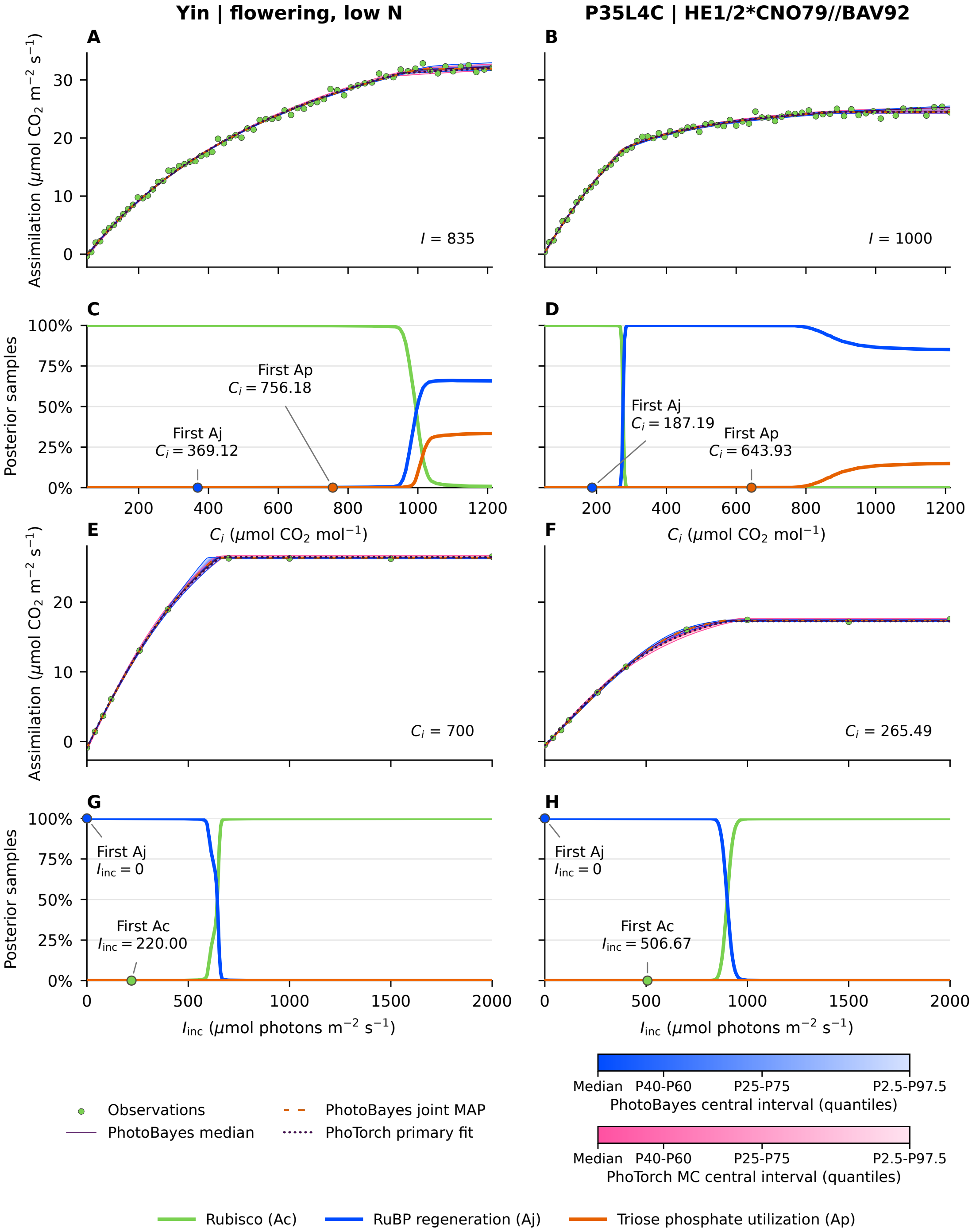


Figure S4: **Response predictions and biochemical limitation in two additional synthetic wheat scenarios.** The left column shows the low-nitrogen scenario from Yin et al. and the right column shows the P35L4C scenario. Panels A–B show $CO_2$ responses and panels E–F show light responses. Green points show the primary synthetic observations. Orange dashed curves are the joint PhotoBayes MAP predictions, solid violet curves are pointwise PhotoBayes posterior medians, and dotted violet curves show the primary PhoTorch fits. Blue bands show pointwise central 95% intervals from 10,000 joint PhotoBayes posterior draws. Fuchsia bands show the corresponding variation across 250 PhoTorch Monte Carlo fits. Darker shading marks narrower central intervals. Panels C–D and G–H show the percentages of the same PhotoBayes draws limited by Rubisco carboxylation ($A_c$, green), RuBP regeneration ($A_j$, blue), and triose phosphate utilization ($A_p$, orange). Markers labeled *First* identify the first grid point with a positive percentage for the indicated limitation.

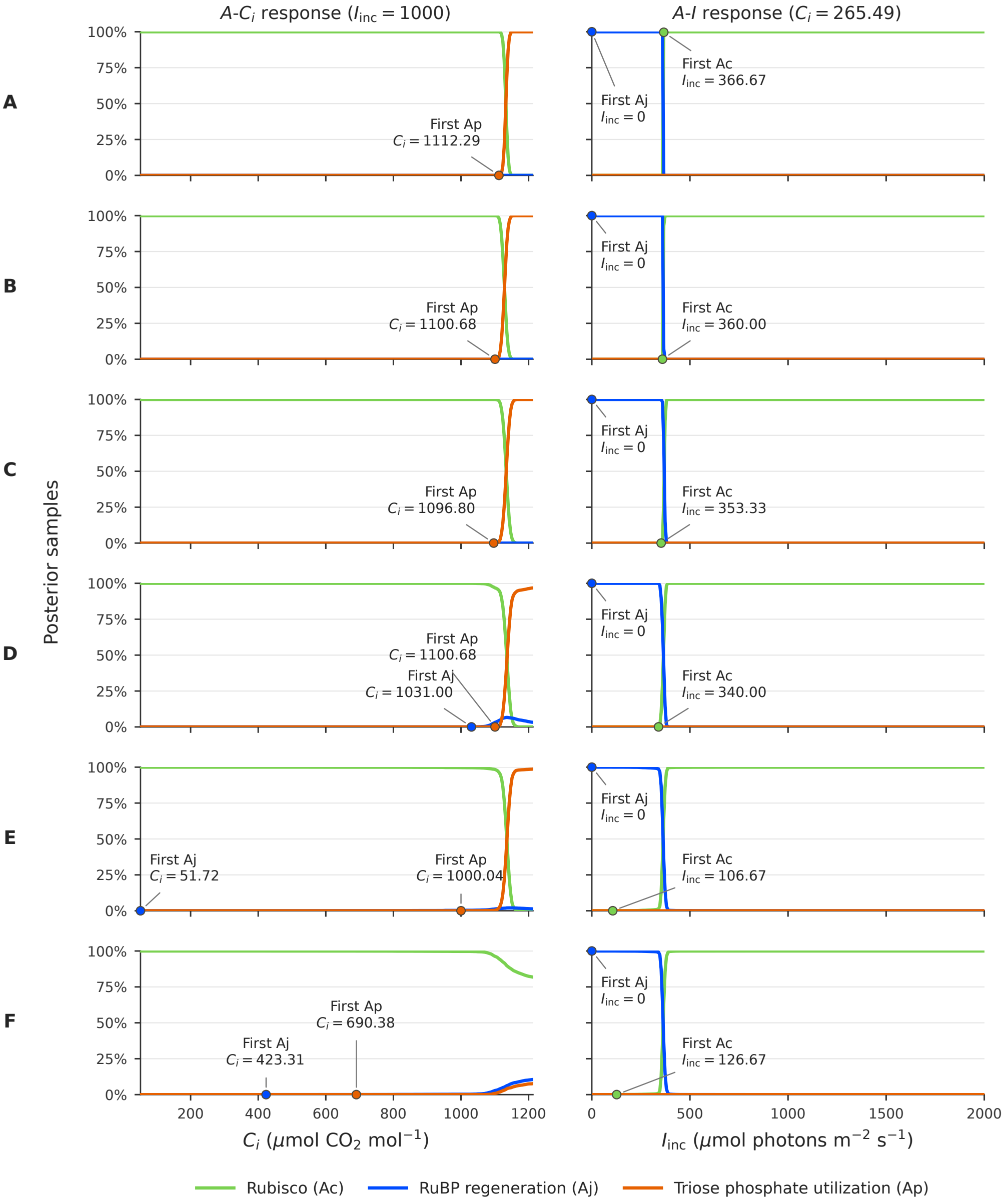


Figure S5: **Posterior probabilities of biochemical limitation along the synthetic $CO_2$ and light response curves.** Rows A–F correspond to Sets A–F in Figures 2 and 3. In Set A, only $V_{c\,max}$ is estimated. Sets B–F successively add $R_d$, $\alpha$, $\theta$, $J_{max}$, and $T_{p\,max}$, with all parameters excluded from inference held at their synthetic values. The left-hand column shows the response to intercellular $CO_2$ ($C_i$) at an incident irradiance of 1000 $\mu$mol photons m$^{-2}$ s$^{-1}$. The right-hand column shows the response to irradiance at a fixed $C_i$ of 265.49 $\mu$mol mol$^{-1}$. Both responses were assessed at 25 $^\circ$C. For each set, we used the same 10,000 joint posterior draws that were used to generate the response bands in Figure 3. At each of the 301 points along each curve, the lowest of the three predicted net assimilation rates determined the limiting process for that draw. The solid lines show the percentage of draws limited by Rubisco carboxylation ($A_c$, green), RuBP regeneration ($A_j$, blue) or triose phosphate utilization ($A_p$, orange). The circles labeled “First” indicate the lowest $C_i$ or irradiance at which at least one draw predicted the respective limitation.

Table S1: Posterior-energy MCMC diagnostics for the eight synthetic analyses.

| Set | $n_\Theta$ | Energy IAT/$n_\Theta$ | Energy ESS |
| --- | ---: | ---: | ---: |
| A | 1 | 21.00 | 49 423 |
| B | 2 | 19.50 | 25 760 |
| C | 3 | 22.00 | 15 264 |
| D | 4 | 28.25 | 8 898 |
| E | 5 | 8.40 | 23 819 |
| F | 6 | 13.00 | 12 830 |
| Yin (low N) | 6 | 21.50 | 7 757 |
| P35L4C | 6 | 18.00 | 9 270 |

Energy is the negative log posterior density up to an additive constant. Its integrated autocorrelation time (IAT) is rounded up before division by the number of jointly fitted parameters ($n_\Theta$). The effective sample size (ESS) for mean energy is the retained draw count (1,000,000) divided by the unrounded IAT.

Table S2: Residual summaries for the synthetic paired curves. PhotoBayes predictions use the highest-posterior retained joint draw; PhoTorch predictions use its returned fitted state. Both methods are evaluated on the same observations. These unweighted residual summaries differ from the objectives used for fitting.

| | | All ($n = 77$) | | $A$–$C_i$ ($n = 67$) | | $A$–$I$ ($n = 10$) | |
| --- | --- | --- | --- | --- | --- | --- | --- |
| Row | Method | SSE | RMSE | SSE | RMSE | SSE | RMSE |
| A | MAP | 15.8387 | 0.4535 | 15.7749 | 0.4852 | 0.0638 | 0.0799 |
| A | PhoTorch | 15.9863 | 0.4556 | 15.9234 | 0.4875 | 0.0629 | 0.0793 |
| B | MAP | 16.0439 | 0.4565 | 15.9951 | 0.4886 | 0.0488 | 0.0698 |
| B | PhoTorch | 16.9279 | 0.4689 | 16.8475 | 0.5015 | 0.0803 | 0.0896 |
| C | MAP | 15.7654 | 0.4525 | 15.7199 | 0.4844 | 0.0455 | 0.0674 |
| C | PhoTorch | 21.1662 | 0.5243 | 19.3821 | 0.5379 | 1.7841 | 0.4224 |
| D | MAP | 15.6782 | 0.4512 | 15.6318 | 0.4830 | 0.0464 | 0.0681 |
| D | PhoTorch | 18.4927 | 0.4901 | 18.3865 | 0.5239 | 0.1063 | 0.1031 |
| E | MAP | 15.6605 | 0.4510 | 15.6142 | 0.4828 | 0.0463 | 0.0680 |
| E | PhoTorch | 29.0378 | 0.6141 | 28.8743 | 0.6565 | 0.1635 | 0.1279 |
| F | MAP | 15.7638 | 0.4525 | 15.7171 | 0.4843 | 0.0467 | 0.0684 |
| F | PhoTorch | 20.2376 | 0.5127 | 20.1850 | 0.5489 | 0.0525 | 0.0725 |

Rows A–F correspond to sets A–F in Figure 2. RMSE is in $\mu$mol $CO_2$ $m^{-2}$ $s^{-1}$ and SSE is in those units squared.

Table S3: Parameter recovery in the two additional synthetic wheat scenarios.

| | | | PhotoBayes | | PhoTorch | |
| --- | --- | --- | --- | --- | --- | --- |
| Scenario | Parameter | True value | 95% posterior interval | Included | 95% sampling interval | Included |
| Yin, low N | $V_{c\,\mathrm{max}}$ | 58.5 | [58.011, 58.859] | Yes | [58.328, 59.712] | Yes |
| | $R_d$ | 0.939 | [0.74639, 1.0552] | Yes | [0.84097, 1.2592] | Yes |
| | $\alpha$ | 0.284 | [0.27549, 0.31292] | Yes | [0.28142, 0.3069] | Yes |
| | $\theta$ | 0.78 | [0.082372, 0.82949] | Yes | [0.71361, 0.80033] | Yes |
| | $J_{\mathrm{max}}$ | 204.7 | [189.13, 461.77] | Yes | [192.32, 210.7] | Yes |
| | $T_{p\,\mathrm{max}}$ | 11.1 | [10.833, 29.302] | Yes | [11.213, 11.809] | No |
| P35L4C | $V_{c\,\mathrm{max}}$ | 79.602 | [77.739, 79.283] | No | [78.82, 81.277] | Yes |
| | $R_d$ | 0.69434 | [0.45954, 0.68771] | No | [0.56014, 0.94254] | Yes |
| | $\alpha$ | 0.19143 | [0.18243, 0.19741] | Yes | [0.19743, 0.2259] | No |
| | $\theta$ | 0.95805 | [0.92273, 0.97091] | Yes | [0.72492, 0.90003] | No |
| | $J_{\mathrm{max}}$ | 123.75 | [120.04, 128.66] | Yes | [130.76, 152.86] | No |
| | $T_{p\,\mathrm{max}}$ | 8.4241 | [8.2871, 29.378] | Yes | [8.3204, 8.6087] | Yes |

For each scenario, interval endpoints are the 2.5th and 97.5th percentiles of 1,000,000 posterior draws (PhotoBayes) or of parameter estimates from 250 Monte Carlo fits (PhoTorch). “Yes” in the “Included” column means the unrounded interval contains the generating value.

Rates are in $\mu$mol $m^{-2}$ $s^{-1}$ ($CO_2$ for $V_{c\,\mathrm{max}}$ and $R_d$, electrons for $J_{\mathrm{max}}$, and triose phosphate for $T_{p\,\mathrm{max}}$). $\alpha$ is in mol electrons per mol photons and $\theta$ is dimensionless.

Table S4: Residual fit for the 36 empirical plants. Unweighted SSE and RMSE at the PhotoBayes joint sample MAP and the PhoTorch state obtained from the same dataset as PhotoBayes, at the original measured conditions. PhoTorch enforces $R_d \geq 0$ during optimization.

| Plant | Method | Response | $n$ | SSE | RMSE |
| --- | --- | --- | --- | --- | --- |
| **Genotype: BORLAUG100 F2014** | | | | | |
| P9L12E | PhotoBayes MAP | all | 77 | 373.23 | 2.2016 |
| P9L12E | PhotoBayes MAP | A-Ci | 67 | 368.93 | 2.3466 |
| P9L12E | PhotoBayes MAP | A-I | 10 | 4.3014 | 0.65585 |
| P9L12E | PhoTorch | all | 77 | 149.29 | 1.3924 |
| P9L12E | PhoTorch | A-Ci | 67 | 60.039 | 0.94663 |
| P9L12E | PhoTorch | A-I | 10 | 89.247 | 2.9874 |
| P23L12D | PhotoBayes MAP | all | 77 | 193.53 | 1.5853 |
| P23L12D | PhotoBayes MAP | A-Ci | 67 | 178.24 | 1.631 |
| P23L12D | PhotoBayes MAP | A-I | 10 | 15.286 | 1.2364 |
| P23L12D | PhoTorch | all | 77 | 135.67 | 1.3274 |
| P23L12D | PhoTorch | A-Ci | 67 | 89.81 | 1.1578 |
| P23L12D | PhoTorch | A-I | 10 | 45.856 | 2.1414 |
| P34L12C | PhotoBayes MAP | all | 77 | 209.77 | 1.6505 |
| P34L12C | PhotoBayes MAP | A-Ci | 67 | 202.32 | 1.7377 |
| P34L12C | PhotoBayes MAP | A-I | 10 | 7.4505 | 0.86316 |
| P34L12C | PhoTorch | all | 77 | 68.048 | 0.94007 |
| P34L12C | PhoTorch | A-Ci | 67 | 56.246 | 0.91624 |
| P34L12C | PhoTorch | A-I | 10 | 11.802 | 1.0864 |
| **Genotype: 1447/PASTOR//KRICHAUFF** | | | | | |
| P6L2E | PhotoBayes MAP | all | 76 | 113.82 | 1.2238 |
| P6L2E | PhotoBayes MAP | A-Ci | 67 | 109.29 | 1.2772 |
| P6L2E | PhotoBayes MAP | A-I | 9 | 4.5303 | 0.70949 |
| P6L2E | PhoTorch | all | 76 | 102.37 | 1.1606 |
| P6L2E | PhoTorch | A-Ci | 67 | 96.171 | 1.1981 |
| P6L2E | PhoTorch | A-I | 9 | 6.2029 | 0.83019 |
| P20L2B | PhotoBayes MAP | all | 76 | 80.8 | 1.0311 |
| P20L2B | PhotoBayes MAP | A-Ci | 67 | 58.175 | 0.93181 |
| P20L2B | PhotoBayes MAP | A-I | 9 | 22.625 | 1.5855 |
| P20L2B | PhoTorch | all | 76 | 58.805 | 0.87963 |
| P20L2B | PhoTorch | A-Ci | 67 | 31.587 | 0.68662 |
| P20L2B | PhoTorch | A-I | 9 | 27.218 | 1.739 |
| P31L2A | PhotoBayes MAP | all | 77 | 135.65 | 1.3273 |
| P31L2A | PhotoBayes MAP | A-Ci | 67 | 123.35 | 1.3568 |
| P31L2A | PhotoBayes MAP | A-I | 10 | 12.3 | 1.109 |
| P31L2A | PhoTorch | all | 77 | 120.72 | 1.2521 |
| P31L2A | PhoTorch | A-Ci | 67 | 100.28 | 1.2234 |
| P31L2A | PhoTorch | A-I | 10 | 20.431 | 1.4294 |
| **Genotype: BACANORA T 88** | | | | | |
| P5L11B | PhotoBayes MAP | all | 77 | 352.25 | 2.1389 |
| P5L11B | PhotoBayes MAP | A-Ci | 67 | 340.07 | 2.2529 |
| P5L11B | PhotoBayes MAP | A-I | 10 | 12.186 | 1.1039 |
| P5L11B | PhoTorch | all | 77 | 231.89 | 1.7354 |
| P5L11B | PhoTorch | A-Ci | 67 | 87.004 | 1.1395 |
| P5L11B | PhoTorch | A-I | 10 | 144.89 | 3.8065 |
| P19L11C | PhotoBayes MAP | all | 77 | 266.93 | 1.8619 |
| P19L11C | PhotoBayes MAP | A-Ci | 67 | 257.35 | 1.9598 |
| P19L11C | PhotoBayes MAP | A-I | 10 | 9.588 | 0.97919 |
| P19L11C | PhoTorch | all | 77 | 82.578 | 1.0356 |
| P19L11C | PhoTorch | A-Ci | 67 | 70.485 | 1.0257 |
| P19L11C | PhoTorch | A-I | 10 | 12.093 | 1.0997 |
| P30L11E | PhotoBayes MAP | all | 76 | 87.227 | 1.0713 |
| P30L11E | PhotoBayes MAP | A-Ci | 67 | 80.8 | 1.0982 |
| P30L11E | PhotoBayes MAP | A-I | 9 | 6.4268 | 0.84504 |
| P30L11E | PhoTorch | all | 76 | 68.094 | 0.94656 |
| P30L11E | PhoTorch | A-Ci | 67 | 54.457 | 0.90155 |
| P30L11E | PhoTorch | A-I | 9 | 13.637 | 1.2309 |
| **Genotype: BAJ #1** | | | | | |
| P2L3D | PhotoBayes MAP | all | 77 | 110.79 | 1.1995 |
| P2L3D | PhotoBayes MAP | A-Ci | 67 | 105.3 | 1.2537 |
| P2L3D | PhotoBayes MAP | A-I | 10 | 5.4927 | 0.74113 |
| P2L3D | PhoTorch | all | 77 | 100.81 | 1.1442 |
| P2L3D | PhoTorch | A-Ci | 67 | 93.243 | 1.1797 |
| P2L3D | PhoTorch | A-I | 10 | 7.5643 | 0.86973 |
| P16L3E | PhotoBayes MAP | all | 76 | 90.504 | 1.0913 |

Continued on next page

Table S4 continued

| Plant | Method | Response | $n$ | SSE | RMSE |
|---|---|---|---|---|---|
| P16L3E | PhotoBayes MAP | A-Ci | 67 | 84.801 | 1.125 |
| P16L3E | PhotoBayes MAP | A-I | 9 | 5.7027 | 0.79601 |
| P16L3E | PhoTorch | all | 76 | 80.764 | 1.0309 |
| P16L3E | PhoTorch | A-Ci | 67 | 67.115 | 1.0009 |
| P16L3E | PhoTorch | A-I | 9 | 13.649 | 1.2315 |
| P27L3A | PhotoBayes MAP | all | 77 | 111.5 | 1.2034 |
| P27L3A | PhotoBayes MAP | A-Ci | 67 | 107.2 | 1.2649 |
| P27L3A | PhotoBayes MAP | A-I | 10 | 4.3046 | 0.65609 |
| P27L3A | PhoTorch | all | 77 | 98.119 | 1.1288 |
| P27L3A | PhoTorch | A-Ci | 67 | 92.173 | 1.1729 |
| P27L3A | PhoTorch | A-I | 10 | 5.9455 | 0.77107 |
| **Genotype: BAV92/SERI** | | | | | |
| P11L7C | PhotoBayes MAP | all | 77 | 215.1 | 1.6714 |
| P11L7C | PhotoBayes MAP | A-Ci | 67 | 201.63 | 1.7348 |
| P11L7C | PhotoBayes MAP | A-I | 10 | 13.464 | 1.1603 |
| P11L7C | PhoTorch | all | 77 | 97.844 | 1.1273 |
| P11L7C | PhoTorch | A-Ci | 67 | 79.692 | 1.0906 |
| P11L7C | PhoTorch | A-I | 10 | 18.152 | 1.3473 |
| P21L7A | PhotoBayes MAP | all | 77 | 86.156 | 1.0578 |
| P21L7A | PhotoBayes MAP | A-Ci | 67 | 80.509 | 1.0962 |
| P21L7A | PhotoBayes MAP | A-I | 10 | 5.6466 | 0.75144 |
| P21L7A | PhoTorch | all | 77 | 56.307 | 0.85513 |
| P21L7A | PhoTorch | A-Ci | 67 | 37.336 | 0.74649 |
| P21L7A | PhoTorch | A-I | 10 | 18.971 | 1.3774 |
| P36L7D | PhotoBayes MAP | all | 76 | 76.199 | 1.0013 |
| P36L7D | PhotoBayes MAP | A-Ci | 67 | 65.003 | 0.98498 |
| P36L7D | PhotoBayes MAP | A-I | 9 | 11.196 | 1.1154 |
| P36L7D | PhoTorch | all | 76 | 51.059 | 0.81965 |
| P36L7D | PhoTorch | A-Ci | 67 | 33.924 | 0.71157 |
| P36L7D | PhoTorch | A-I | 9 | 17.136 | 1.3798 |
| **Genotype: BAVIACORA M 92** | | | | | |
| P4L9B | PhotoBayes MAP | all | 77 | 142.57 | 1.3607 |
| P4L9B | PhotoBayes MAP | A-Ci | 67 | 135.82 | 1.4238 |
| P4L9B | PhotoBayes MAP | A-I | 10 | 6.7569 | 0.822 |
| P4L9B | PhoTorch | all | 77 | 129.16 | 1.2952 |
| P4L9B | PhoTorch | A-Ci | 67 | 108.87 | 1.2747 |
| P4L9B | PhoTorch | A-I | 10 | 20.294 | 1.4246 |
| P14L9A | PhotoBayes MAP | all | 77 | 210.6 | 1.6538 |
| P14L9A | PhotoBayes MAP | A-Ci | 67 | 206.89 | 1.7572 |
| P14L9A | PhotoBayes MAP | A-I | 10 | 3.7122 | 0.60928 |
| P14L9A | PhoTorch | all | 77 | 112.94 | 1.2111 |
| P14L9A | PhoTorch | A-Ci | 67 | 49.849 | 0.86256 |
| P14L9A | PhoTorch | A-I | 10 | 63.088 | 2.5117 |
| P25L9D | PhotoBayes MAP | all | 76 | 189.3 | 1.5782 |
| P25L9D | PhotoBayes MAP | A-Ci | 67 | 183.04 | 1.6529 |
| P25L9D | PhotoBayes MAP | A-I | 9 | 6.263 | 0.8342 |
| P25L9D | PhoTorch | all | 76 | 105.93 | 1.1806 |
| P25L9D | PhoTorch | A-Ci | 67 | 49.72 | 0.86145 |
| P25L9D | PhoTorch | A-I | 9 | 56.205 | 2.499 |
| **Genotype: BECARD** | | | | | |
| P3L5B | PhotoBayes MAP | all | 77 | 535.02 | 2.636 |
| P3L5B | PhotoBayes MAP | A-Ci | 67 | 533.27 | 2.8212 |
| P3L5B | PhotoBayes MAP | A-I | 10 | 1.7522 | 0.41859 |
| P3L5B | PhoTorch | all | 77 | 291.53 | 1.9458 |
| P3L5B | PhoTorch | A-Ci | 67 | 222.47 | 1.8222 |
| P3L5B | PhoTorch | A-I | 10 | 69.056 | 2.6279 |
| P13L5D | PhotoBayes MAP | all | 77 | 160.78 | 1.445 |
| P13L5D | PhotoBayes MAP | A-Ci | 67 | 153.27 | 1.5125 |
| P13L5D | PhotoBayes MAP | A-I | 10 | 7.5129 | 0.86677 |
| P13L5D | PhoTorch | all | 77 | 86.816 | 1.0618 |
| P13L5D | PhoTorch | A-Ci | 67 | 60.231 | 0.94814 |
| P13L5D | PhoTorch | A-I | 10 | 26.585 | 1.6305 |
| P28L5C | PhotoBayes MAP | all | 77 | 170.04 | 1.486 |
| P28L5C | PhotoBayes MAP | A-Ci | 67 | 155.96 | 1.5257 |
| P28L5C | PhotoBayes MAP | A-I | 10 | 14.078 | 1.1865 |
| P28L5C | PhoTorch | all | 77 | 135.87 | 1.3284 |
| P28L5C | PhoTorch | A-Ci | 67 | 98.19 | 1.2106 |
| P28L5C | PhoTorch | A-I | 10 | 37.68 | 1.9411 |
| **Genotype: HE1/2*CNO79//BAV92** | | | | | |
| P10L4E | PhotoBayes MAP | all | 77 | 122.74 | 1.2625 |

Continued on next page

Table S4 continued

| Plant | Method | Response | $n$ | SSE | RMSE |
|---|---|---|---|---|---|
| P10L4E | PhotoBayes MAP | A-Ci | 67 | 116.07 | 1.3162 |
| P10L4E | PhotoBayes MAP | A-I | 10 | 6.6619 | 0.8162 |
| P10L4E | PhoTorch | all | 77 | 82.895 | 1.0376 |
| P10L4E | PhoTorch | A-Ci | 67 | 68.535 | 1.0114 |
| P10L4E | PhoTorch | A-I | 10 | 14.36 | 1.1983 |
| P24L4A | PhotoBayes MAP | all | 77 | 137.62 | 1.3369 |
| P24L4A | PhotoBayes MAP | A-Ci | 67 | 118.71 | 1.3311 |
| P24L4A | PhotoBayes MAP | A-I | 10 | 18.903 | 1.3749 |
| P24L4A | PhoTorch | all | 77 | 75.059 | 0.98732 |
| P24L4A | PhoTorch | A-Ci | 67 | 52.555 | 0.88567 |
| P24L4A | PhoTorch | A-I | 10 | 22.504 | 1.5001 |
| P35L4C | PhotoBayes MAP | all | 77 | 82.986 | 1.0381 |
| P35L4C | PhotoBayes MAP | A-Ci | 67 | 73.068 | 1.0443 |
| P35L4C | PhotoBayes MAP | A-I | 10 | 9.9187 | 0.99593 |
| P35L4C | PhoTorch | all | 77 | 69.078 | 0.94716 |
| P35L4C | PhoTorch | A-Ci | 67 | 55.184 | 0.90755 |
| P35L4C | PhoTorch | A-I | 10 | 13.894 | 1.1787 |
| **Genotype: SERI M 82** | | | | | |
| P1L10A | PhotoBayes MAP | all | 76 | 133.73 | 1.3265 |
| P1L10A | PhotoBayes MAP | A-Ci | 67 | 127.82 | 1.3812 |
| P1L10A | PhotoBayes MAP | A-I | 9 | 5.9101 | 0.81036 |
| P1L10A | PhoTorch | all | 76 | 111.73 | 1.2125 |
| P1L10A | PhoTorch | A-Ci | 67 | 94.518 | 1.1877 |
| P1L10A | PhoTorch | A-I | 9 | 17.211 | 1.3829 |
| P15L10C | PhotoBayes MAP | all | 76 | 176.44 | 1.5237 |
| P15L10C | PhotoBayes MAP | A-Ci | 67 | 158.21 | 1.5367 |
| P15L10C | PhotoBayes MAP | A-I | 9 | 18.224 | 1.423 |
| P15L10C | PhoTorch | all | 76 | 134.7 | 1.3313 |
| P15L10C | PhoTorch | A-Ci | 67 | 92.743 | 1.1765 |
| P15L10C | PhoTorch | A-I | 9 | 41.952 | 2.159 |
| P26L10E | PhotoBayes MAP | all | 77 | 146.76 | 1.3806 |
| P26L10E | PhotoBayes MAP | A-Ci | 67 | 134.93 | 1.4191 |
| P26L10E | PhotoBayes MAP | A-I | 10 | 11.83 | 1.0876 |
| P26L10E | PhoTorch | all | 77 | 109.78 | 1.194 |
| P26L10E | PhoTorch | A-Ci | 67 | 72.994 | 1.0438 |
| P26L10E | PhoTorch | A-I | 10 | 36.786 | 1.918 |
| **Genotype: SERI/BAV92** | | | | | |
| P12L6C | PhotoBayes MAP | all | 76 | 119.55 | 1.2542 |
| P12L6C | PhotoBayes MAP | A-Ci | 67 | 104.05 | 1.2462 |
| P12L6C | PhotoBayes MAP | A-I | 9 | 15.496 | 1.3122 |
| P12L6C | PhoTorch | all | 76 | 105.34 | 1.1773 |
| P12L6C | PhoTorch | A-Ci | 67 | 77.491 | 1.0754 |
| P12L6C | PhoTorch | A-I | 9 | 27.853 | 1.7592 |
| P22L6D | PhotoBayes MAP | all | 77 | 58.549 | 0.872 |
| P22L6D | PhotoBayes MAP | A-Ci | 67 | 49.461 | 0.8592 |
| P22L6D | PhotoBayes MAP | A-I | 10 | 9.088 | 0.95331 |
| P22L6D | PhoTorch | all | 77 | 53.917 | 0.83679 |
| P22L6D | PhoTorch | A-Ci | 67 | 43.606 | 0.80674 |
| P22L6D | PhoTorch | A-I | 10 | 10.311 | 1.0154 |
| P33L6B | PhotoBayes MAP | all | 77 | 598.51 | 2.788 |
| P33L6B | PhotoBayes MAP | A-Ci | 67 | 592.55 | 2.9739 |
| P33L6B | PhotoBayes MAP | A-I | 10 | 5.9568 | 0.7718 |
| P33L6B | PhoTorch | all | 77 | 163.48 | 1.4571 |
| P33L6B | PhoTorch | A-Ci | 67 | 58.177 | 0.93184 |
| P33L6B | PhoTorch | A-I | 10 | 105.31 | 3.2451 |
| **Genotype: SUPER 152** | | | | | |
| P8L1D | PhotoBayes MAP | all | 77 | 110.13 | 1.1959 |
| P8L1D | PhotoBayes MAP | A-Ci | 67 | 106.67 | 1.2618 |
| P8L1D | PhotoBayes MAP | A-I | 10 | 3.4535 | 0.58767 |
| P8L1D | PhoTorch | all | 77 | 64.883 | 0.91795 |
| P8L1D | PhoTorch | A-Ci | 67 | 53.46 | 0.89326 |
| P8L1D | PhoTorch | A-I | 10 | 11.423 | 1.0688 |
| P18L1B | PhotoBayes MAP | all | 77 | 116.28 | 1.2289 |
| P18L1B | PhotoBayes MAP | A-Ci | 67 | 102.31 | 1.2357 |
| P18L1B | PhotoBayes MAP | A-I | 10 | 13.97 | 1.182 |
| P18L1B | PhoTorch | all | 77 | 91.42 | 1.0896 |
| P18L1B | PhoTorch | A-Ci | 67 | 71.977 | 1.0365 |
| P18L1B | PhoTorch | A-I | 10 | 19.443 | 1.3944 |
| P29L1C | PhotoBayes MAP | all | 77 | 241.33 | 1.7703 |
| P29L1C | PhotoBayes MAP | A-Ci | 67 | 237.79 | 1.8839 |

Continued on next page

Table S4 continued

| Plant | Method | Response | $n$ | SSE | RMSE |
|---|---|---|---|---|---|
| P29L1C | PhotoBayes MAP | A-I | 10 | 3.5362 | 0.59466 |
| P29L1C | PhoTorch | all | 77 | 128.58 | 1.2922 |
| P29L1C | PhoTorch | A-Ci | 67 | 59.645 | 0.94352 |
| P29L1C | PhoTorch | A-I | 10 | 68.937 | 2.6256 |
| **Genotype: WBLL1*2/4/BABAX/LR42//BABAX/3/BABAX/LR42//BABAX** | | | | | |
| P7L8B | PhotoBayes MAP | all | 77 | 236.98 | 1.7543 |
| P7L8B | PhotoBayes MAP | A-Ci | 67 | 218.54 | 1.806 |
| P7L8B | PhotoBayes MAP | A-I | 10 | 18.443 | 1.3581 |
| P7L8B | PhoTorch | all | 77 | 178.08 | 1.5208 |
| P7L8B | PhoTorch | A-Ci | 67 | 126.91 | 1.3763 |
| P7L8B | PhoTorch | A-I | 10 | 51.178 | 2.2623 |
| P17L8A | PhotoBayes MAP | all | 77 | 162.29 | 1.4518 |
| P17L8A | PhotoBayes MAP | A-Ci | 67 | 156.34 | 1.5276 |
| P17L8A | PhotoBayes MAP | A-I | 10 | 5.9514 | 0.77145 |
| P17L8A | PhoTorch | all | 77 | 109.26 | 1.1912 |
| P17L8A | PhoTorch | A-Ci | 67 | 76.311 | 1.0672 |
| P17L8A | PhoTorch | A-I | 10 | 32.953 | 1.8153 |
| P32L8E | PhotoBayes MAP | all | 77 | 163.64 | 1.4578 |
| P32L8E | PhotoBayes MAP | A-Ci | 67 | 142.64 | 1.4591 |
| P32L8E | PhotoBayes MAP | A-I | 10 | 20.991 | 1.4488 |
| P32L8E | PhoTorch | all | 77 | 144.27 | 1.3688 |
| P32L8E | PhoTorch | A-Ci | 67 | 108.72 | 1.2738 |
| P32L8E | PhoTorch | A-I | 10 | 35.552 | 1.8855 |

Rows labeled “all” combine both response curves. RMSE is in $\mu$mol $CO_2$ $m^{-2}$ $s^{-1}$ and SSE is in those units squared.

Table S5: Parameter estimates for the 36 empirical plants. PhotoBayes 95% posterior intervals span each parameter's 2.5th to 97.5th percentiles from all one million retained draws per plant. PhoTorch enforces $R_d \geq 0$ during optimization. Empirical parameter truth is unknown. A dagger marks a PhoTorch estimate outside the corresponding PhotoBayes prior; estimates are reported directly from saved states.

| Plant | Parameter | MAP | Median | PhotoBayes 95% posterior interval | PhoTorch |
| --- | --- | --- | --- | --- | --- |
| **Genotype: BORLAUG100 F2014** | | | | | |
| P9L12E | $V_{c\,\max}$ | 116.23 | 116.48 | [115.23, 118.03] | 81.531 |
| P9L12E | $R_d$ | 1.7477 | 1.7598 | [1.6247, 1.9005] | 0 |
| P9L12E | $\alpha$ | 0.24617 | 0.24633 | [0.23411, 0.25822] | 0.1736 |
| P9L12E | $\theta$ | 0.22375 | 0.2209 | [0.016088, 0.48704] | 0.90039 |
| P9L12E | $J_{\max}$ | 289.9 | 289.52 | [247.85, 323.08] | 209.13 |
| P9L12E | $T_{p\,\max}$ | 18.036 | 20.593 | [11.491, 29.466] | 11.134 |
| P23L12D | $V_{c\,\max}$ | 71.716 | 71.696 | [70.938, 72.516] | 78.615 |
| P23L12D | $R_d$ | 0.40488 | 0.39123 | [0.3063, 0.50127] | 0 |
| P23L12D | $\alpha$ | 0.10912 | 0.10898 | [0.10801, 0.11396] | 0.11688 |
| P23L12D | $\theta$ | 0.99944 | 0.99718 | [0.96381, 0.99992] | 0.90046 |
| P23L12D | $J_{\max}$ | 499.19 | 392.81 | [183.91, 495.68] | 260.15 |
| P23L12D | $T_{p\,\max}$ | 8.7623 | 18.812 | [8.7309, 29.452] | 8.6262 |
| P34L12C | $V_{c\,\max}$ | 172.03 | 180.84 | [161.48, 199.09] | 86.111 |
| P34L12C | $R_d$ | 1.7895 | 1.7962 | [1.6632, 1.9242] | 0 |
| P34L12C | $\alpha$ | 0.25308 | 0.25372 | [0.24405, 0.26387] | 0.1793 |
| P34L12C | $\theta$ | 0.82728 | 0.82593 | [0.79419, 0.85295] | 0.69094 |
| P34L12C | $J_{\max}$ | 151.97 | 152.04 | [149.46, 154.86] | 213.99 |
| P34L12C | $T_{p\,\max}$ | 20.902 | 19.836 | [10.384, 29.534] | 9.6396 |
| **Genotype: 1447/PASTOR//KRICHAUFF** | | | | | |
| P6L2E | $V_{c\,\max}$ | 81.06 | 81.153 | [80.047, 82.436] | 79.152 |
| P6L2E | $R_d$ | 0.37334 | 0.38812 | [0.23392, 0.55448] | 0 |
| P6L2E | $\alpha$ | 0.13272 | 0.13434 | [0.12724, 0.14554] | 0.13399 |
| P6L2E | $\theta$ | 0.9387 | 0.89996 | [0.57247, 0.96735] | 0.87104 |
| P6L2E | $J_{\max}$ | 165.29 | 188.19 | [149.16, 345.23] | 201.22 |
| P6L2E | $T_{p\,\max}$ | 9.6189 | 19.738 | [9.6074, 29.472] | 9.1337 |
| P20L2B | $V_{c\,\max}$ | 91.627 | 91.565 | [90.23, 92.914] | 85.202 |
| P20L2B | $R_d$ | 0.98206 | 0.96844 | [0.79992, 1.1563] | 0 |
| P20L2B | $\alpha$ | 0.16089 | 0.16009 | [0.15112, 0.17067] | 0.1291 |
| P20L2B | $\theta$ | 0.0066149 | 0.065738 | [0.002172, 0.2892] | 0.90234 |
| P20L2B | $J_{\max}$ | 488.67 | 468.06 | [393.83, 498.45] | 251.97 |
| P20L2B | $T_{p\,\max}$ | 9.4992 | 18.37 | [9.4664, 29.343] | 9.1953 |
| P31L2A | $V_{c\,\max}$ | 72.577 | 72.58 | [71.674, 73.604] | 73.97 |
| P31L2A | $R_d$ | 0.36312 | 0.37375 | [0.284, 0.49472] | 0 |
| P31L2A | $\alpha$ | 0.1047 | 0.10533 | [0.104, 0.11342] | 0.1151 |
| P31L2A | $\theta$ | 0.99988 | 0.98495 | [0.85324, 0.99963] | 0.9011 |
| P31L2A | $J_{\max}$ | 196.19 | 393.24 | [181.91, 495.53] | 214.44 |
| P31L2A | $T_{p\,\max}$ | 8.555 | 19.327 | [8.9215, 29.483] | 8.4265 |
| **Genotype: BACANORA T 88** | | | | | |
| P5L11B | $V_{c\,\max}$ | 116.78 | 116.92 | [115.69, 117.9] | 81.117 |
| P5L11B | $R_d$ | 2.044 | 2.0474 | [1.9014, 2.1836] | 1.1359 |
| P5L11B | $\alpha$ | 0.32786 | 0.32943 | [0.30833, 0.34755] | 0.24814 |
| P5L11B | $\theta$ | 0.19561 | 0.17239 | [0.01498, 0.35877] | 0.60466 |
| P5L11B | $J_{\max}$ | 212.22 | 214.02 | [203.01, 223.22] | 199.85 |
| P5L11B | $T_{p\,\max}$ | 16.331 | 21.122 | [10.938, 29.46] | 10.267 |
| P19L11C | $V_{c\,\max}$ | 195.06 | 190.33 | [179.95, 199.54] | 91.022 |
| P19L11C | $R_d$ | 1.6703 | 1.6667 | [1.5444, 1.7917] | 0 |
| P19L11C | $\alpha$ | 0.24147 | 0.24156 | [0.23427, 0.24955] | 0.18895 |
| P19L11C | $\theta$ | 0.90728 | 0.90666 | [0.88761, 0.92187] | 0.76112 |
| P19L11C | $J_{\max}$ | 155.12 | 155.2 | [153.03, 157.56] | 217.45 |
| P19L11C | $T_{p\,\max}$ | 29.209 | 20.441 | [11.105, 29.535] | 10.446 |
| P30L11E | $V_{c\,\max}$ | 91.277 | 91.173 | [90.074, 92.387] | 82.625 |
| P30L11E | $R_d$ | 0.78339 | 0.77408 | [0.63014, 0.96822] | 0 |
| P30L11E | $\alpha$ | 0.142 | 0.14202 | [0.13459, 0.15671] | 0.13797 |
| P30L11E | $\theta$ | 0.61993 | 0.67213 | [0.48588, 0.84344] | 0.90161 |
| P30L11E | $J_{\max}$ | 499.91 | 453.82 | [318.28, 498.27] | 244.33 |
| P30L11E | $T_{p\,\max}$ | 18.42 | 20.004 | [10.454, 29.461] | 9.8885 |
| **Genotype: BAJ #1** | | | | | |
| P2L3D | $V_{c\,\max}$ | 104.82 | 104.81 | [103.96, 105.87] | 104.94 |
| P2L3D | $R_d$ | 0.074919 | 0.081208 | [0.0059949, 0.21135] | 0 |
| P2L3D | $\alpha$ | 0.21633 | 0.21628 | [0.20912, 0.22487] | 0.19064 |
| P2L3D | $\theta$ | 0.1797 | 0.22339 | [0.094997, 0.39739] | 0.88294 |

Continued on next page

Table S5 continued

| Plant | Parameter | MAP | Median | PhotoBayes 95% posterior interval | PhoTorch |
|---|---|---|---|---|---|
| P2L3D | $J_{\max}$ | 499.78 | 485.21 | [423.65, 499.42] | 254.54 |
| P2L3D | $T_{p\max}$ | 18.75 | 21.223 | [12.758, 29.561] | 12.392 |
| P16L3E | $V_{c\max}$ | 95.026 | 95.421 | [94.54, 96.589] | 101.09 |
| P16L3E | $R_d$ | 0.01064 | 0.06224 | [0.0039219, 0.22659] | 0 |
| P16L3E | $\alpha$ | 0.17631 | 0.18045 | [0.17282, 0.19454] | 0.17125 |
| P16L3E | $\theta$ | 0.61814 | 0.5397 | [0.19846, 0.73503] | 0.75688 |
| P16L3E | $J_{\max}$ | 239.11 | 252.21 | [205.14, 327.63] | 209.86 |
| P16L3E | $T_{p\max}$ | 9.5964 | 9.6452 | [9.5141, 28.532] | 9.5803 |
| P27L3A | $V_{c\max}$ | 94.981 | 94.725 | [93.652, 95.781] | 92.584 |
| P27L3A | $R_d$ | 0.47838 | 0.44863 | [0.32321, 0.58695] | 0 |
| P27L3A | $\alpha$ | 0.19732 | 0.1967 | [0.18768, 0.20914] | 0.17705 |
| P27L3A | $\theta$ | 0.76126 | 0.74145 | [0.54943, 0.83846] | 0.80367 |
| P27L3A | $J_{\max}$ | 197.54 | 202.95 | [181.89, 239.89] | 202.78 |
| P27L3A | $T_{p\max}$ | 10.35 | 20.513 | [10.684, 29.523] | 10.182 |
| **Genotype: BAV92/SERI** | | | | | |
| P11L7C | $V_{c\max}$ | 186.79 | 191.32 | [182.09, 199.53] | 90.007 |
| P11L7C | $R_d$ | 1.8408 | 1.8424 | [1.7223, 1.9605] | 0 |
| P11L7C | $\alpha$ | 0.20087 | 0.20119 | [0.19544, 0.20691] | 0.15038 |
| P11L7C | $\theta$ | 0.94965 | 0.94896 | [0.93884, 0.95809] | 0.8938 |
| P11L7C | $J_{\max}$ | 148.88 | 148.98 | [147.15, 150.85] | 205.42 |
| P11L7C | $T_{p\max}$ | 15.938 | 20.328 | [10.803, 29.55] | 10.103 |
| P21L7A | $V_{c\max}$ | 94.545 | 94.34 | [93.424, 95.28] | 81.962 |
| P21L7A | $R_d$ | 1.1131 | 1.098 | [0.97784, 1.2249] | 0 |
| P21L7A | $\alpha$ | 0.21948 | 0.21946 | [0.21093, 0.22864] | 0.18367 |
| P21L7A | $\theta$ | 0.82605 | 0.82123 | [0.74313, 0.87306] | 0.80507 |
| P21L7A | $J_{\max}$ | 176.08 | 176.39 | [166.62, 189.6] | 198.45 |
| P21L7A | $T_{p\max}$ | 10.299 | 19.995 | [10.578, 29.505] | 10.023 |
| P36L7D | $V_{c\max}$ | 191.94 | 174.42 | [149.5, 198.72] | 79.311 |
| P36L7D | $R_d$ | 2.01 | 2.0187 | [1.865, 2.1697] | 0 |
| P36L7D | $\alpha$ | 0.20026 | 0.201 | [0.19363, 0.20885] | 0.14107 |
| P36L7D | $\theta$ | 0.91878 | 0.91729 | [0.897, 0.93394] | 0.83796 |
| P36L7D | $J_{\max}$ | 129.82 | 129.92 | [127.79, 132.24] | 165.06 |
| P36L7D | $T_{p\max}$ | 8.4475 | 8.4504 | [8.3488, 15.554] | 7.8402 |
| **Genotype: BAVIACORA M 92** | | | | | |
| P4L9B | $V_{c\max}$ | 101.46 | 101.59 | [100.89, 102.4] | 108.42 |
| P4L9B | $R_d$ | 8.5881e-05 | 0.017154 | [0.00058239, 0.10125] | 0 |
| P4L9B | $\alpha$ | 0.22319 | 0.22321 | [0.21699, 0.23016] | 0.20149 |
| P4L9B | $\theta$ | 0.0078045 | 0.060163 | [0.0023783, 0.26161] | 0.72468 |
| P4L9B | $J_{\max}$ | 392.09 | 376.88 | [330.82, 401.29] | 245.02 |
| P4L9B | $T_{p\max}$ | 11.097 | 11.123 | [11.002, 26.68] | 11.091 |
| P14L9A | $V_{c\max}$ | 102.08 | 102.11 | [101.06, 103.16] | 73.456 |
| P14L9A | $R_d$ | 1.6842 | 1.6937 | [1.5602, 1.8304] | 0.1298 |
| P14L9A | $\alpha$ | 0.26789 | 0.27017 | [0.25735, 0.28629] | 0.20089 |
| P14L9A | $\theta$ | 0.7112 | 0.69505 | [0.57931, 0.77376] | 0.71421 |
| P14L9A | $J_{\max}$ | 162.23 | 163.63 | [155.92, 173.81] | 190.18 |
| P14L9A | $T_{p\max}$ | 28.856 | 19.658 | [10.062, 29.385] | 9.3786 |
| P25L9D | $V_{c\max}$ | 106.52 | 106.6 | [104.98, 108.23] | 83.506 |
| P25L9D | $R_d$ | 1.387 | 1.4129 | [1.2495, 1.6646] | 0 |
| P25L9D | $\alpha$ | 0.14808 | 0.1505 | [0.14282, 0.17213] | 0.15113 |
| P25L9D | $\theta$ | 0.94949 | 0.84322 | [0.63425, 0.97318] | 0.90088 |
| P25L9D | $J_{\max}$ | 240.19 | 398.97 | [213.16, 495.53] | 273.19 |
| P25L9D | $T_{p\max}$ | 17.169 | 20.478 | [11.255, 29.494] | 10.654 |
| **Genotype: BECARD** | | | | | |
| P3L5B | $V_{c\max}$ | 113.48 | 113.47 | [112.43, 114.54] | 84.7 |
| P3L5B | $R_d$ | 0.64079 | 0.64501 | [0.51681, 0.77213] | 0 |
| P3L5B | $\alpha$ | 0.24333 | 0.24523 | [0.23399, 0.25898] | 0.19669 |
| P3L5B | $\theta$ | 0.61627 | 0.58499 | [0.39245, 0.7112] | 0.85364 |
| P3L5B | $J_{\max}$ | 205.76 | 209.49 | [192.23, 233.72] | 200.48 |
| P3L5B | $T_{p\max}$ | 25.991 | 20.152 | [11.022, 29.461] | 11.343 |
| P13L5D | $V_{c\max}$ | 86.337 | 86.348 | [85.446, 87.267] | 72.137 |
| P13L5D | $R_d$ | 0.83011 | 0.83422 | [0.70876, 0.97057] | 0 |
| P13L5D | $\alpha$ | 0.24935 | 0.25118 | [0.23906, 0.26837] | 0.20924 |
| P13L5D | $\theta$ | 0.57454 | 0.54107 | [0.32175, 0.66205] | 0.69194 |
| P13L5D | $J_{\max}$ | 182.98 | 186.4 | [173.95, 207.75] | 189.05 |
| P13L5D | $T_{p\max}$ | 16.408 | 19.576 | [10.129, 29.458] | 9.7453 |
| P28L5C | $V_{c\max}$ | 85.926 | 85.967 | [85.083, 87.069] | 94.583 |
| P28L5C | $R_d$ | 0.11904 | 0.12367 | [0.032128, 0.30227] | 0 |
| P28L5C | $\alpha$ | 0.12328 | 0.12408 | [0.12161, 0.13715] | 0.13485 |
| P28L5C | $\theta$ | 0.99976 | 0.98631 | [0.8268, 0.99954] | 0.89825 |

Continued on next page

Table S5 continued

| Plant | Parameter | MAP | Median | PhotoBayes 95% posterior interval | PhoTorch |
|---|---|---|---|---|---|
| P28L5C | $J_{\max}$ | 410.81 | 408.63 | [210.72, 496.25] | 271.09 |
| P28L5C | $T_{p\max}$ | 9.5228 | 9.5338 | [9.4386, 24.715] | 9.4715 |
| **Genotype: HE1/2*CNO79//BAV92** | | | | | |
| P10L4E | $V_{c\max}$ | 189.74 | 187.06 | [173.93, 199.4] | 93.996 |
| P10L4E | $R_d$ | 1.7179 | 1.7191 | [1.5897, 1.8508] | 0 |
| P10L4E | $\alpha$ | 0.24242 | 0.24294 | [0.23415, 0.25253] | 0.17628 |
| P10L4E | $\theta$ | 0.82169 | 0.81917 | [0.78767, 0.84753] | 0.74149 |
| P10L4E | $J_{\max}$ | 158.67 | 158.87 | [155.89, 161.97] | 203.97 |
| P10L4E | $T_{p\max}$ | 25.274 | 20.013 | [10.592, 29.58] | 9.7042 |
| P24L4A | $V_{c\max}$ | 178.19 | 80.584 | [79.563, 191.81] | 79.676 |
| P24L4A | $R_d$ | 1.556 | 0.79196 | [0.64786, 1.7349] | 0 |
| P24L4A | $\alpha$ | 0.17813 | 0.1564 | [0.14894, 0.19234] | 0.12964 |
| P24L4A | $\theta$ | 0.94368 | 0.79201 | [0.59362, 0.94347] | 0.81847 |
| P24L4A | $J_{\max}$ | 123.78 | 171.76 | [123.78, 215.73] | 200.78 |
| P24L4A | $T_{p\max}$ | 22.544 | 8.4582 | [8.3428, 27.312] | 8.1775 |
| P35L4C | $V_{c\max}$ | 79.602 | 79.62 | [78.708, 80.483] | 78.355 |
| P35L4C | $R_d$ | 0.69434 | 0.69778 | [0.58046, 0.81837] | 0 |
| P35L4C | $\alpha$ | 0.19143 | 0.19165 | [0.18465, 0.19949] | 0.18162 |
| P35L4C | $\theta$ | 0.95805 | 0.95538 | [0.92328, 0.97827] | 0.74326 |
| P35L4C | $J_{\max}$ | 123.75 | 124.06 | [120.48, 128.65] | 156.23 |
| P35L4C | $T_{p\max}$ | 8.4241 | 8.4337 | [8.3291, 22.571] | 8.1826 |
| **Genotype: SERI M 82** | | | | | |
| P1L10A | $V_{c\max}$ | 109.55 | 109.61 | [108.59, 110.66] | 97.302 |
| P1L10A | $R_d$ | 0.90875 | 0.9127 | [0.78708, 1.0409] | 0 |
| P1L10A | $\alpha$ | 0.20195 | 0.20221 | [0.19702, 0.208] | 0.18627 |
| P1L10A | $\theta$ | 0.95751 | 0.95649 | [0.93845, 0.96923] | 0.88996 |
| P1L10A | $J_{\max}$ | 158.87 | 159.15 | [155.35, 164.08] | 183.2 |
| P1L10A | $T_{p\max}$ | 18.043 | 20.119 | [11.183, 29.483] | 10.615 |
| P15L10C | $V_{c\max}$ | 83.04 | 83.052 | [82.072, 84.252] | 86.711 |
| P15L10C | $R_d$ | 0.71244 | 0.71065 | [0.60166, 0.92599] | 0 |
| P15L10C | $\alpha$ | 0.11346 | 0.11344 | [0.11201, 0.12448] | 0.12081 |
| P15L10C | $\theta$ | 0.99971 | 0.99701 | [0.85727, 0.99989] | 0.90115 |
| P15L10C | $J_{\max}$ | 447.13 | 395.41 | [192.77, 495.1] | 266.41 |
| P15L10C | $T_{p\max}$ | 9.0552 | 9.1171 | [8.9812, 28.501] | 8.8386 |
| P26L10E | $V_{c\max}$ | 91.277 | 91.487 | [90.635, 92.379] | 90.202 |
| P26L10E | $R_d$ | 1.115 | 1.1259 | [1.0369, 1.2259] | 0 |
| P26L10E | $\alpha$ | 0.13858 | 0.1386 | [0.13761, 0.14082] | 0.14646 |
| P26L10E | $\theta$ | 0.99993 | 0.99842 | [0.97956, 0.99996] | 0.90226 |
| P26L10E | $J_{\max}$ | 266.63 | 404.82 | [210.06, 495.77] | 310.54 |
| P26L10E | $T_{p\max}$ | 11 | 20.211 | [11.166, 29.501] | 10.655 |
| **Genotype: SERI/BAV92** | | | | | |
| P12L6C | $V_{c\max}$ | 187.25 | 192.05 | [183.71, 199.63] | 109.49 |
| P12L6C | $R_d$ | 0.67015 | 0.67674 | [0.54642, 0.81838] | 0 |
| P12L6C | $\alpha$ | 0.14982 | 0.15014 | [0.1457, 0.15586] | 0.14283 |
| P12L6C | $\theta$ | 0.99433 | 0.99402 | [0.98875, 0.99743] | 0.89757 |
| P12L6C | $J_{\max}$ | 142.66 | 142.76 | [140.71, 145.17] | 246.45 |
| P12L6C | $T_{p\max}$ | 10.794 | 20.363 | [10.843, 29.529] | 10.288 |
| P22L6D | $V_{c\max}$ | 79.248 | 79.349 | [78.437, 80.372] | 79.48 |
| P22L6D | $R_d$ | 0.19688 | 0.2164 | [0.076689, 0.36068] | 0 |
| P22L6D | $\alpha$ | 0.20762 | 0.21107 | [0.1986, 0.22685] | 0.1997 |
| P22L6D | $\theta$ | 0.77009 | 0.70187 | [0.38276, 0.85316] | 0.70868 |
| P22L6D | $J_{\max}$ | 182.05 | 192.36 | [166.16, 241.51] | 199.38 |
| P22L6D | $T_{p\max}$ | 9.7893 | 15.022 | [9.7219, 29.253] | 9.7433 |
| P33L6B | $V_{c\max}$ | 94.327 | 94.291 | [93.159, 95.21] | 62.298 |
| P33L6B | $R_d$ | 1.7275 | 1.7357 | [1.6211, 1.8476] | 0 |
| P33L6B | $\alpha$ | 0.16174 | 0.1628 | [0.158, 0.16776] | 0.13988 |
| P33L6B | $\theta$ | 0.99256 | 0.99083 | [0.98319, 0.99561] | 0.90119 |
| P33L6B | $J_{\max}$ | 127.6 | 128.22 | [126.38, 130.78] | 232.73 |
| P33L6B | $T_{p\max}$ | 24.765 | 19.334 | [9.8244, 29.445] | 9.9384 |
| **Genotype: SUPER 152** | | | | | |
| P8L1D | $V_{c\max}$ | 170.48 | 175.06 | [152.98, 198.67] | 82.125 |
| P8L1D | $R_d$ | 1.4683 | 1.478 | [1.3487, 1.6196] | 0 |
| P8L1D | $\alpha$ | 0.21301 | 0.21381 | [0.20582, 0.22473] | 0.16301 |
| P8L1D | $\theta$ | 0.81704 | 0.8139 | [0.77105, 0.84424] | 0.74003 |
| P8L1D | $J_{\max}$ | 147.55 | 147.8 | [144.84, 151.32] | 185.3 |
| P8L1D | $T_{p\max}$ | 17.089 | 19.556 | [9.7369, 29.433] | 9.056 |
| P18L1B | $V_{c\max}$ | 93.533 | 93.49 | [92.571, 94.444] | 85.608 |
| P18L1B | $R_d$ | 0.84745 | 0.84038 | [0.71526, 0.96625] | 0 |
| P18L1B | $\alpha$ | 0.20868 | 0.20705 | [0.19825, 0.21585] | 0.15886 |

Continued on next page

Table S5 continued

| Plant | Parameter | MAP | Median | PhotoBayes 95% posterior interval | PhoTorch |
|---|---|---|---|---|---|
| P18L1B | $\theta$ | 0.0037076 | 0.085907 | [0.0038764, 0.32468] | 0.86184 |
| P18L1B | $J_{\max}$ | 391.44 | 372.77 | [320.97, 407.61] | 233.94 |
| P18L1B | $T_{p\,\max}$ | 18.234 | 20.697 | [11.133, 29.577] | 10.437 |
| P29L1C | $V_{c\,\max}$ | 109.44 | 109.49 | [108.36, 110.77] | 75.635 |
| P29L1C | $R_d$ | 2.2462 | 2.2502 | [2.1175, 2.387] | 0 |
| P29L1C | $\alpha$ | 0.2794 | 0.28021 | [0.26692, 0.29441] | 0.18179 |
| P29L1C | $\theta$ | 0.6767 | 0.67068 | [0.55915, 0.74895] | 0.82071 |
| P29L1C | $J_{\max}$ | 176.52 | 177.06 | [168.93, 187.56] | 192.93 |
| P29L1C | $T_{p\,\max}$ | 20.051 | 20.432 | [10.762, 29.48] | 10.066 |
| **Genotype: WBLL1*2/4/BABAX/LR42//BABAX/3/BABAX/LR42//BABAX** | | | | | |
| P7L8B | $V_{c\,\max}$ | 84.347 | 84.362 | [83.573, 85.241] | 92.204 |
| P7L8B | $R_d$ | 0.34679 | 0.33495 | [0.25222, 0.44143] | 0 |
| P7L8B | $\alpha$ | 0.12217 | 0.12224 | [0.12128, 0.12624] | 0.13494 |
| P7L8B | $\theta$ | 0.99993 | 0.99723 | [0.96108, 0.99991] | 0.89593 |
| P7L8B | $J_{\max}$ | 376.44 | 402.68 | [202.82, 495.75] | 272.15 |
| P7L8B | $T_{p\,\max}$ | 10.026 | 19.839 | [10.224, 29.478] | 9.9189 |
| P17L8A | $V_{c\,\max}$ | 104.32 | 104.52 | [103.48, 105.63] | 86.235 |
| P17L8A | $R_d$ | 1.2849 | 1.3043 | [1.185, 1.4285] | 0 |
| P17L8A | $\alpha$ | 0.24079 | 0.24187 | [0.23378, 0.2517] | 0.19614 |
| P17L8A | $\theta$ | 0.83812 | 0.83479 | [0.77745, 0.87608] | 0.83953 |
| P17L8A | $J_{\max}$ | 172.86 | 173.17 | [166.24, 181.81] | 188 |
| P17L8A | $T_{p\,\max}$ | 26.984 | 20.315 | [11.045, 29.522] | 10.352 |
| P32L8E | $V_{c\,\max}$ | 84.821 | 85.033 | [84.347, 85.744] | 90.873 |
| P32L8E | $R_d$ | 0.0014801 | 0.019836 | [0.00081101, 0.11953] | 0 |
| P32L8E | $\alpha$ | 0.12337 | 0.12467 | [0.12311, 0.13257] | 0.13732 |
| P32L8E | $\theta$ | 0.99997 | 0.97823 | [0.87446, 0.99937] | 0.90231 |
| P32L8E | $J_{\max}$ | 421.37 | 425.98 | [234.78, 497.04] | 269.94 |
| P32L8E | $T_{p\,\max}$ | 10.113 | 20.039 | [10.269, 29.476] | 10.128 |

Units follow Table S3. Capacities refer to 25 $^\circ$C. Each plant's posterior intervals come from one chain and are conditional on the model, priors, and calibrated observation-error variances.

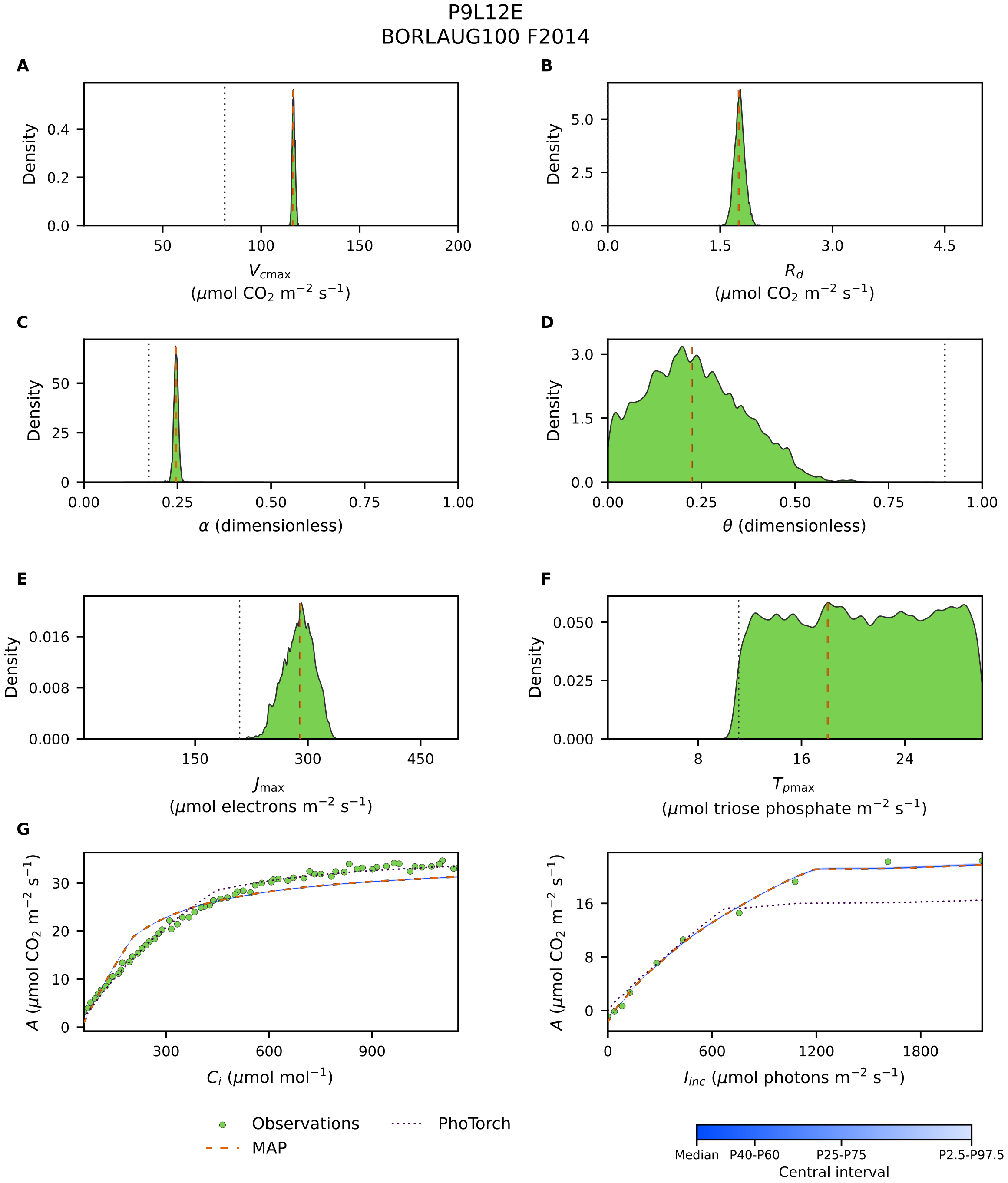


Figure S6: **Joint estimation of six photosynthetic parameters for wheat cultivar BORLAUG100 F2014, plant `P9L12E`, using PhotoBayes and PhoTorch.** Both methods use the same RACiR $CO_2$-response and light-response observations. The joint maximum a posteriori (MAP) estimate is the retained PhotoBayes parameter vector with the highest posterior density. **A:** Marginal posterior probability density function (PDF) of $V_{c\,\mathrm{max}}$. **B:** Marginal posterior PDF of $R_d$. **C:** Marginal posterior PDF of $\alpha$. **D:** Marginal posterior PDF of $\theta$. **E:** Marginal posterior PDF of $J_{\mathrm{max}}$. **F:** Marginal posterior PDF of $T_{p\,\mathrm{max}}$. For all marginal PDFs (panels A to F), the green density shows the PhotoBayes posterior, the orange dashed vertical line marks the corresponding parameter coordinate of the joint MAP estimate, and the dark gray dotted vertical line marks the PhoTorch estimate. **G:** Fitted $CO_2$ response (left) and light response (right). Green circles represent the experimental observations, orange dashed curves show predictions from the joint MAP estimate, and violet dotted curves show the PhoTorch fits. Blue shading shows pointwise posterior response intervals calculated from 10,000 joint posterior draws, with darker shading indicating narrower central intervals and outer boundaries enclosing the central 95% (P2.5–P97.5). PhoTorch is represented by a single fitted curve without an uncertainty band.

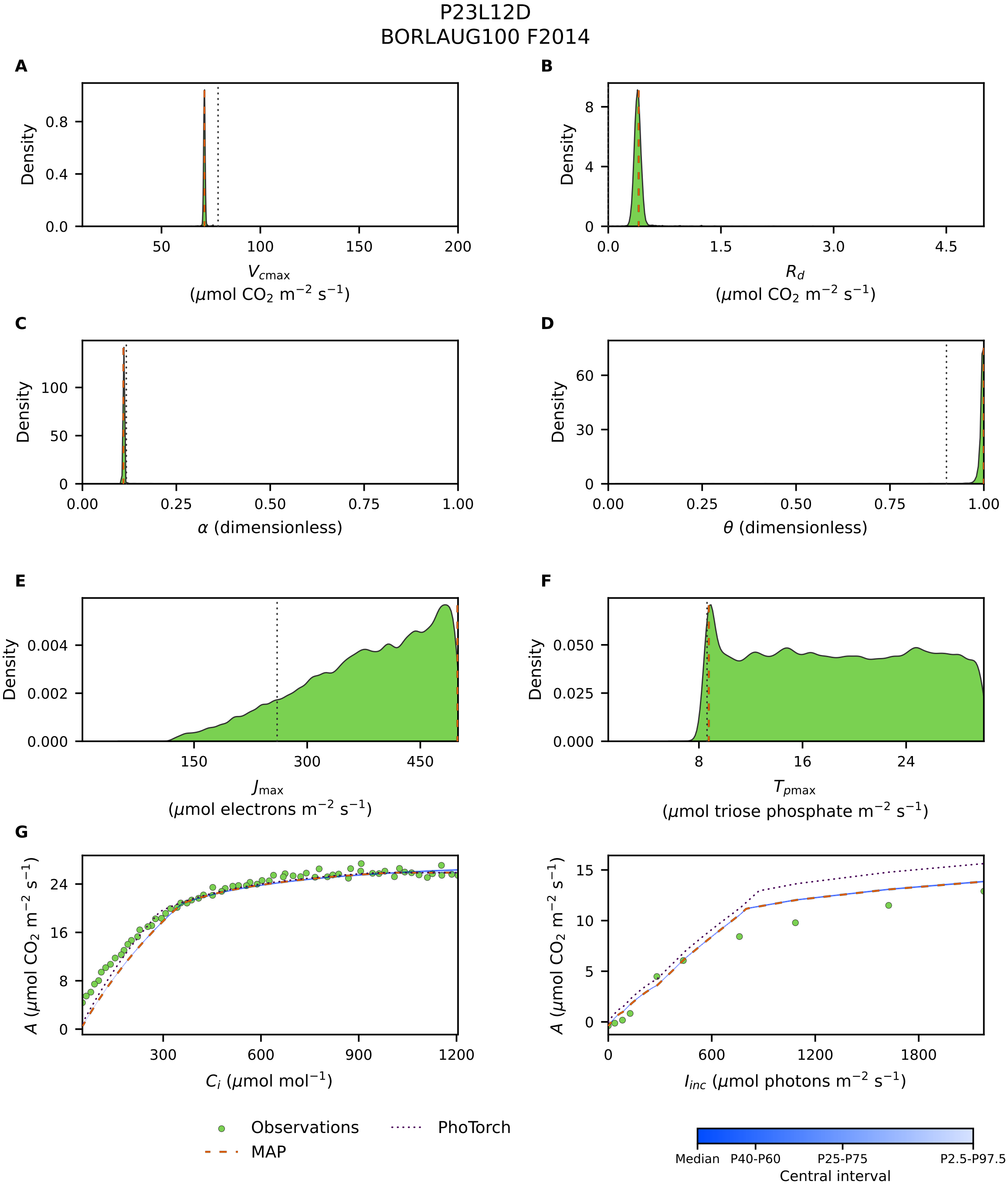


Figure S7: **Joint estimation of six photosynthetic parameters for wheat cultivar BORLAUG100 F2014, plant `P23L12D`, using PhotoBayes and PhoTorch.** Both methods use the same RACiR $CO_2$-response and light-response observations. The joint maximum a posteriori (MAP) estimate is the retained PhotoBayes parameter vector with the highest posterior density. **A:** Marginal posterior probability density function (PDF) of $V_{c\,\max}$. **B:** Marginal posterior PDF of $R_d$. **C:** Marginal posterior PDF of $\alpha$. **D:** Marginal posterior PDF of $\theta$. **E:** Marginal posterior PDF of $J_{\max}$. **F:** Marginal posterior PDF of $T_{p\,\max}$. For all marginal PDFs (panels A to F), the green density shows the PhotoBayes posterior, the orange dashed vertical line marks the corresponding parameter coordinate of the joint MAP estimate, and the dark gray dotted vertical line marks the PhoTorch estimate. **G:** Fitted $CO_2$ response (left) and light response (right). Green circles represent the experimental observations, orange dashed curves show predictions from the joint MAP estimate, and violet dotted curves show the PhoTorch fits. Blue shading shows pointwise posterior response intervals calculated from 10,000 joint posterior draws, with darker shading indicating narrower central intervals and outer boundaries enclosing the central 95% (P2.5–P97.5). PhoTorch is represented by a single fitted curve without an uncertainty band.

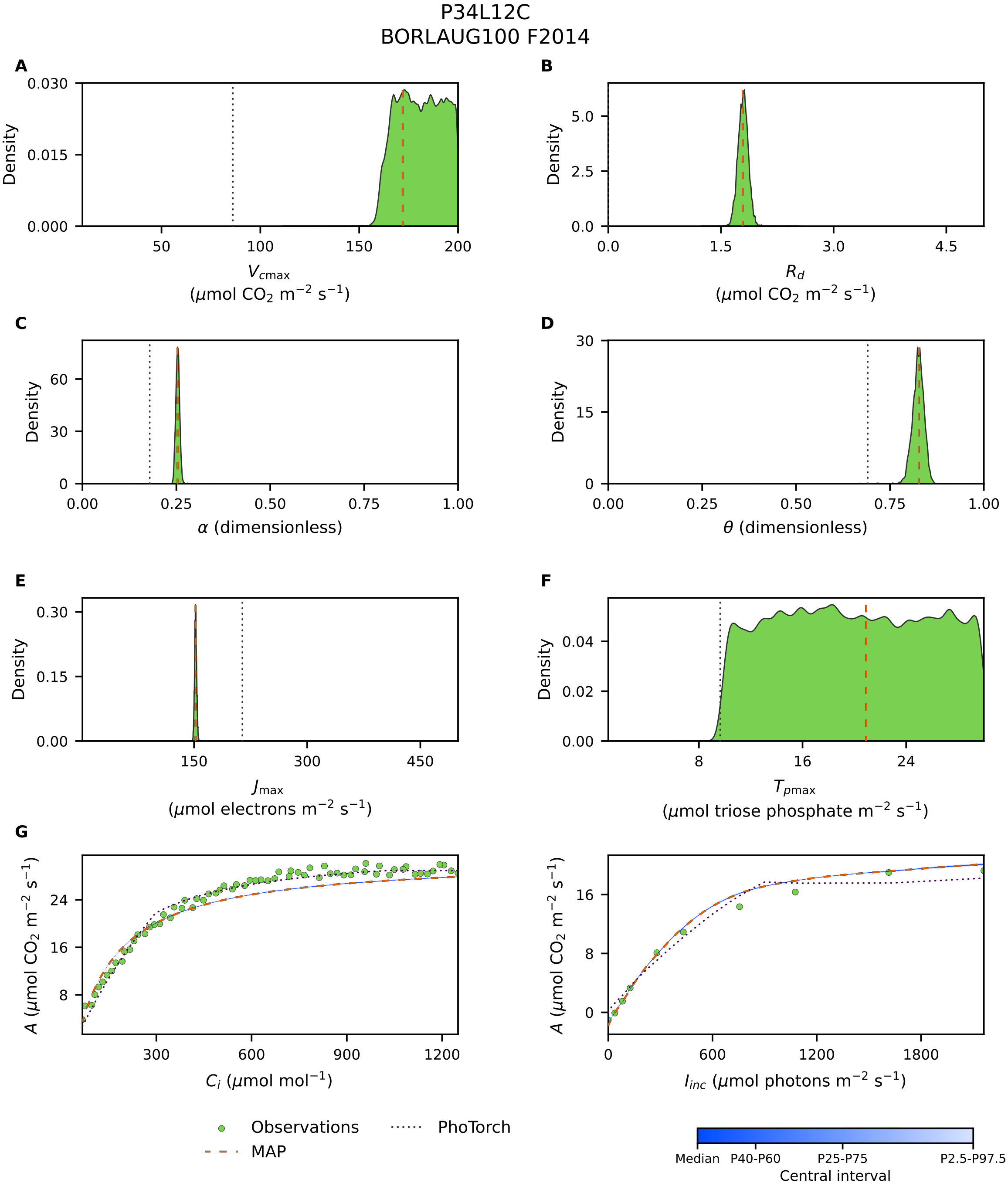


Figure S8: **Joint estimation of six photosynthetic parameters for wheat cultivar BORLAUG100 F2014, plant `P34L12C`, using PhotoBayes and PhoTorch.** Both methods use the same RACiR $CO_2$-response and light-response observations. The joint maximum a posteriori (MAP) estimate is the retained PhotoBayes parameter vector with the highest posterior density. **A:** Marginal posterior probability density function (PDF) of $V_{c\,\mathrm{max}}$. **B:** Marginal posterior PDF of $R_d$. **C:** Marginal posterior PDF of $\alpha$. **D:** Marginal posterior PDF of $\theta$. **E:** Marginal posterior PDF of $J_{\mathrm{max}}$. **F:** Marginal posterior PDF of $T_{p\,\mathrm{max}}$. For all marginal PDFs (panels A to F), the green density shows the PhotoBayes posterior, the orange dashed vertical line marks the corresponding parameter coordinate of the joint MAP estimate, and the dark gray dotted vertical line marks the PhoTorch estimate. **G:** Fitted $CO_2$ response (left) and light response (right). Green circles represent the experimental observations, orange dashed curves show predictions from the joint MAP estimate, and violet dotted curves show the PhoTorch fits. Blue shading shows pointwise posterior response intervals calculated from 10,000 joint posterior draws, with darker shading indicating narrower central intervals and outer boundaries enclosing the central 95% (P2.5–P97.5). PhoTorch is represented by a single fitted curve without an uncertainty band.The observation in darkness has an intercellular $CO_2$ concentration ($C_i$) of approximately 1648.4 $\mu$mol $mol^{-1}$.

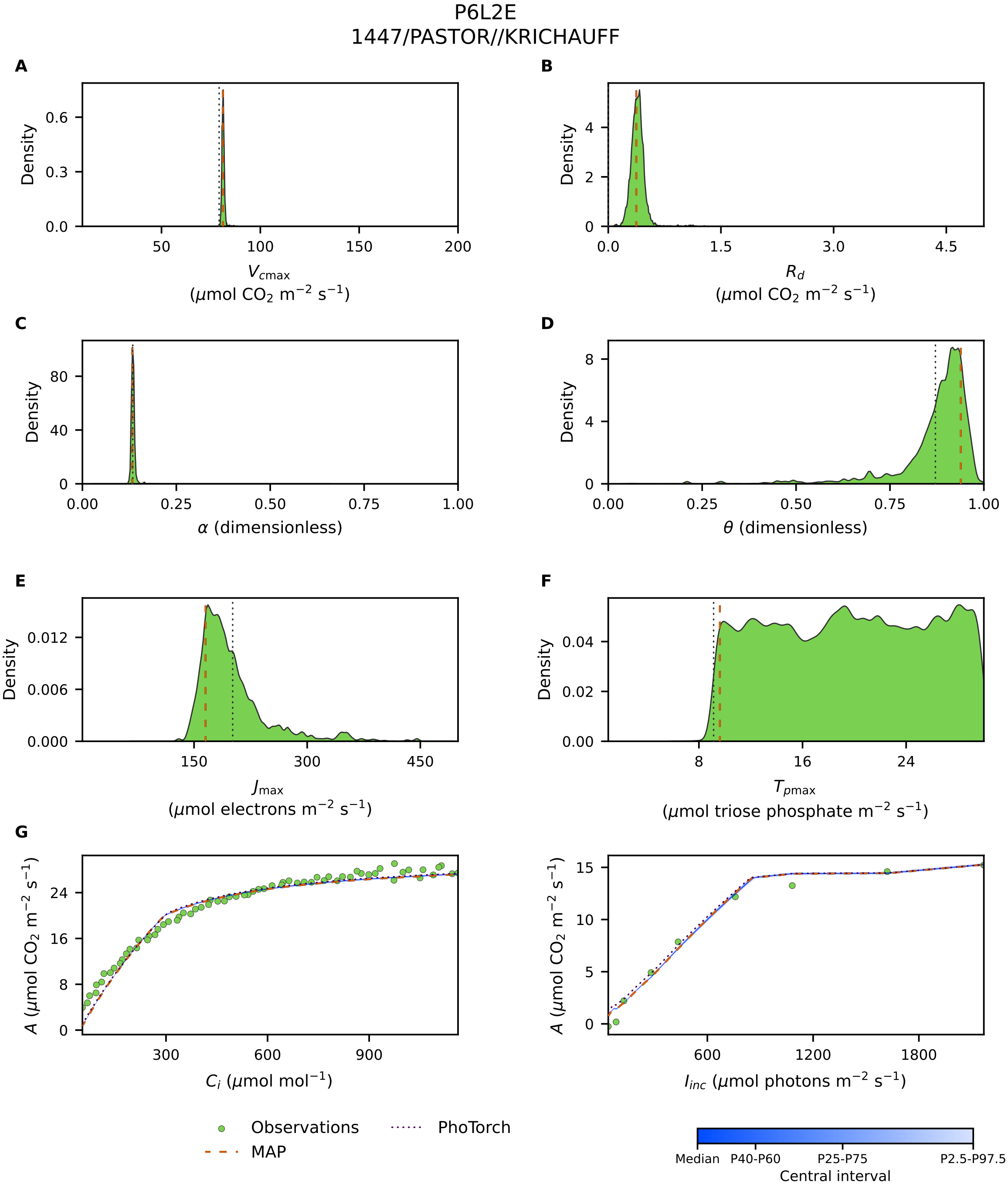


Figure S9: **Joint estimation of six photosynthetic parameters for wheat cultivar 1447/PASTOR//KRICHAUFF, plant `P6L2E`, using PhotoBayes and PhoTorch.** Both methods use the same RACiR $CO_2$-response and light-response observations. The joint maximum a posteriori (MAP) estimate is the retained PhotoBayes parameter vector with the highest posterior density. **A:** Marginal posterior probability density function (PDF) of $V_{c\,\mathrm{max}}$. **B:** Marginal posterior PDF of $R_d$. **C:** Marginal posterior PDF of $\alpha$. **D:** Marginal posterior PDF of $\theta$. **E:** Marginal posterior PDF of $J_{\mathrm{max}}$. **F:** Marginal posterior PDF of $T_{p\,\mathrm{max}}$. For all marginal PDFs (panels A to F), the green density shows the PhotoBayes posterior, the orange dashed vertical line marks the corresponding parameter coordinate of the joint MAP estimate, and the dark gray dotted vertical line marks the PhoTorch estimate. **G:** Fitted $CO_2$ response (left) and light response (right). Green circles represent the experimental observations, orange dashed curves show predictions from the joint MAP estimate, and violet dotted curves show the PhoTorch fits. Blue shading shows pointwise posterior response intervals calculated from 10,000 joint posterior draws, with darker shading indicating narrower central intervals and outer boundaries enclosing the central 95% (P2.5–P97.5). PhoTorch is represented by a single fitted curve without an uncertainty band.

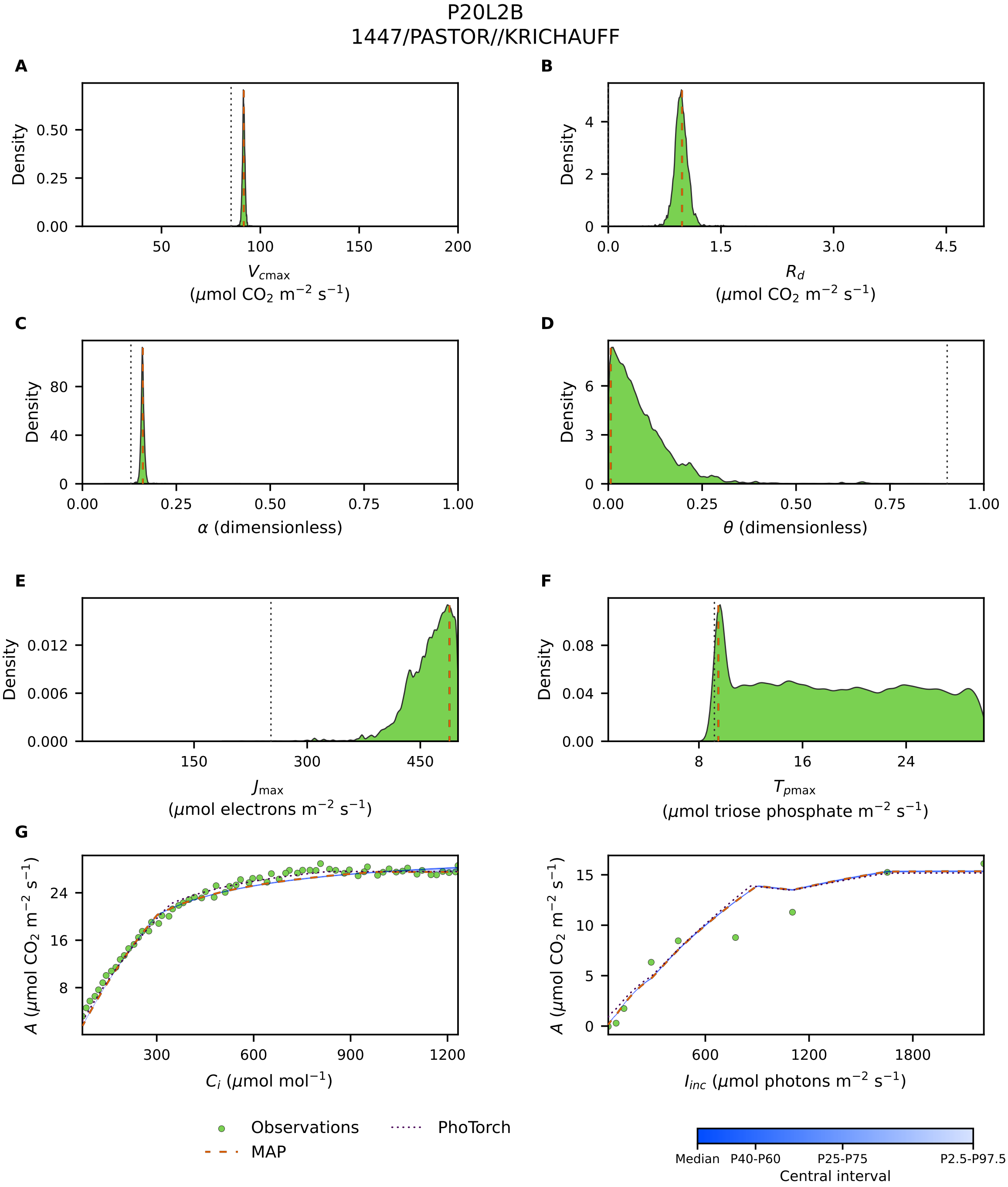


Figure S10: **Joint estimation of six photosynthetic parameters for wheat cultivar 1447/PASTOR//KRICHAUFF, plant `P20L2B`, using PhotoBayes and PhoTorch.** Both methods use the same RACiR $CO_2$-response and light-response observations. The joint maximum a posteriori (MAP) estimate is the retained PhotoBayes parameter vector with the highest posterior density. **A:** Marginal posterior probability density function (PDF) of $V_{c\,\mathrm{max}}$. **B:** Marginal posterior PDF of $R_d$. **C:** Marginal posterior PDF of $\alpha$. **D:** Marginal posterior PDF of $\theta$. **E:** Marginal posterior PDF of $J_{\mathrm{max}}$. **F:** Marginal posterior PDF of $T_{p\,\mathrm{max}}$. For all marginal PDFs (panels A to F), the green density shows the PhotoBayes posterior, the orange dashed vertical line marks the corresponding parameter coordinate of the joint MAP estimate, and the dark gray dotted vertical line marks the PhoTorch estimate. **G:** Fitted $CO_2$ response (left) and light response (right). Green circles represent the experimental observations, orange dashed curves show predictions from the joint MAP estimate, and violet dotted curves show the PhoTorch fits. Blue shading shows pointwise posterior response intervals calculated from 10,000 joint posterior draws, with darker shading indicating narrower central intervals and outer boundaries enclosing the central 95% (P2.5–P97.5). PhoTorch is represented by a single fitted curve without an uncertainty band.

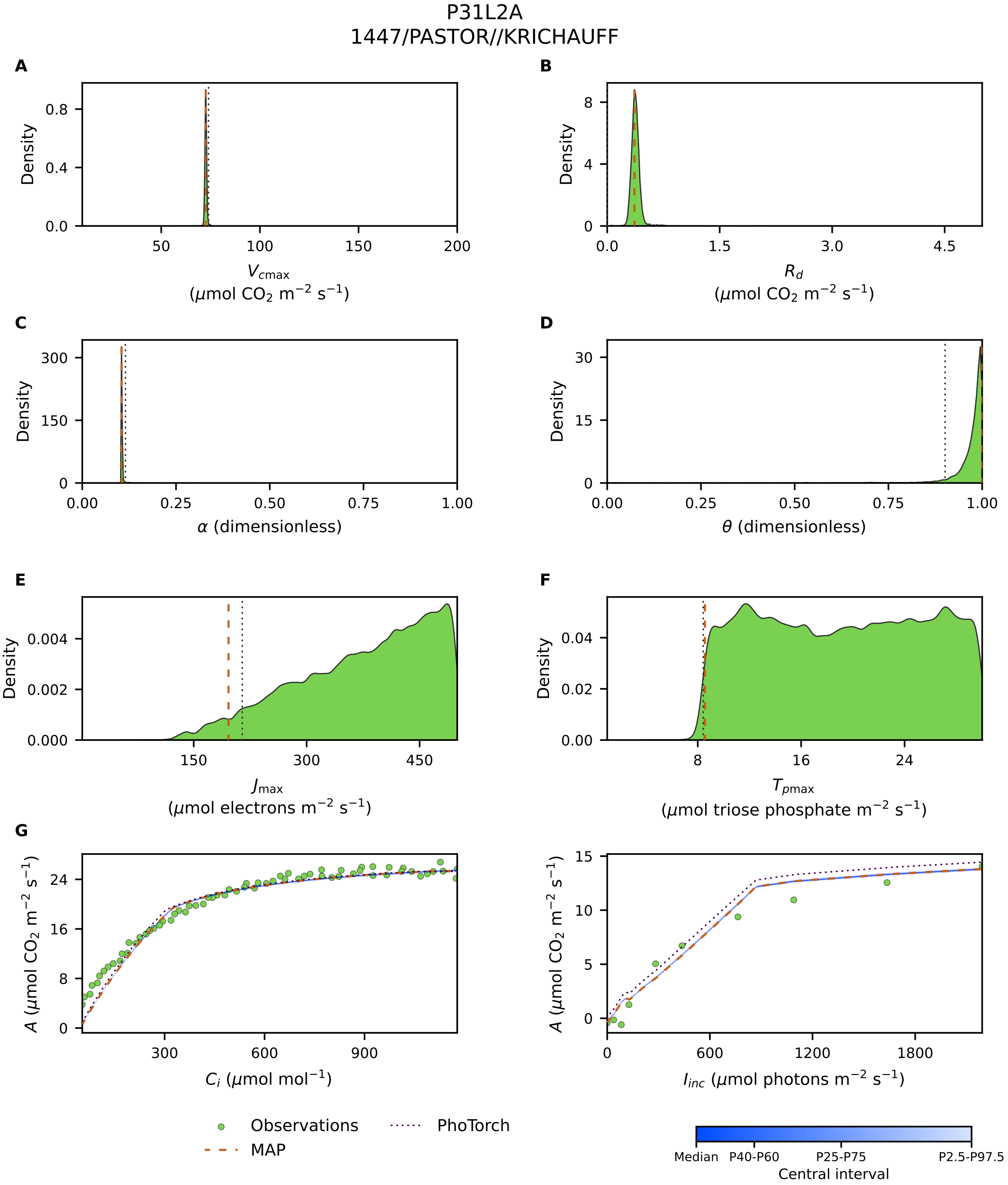


Figure S11: **Joint estimation of six photosynthetic parameters for wheat cultivar 1447/PASTOR//KRICHAUFF, plant `P31L2A`, using PhotoBayes and PhoTorch.** Both methods use the same RACiR $CO_2$-response and light-response observations. The joint maximum a posteriori (MAP) estimate is the retained PhotoBayes parameter vector with the highest posterior density. **A:** Marginal posterior probability density function (PDF) of $V_{c\,\mathrm{max}}$. **B:** Marginal posterior PDF of $R_d$. **C:** Marginal posterior PDF of $\alpha$. **D:** Marginal posterior PDF of $\theta$. **E:** Marginal posterior PDF of $J_{\mathrm{max}}$. **F:** Marginal posterior PDF of $T_{p\,\mathrm{max}}$. For all marginal PDFs (panels A to F), the green density shows the PhotoBayes posterior, the orange dashed vertical line marks the corresponding parameter coordinate of the joint MAP estimate, and the dark gray dotted vertical line marks the PhoTorch estimate. **G:** Fitted $CO_2$ response (left) and light response (right). Green circles represent the experimental observations, orange dashed curves show predictions from the joint MAP estimate, and violet dotted curves show the PhoTorch fits. Blue shading shows pointwise posterior response intervals calculated from 10,000 joint posterior draws, with darker shading indicating narrower central intervals and outer boundaries enclosing the central 95% (P2.5–P97.5). PhoTorch is represented by a single fitted curve without an uncertainty band.

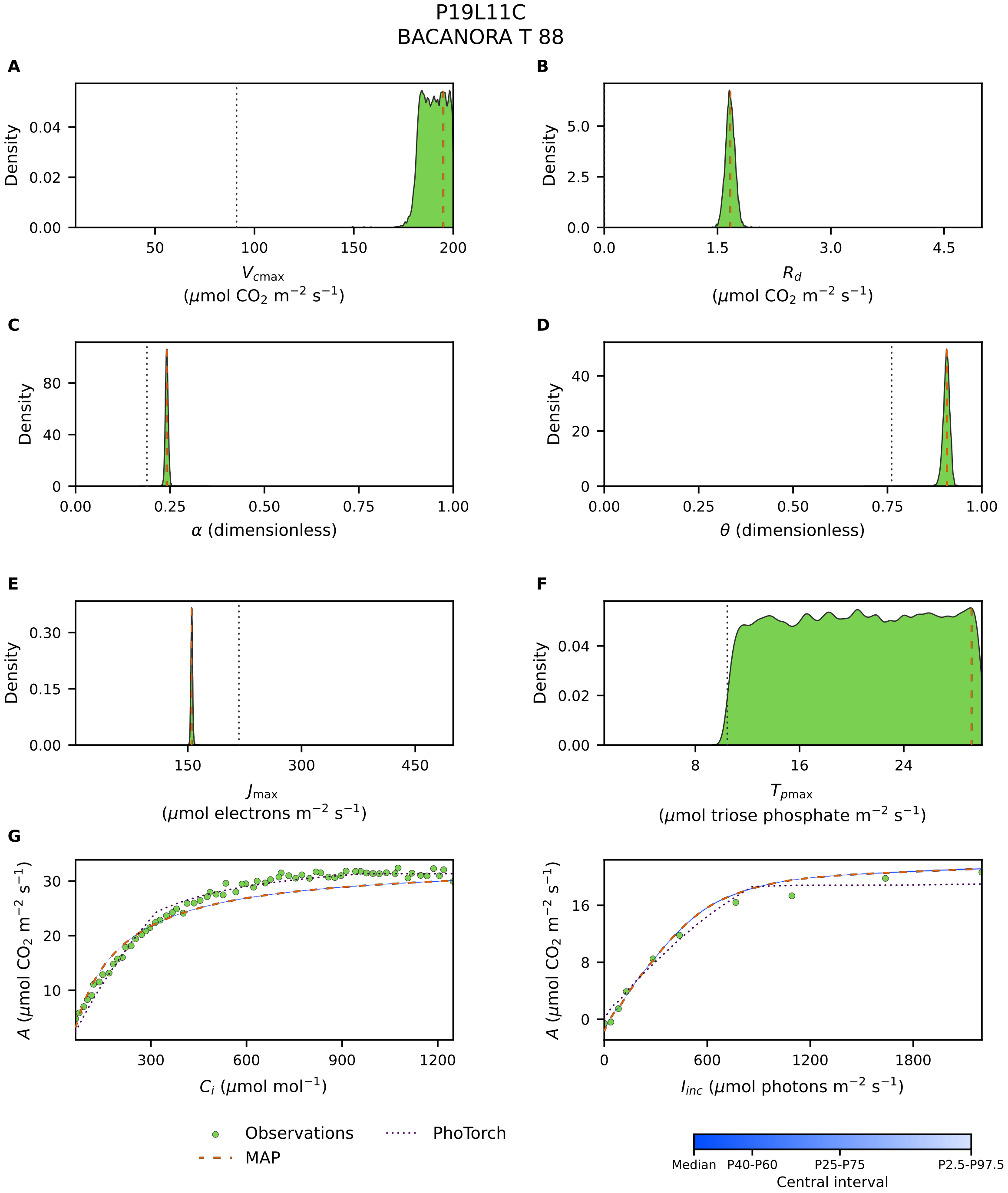


Figure S12: **Joint estimation of six photosynthetic parameters for wheat cultivar BACANORA T 88, plant `P19L11C`, using PhotoBayes and PhoTorch.** Both methods use the same RACiR $CO_2$-response and light-response observations. The joint maximum a posteriori (MAP) estimate is the retained PhotoBayes parameter vector with the highest posterior density. **A:** Marginal posterior probability density function (PDF) of $V_{c\max}$. **B:** Marginal posterior PDF of $R_d$. **C:** Marginal posterior PDF of $\alpha$. **D:** Marginal posterior PDF of $\theta$. **E:** Marginal posterior PDF of $J_{\max}$. **F:** Marginal posterior PDF of $T_{p\max}$. For all marginal PDFs (panels A to F), the green density shows the PhotoBayes posterior, the orange dashed vertical line marks the corresponding parameter coordinate of the joint MAP estimate, and the dark gray dotted vertical line marks the PhoTorch estimate. **G:** Fitted $CO_2$ response (left) and light response (right). Green circles represent the experimental observations, orange dashed curves show predictions from the joint MAP estimate, and violet dotted curves show the PhoTorch fits. Blue shading shows pointwise posterior response intervals calculated from 10,000 joint posterior draws, with darker shading indicating narrower central intervals and outer boundaries enclosing the central 95% (P2.5–P97.5). PhoTorch is represented by a single fitted curve without an uncertainty band.

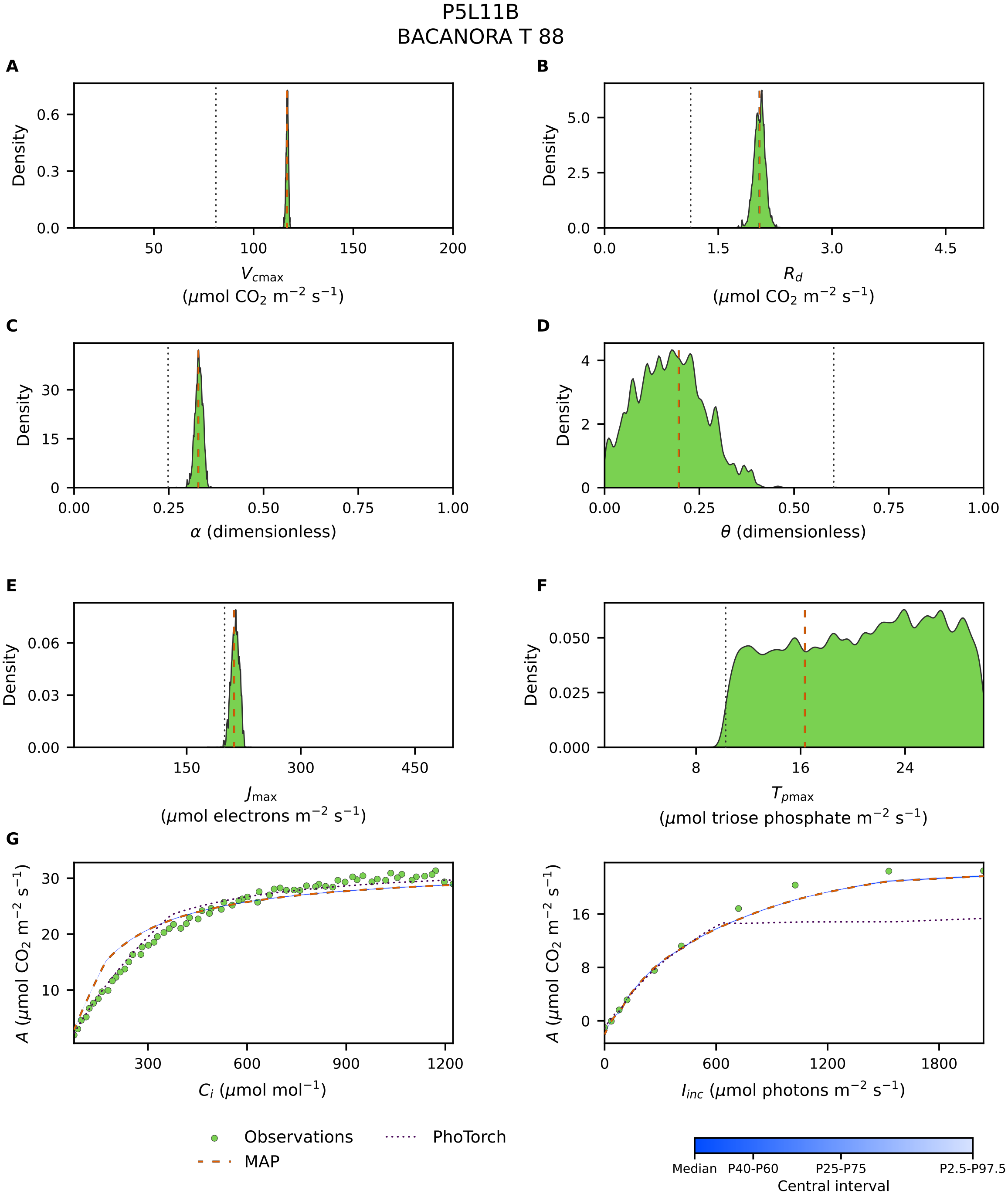


Figure S13: **Joint estimation of six photosynthetic parameters for wheat cultivar BACANORA T 88, plant `P5L11B`, using PhotoBayes and PhoTorch.** Both methods use the same RACiR $CO_2$-response and light-response observations. The joint maximum a posteriori (MAP) estimate is the retained PhotoBayes parameter vector with the highest posterior density. **A:** Marginal posterior probability density function (PDF) of $V_{c\,\mathrm{max}}$. **B:** Marginal posterior PDF of $R_d$. **C:** Marginal posterior PDF of $\alpha$. **D:** Marginal posterior PDF of $\theta$. **E:** Marginal posterior PDF of $J_{\mathrm{max}}$. **F:** Marginal posterior PDF of $T_{p\,\mathrm{max}}$. For all marginal PDFs (panels A to F), the green density shows the PhotoBayes posterior, the orange dashed vertical line marks the corresponding parameter coordinate of the joint MAP estimate, and the dark gray dotted vertical line marks the PhoTorch estimate. **G:** Fitted $CO_2$ response (left) and light response (right). Green circles represent the experimental observations, orange dashed curves show predictions from the joint MAP estimate, and violet dotted curves show the PhoTorch fits. Blue shading shows pointwise posterior response intervals calculated from 10,000 joint posterior draws, with darker shading indicating narrower central intervals and outer boundaries enclosing the central 95% (P2.5–P97.5). PhoTorch is represented by a single fitted curve without an uncertainty band.

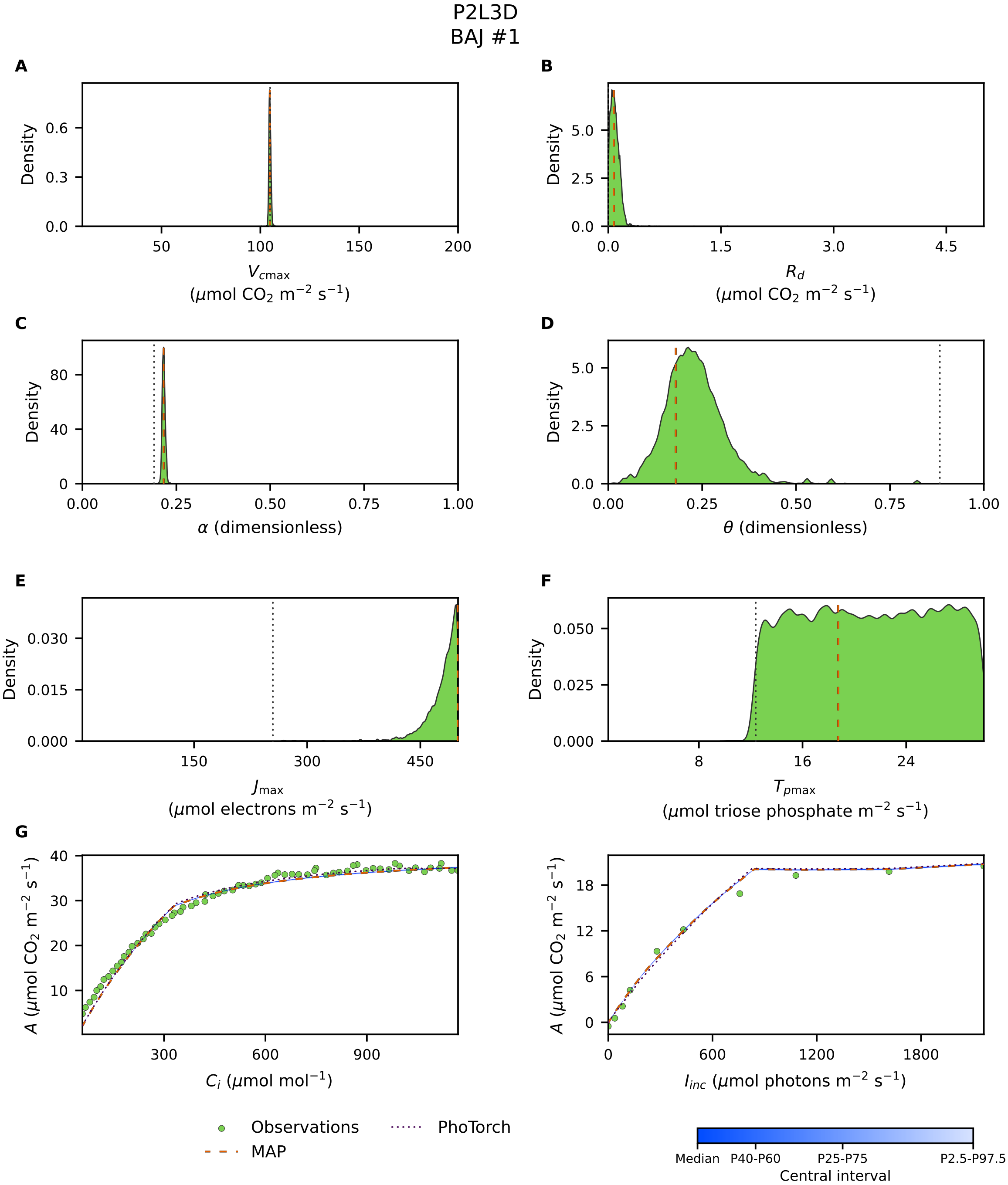


Figure S14: **Joint estimation of six photosynthetic parameters for wheat cultivar BAJ #1, plant `P2L3D`, using PhotoBayes and PhoTorch.** Both methods use the same RACiR $CO_2$-response and light-response observations. The joint maximum a posteriori (MAP) estimate is the retained PhotoBayes parameter vector with the highest posterior density. **A:** Marginal posterior probability density function (PDF) of $V_{c\max}$. **B:** Marginal posterior PDF of $R_d$. **C:** Marginal posterior PDF of $\alpha$. **D:** Marginal posterior PDF of $\theta$. **E:** Marginal posterior PDF of $J_{\max}$. **F:** Marginal posterior PDF of $T_{p\max}$. For all marginal PDFs (panels A to F), the green density shows the PhotoBayes posterior, the orange dashed vertical line marks the corresponding parameter coordinate of the joint MAP estimate, and the dark gray dotted vertical line marks the PhoTorch estimate. **G:** Fitted $CO_2$ response (left) and light response (right). Green circles represent the experimental observations, orange dashed curves show predictions from the joint MAP estimate, and violet dotted curves show the PhoTorch fits. Blue shading shows pointwise posterior response intervals calculated from 10,000 joint posterior draws, with darker shading indicating narrower central intervals and outer boundaries enclosing the central 95% (P2.5–P97.5). PhoTorch is represented by a single fitted curve without an uncertainty band.

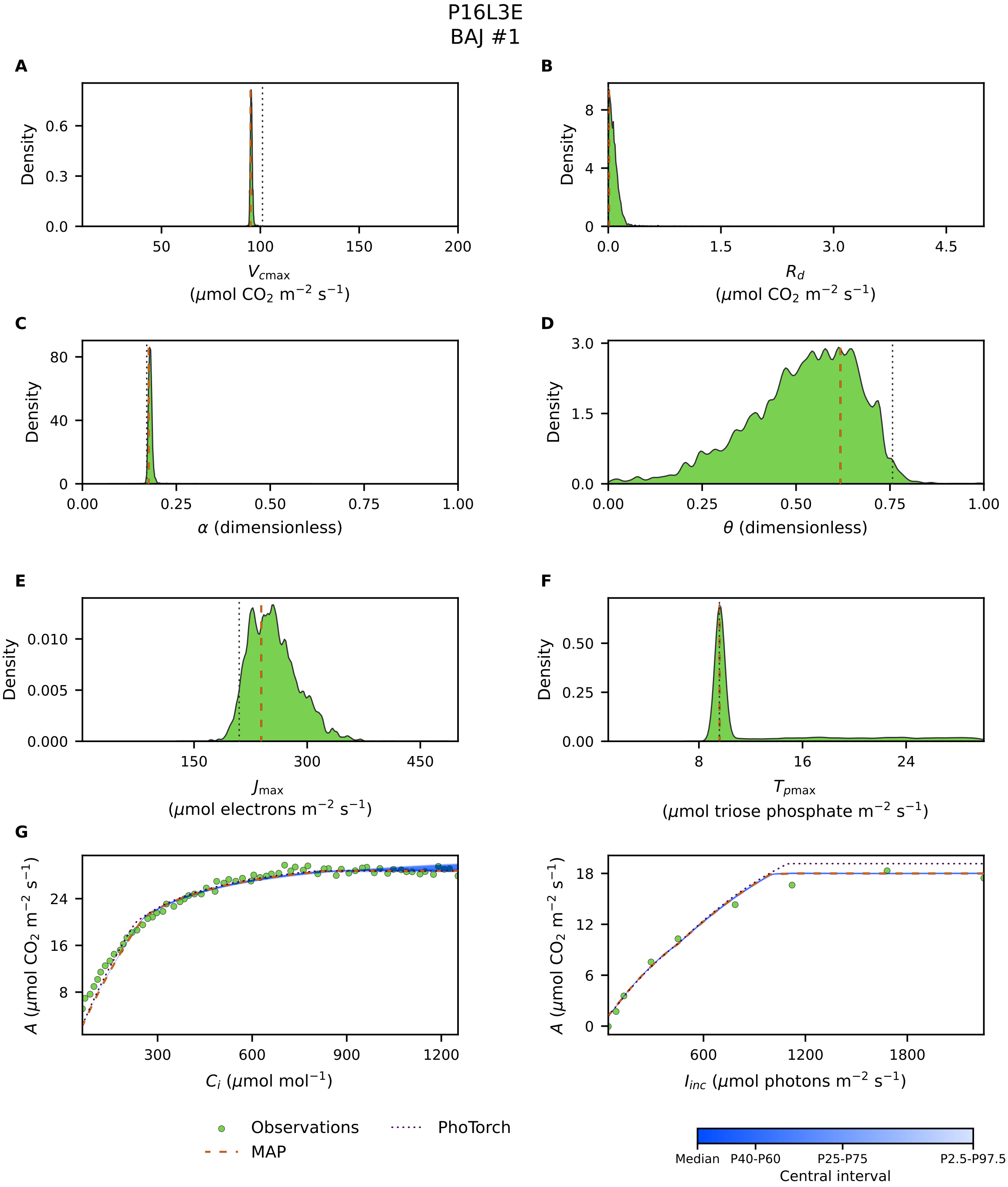



Figure S15: **Joint estimation of six photosynthetic parameters for wheat cultivar BAJ #1, plant `P16L3E`, using PhotoBayes and PhoTorch.** Both methods use the same RACiR $CO_2$-response and light-response observations. The joint maximum a posteriori (MAP) estimate is the retained PhotoBayes parameter vector with the highest posterior density. **A:** Marginal posterior probability density function (PDF) of $V_{c\,\mathrm{max}}$. **B:** Marginal posterior PDF of $R_d$. **C:** Marginal posterior PDF of $\alpha$. **D:** Marginal posterior PDF of $\theta$. **E:** Marginal posterior PDF of $J_{\mathrm{max}}$. **F:** Marginal posterior PDF of $T_{p\,\mathrm{max}}$. For all marginal PDFs (panels A to F), the green density shows the PhotoBayes posterior, the orange dashed vertical line marks the corresponding parameter coordinate of the joint MAP estimate, and the dark gray dotted vertical line marks the PhoTorch estimate. **G:** Fitted $CO_2$ response (left) and light response (right). Green circles represent the experimental observations, orange dashed curves show predictions from the joint MAP estimate, and violet dotted curves show the PhoTorch fits. Blue shading shows pointwise posterior response intervals calculated from 10,000 joint posterior draws, with darker shading indicating narrower central intervals and outer boundaries enclosing the central 95% (P2.5–P97.5). PhoTorch is represented by a single fitted curve without an uncertainty band.

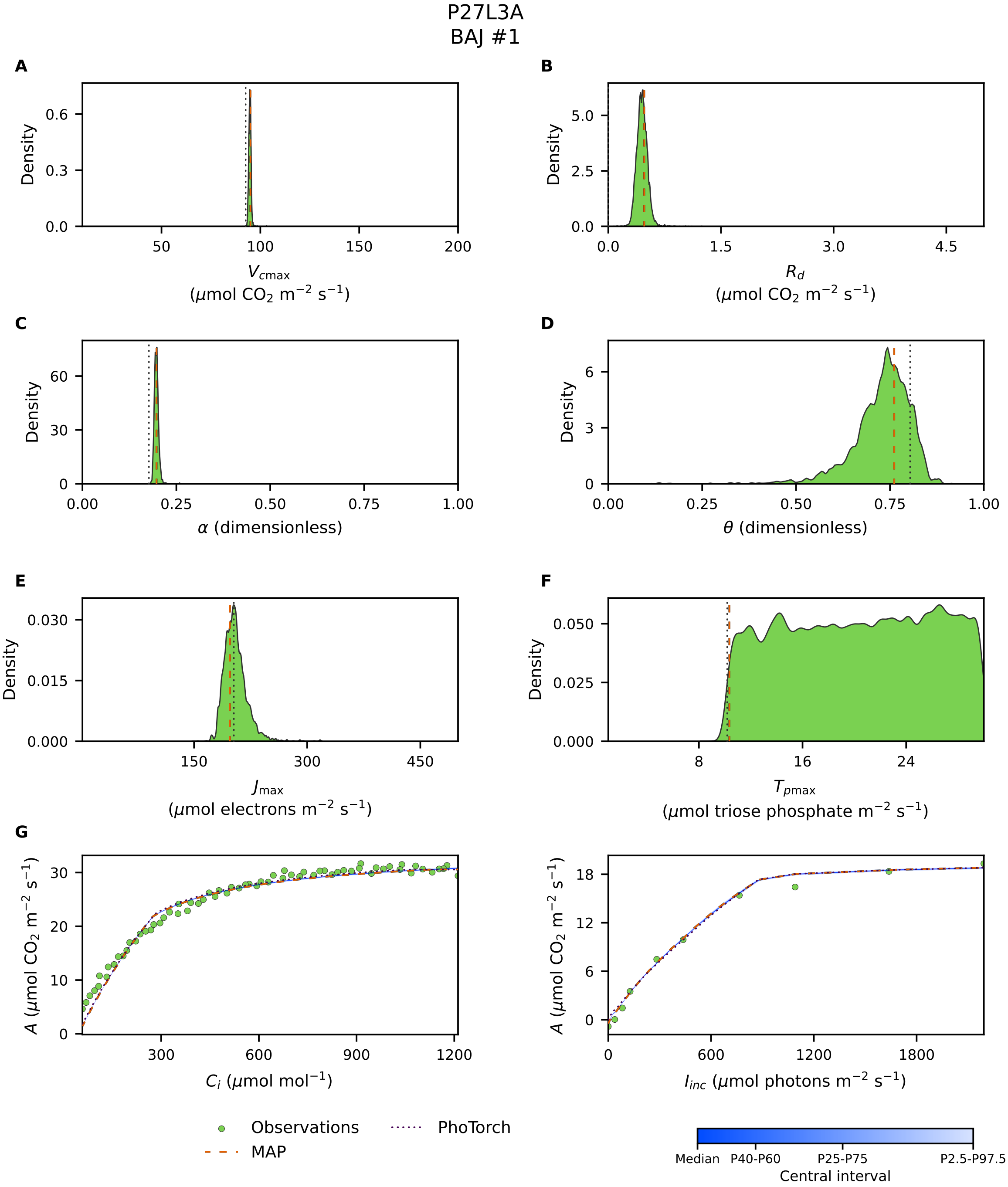



Figure S16: **Joint estimation of six photosynthetic parameters for wheat cultivar BAJ #1, plant `P27L3A`, using PhotoBayes and PhoTorch.** Both methods use the same RACiR $CO_2$-response and light-response observations. The joint maximum a posteriori (MAP) estimate is the retained PhotoBayes parameter vector with the highest posterior density. **A:** Marginal posterior probability density function (PDF) of $V_{c\max}$. **B:** Marginal posterior PDF of $R_d$. **C:** Marginal posterior PDF of $\alpha$. **D:** Marginal posterior PDF of $\theta$. **E:** Marginal posterior PDF of $J_{\max}$. **F:** Marginal posterior PDF of $T_{p\max}$. For all marginal PDFs (panels A to F), the green density shows the PhotoBayes posterior, the orange dashed vertical line marks the corresponding parameter coordinate of the joint MAP estimate, and the dark gray dotted vertical line marks the PhoTorch estimate. **G:** Fitted $CO_2$ response (left) and light response (right). Green circles represent the experimental observations, orange dashed curves show predictions from the joint MAP estimate, and violet dotted curves show the PhoTorch fits. Blue shading shows pointwise posterior response intervals calculated from 10,000 joint posterior draws, with darker shading indicating narrower central intervals and outer boundaries enclosing the central 95% (P2.5–P97.5). PhoTorch is represented by a single fitted curve without an uncertainty band.

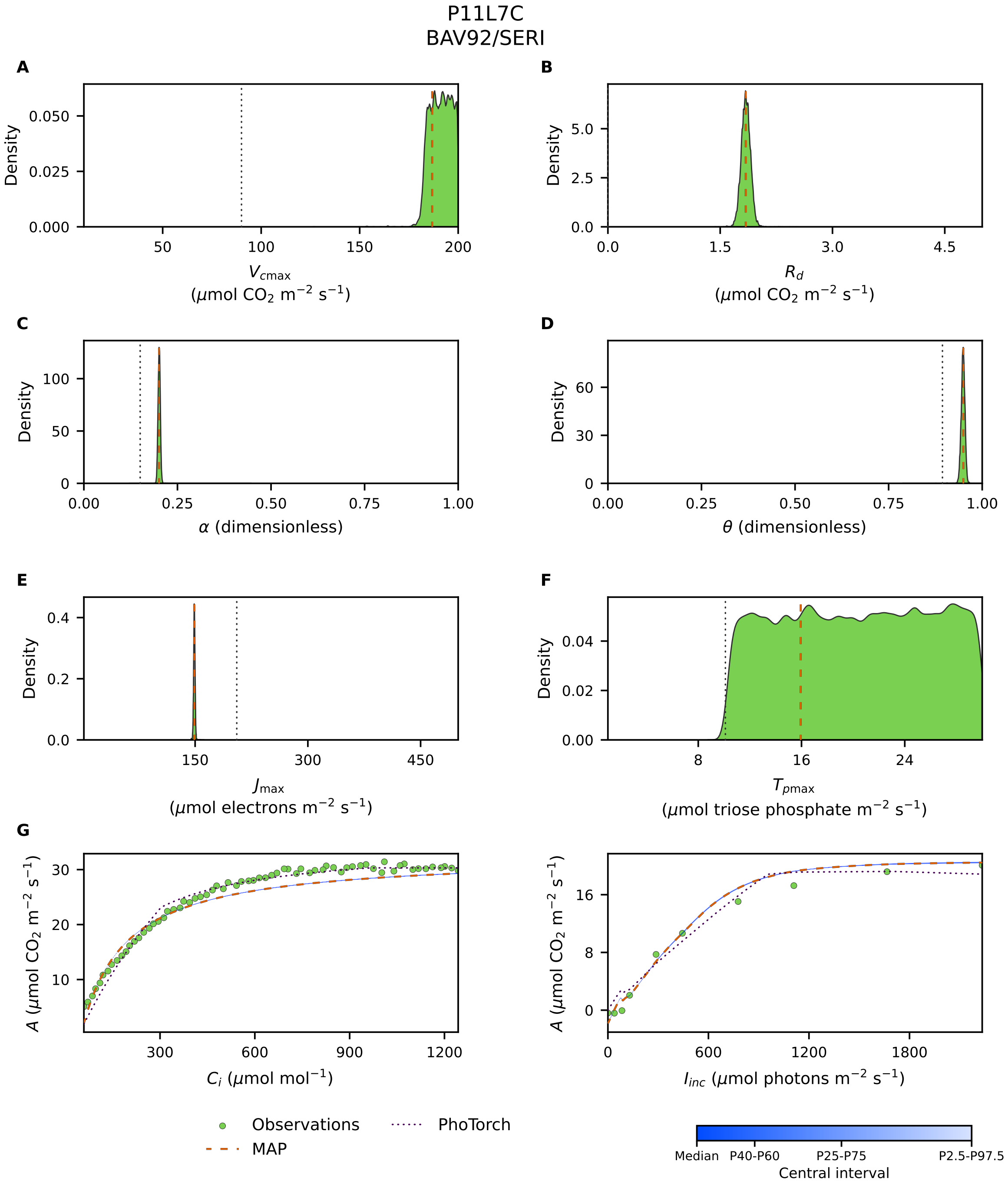


Figure S17: **Joint estimation of six photosynthetic parameters for wheat cultivar BAV92/SERI, plant `P11L7C`, using PhotoBayes and PhoTorch.** Both methods use the same RACiR $CO_2$-response and light-response observations. The joint maximum a posteriori (MAP) estimate is the retained PhotoBayes parameter vector with the highest posterior density. **A:** Marginal posterior probability density function (PDF) of $V_{c\max}$. **B:** Marginal posterior PDF of $R_d$. **C:** Marginal posterior PDF of $\alpha$. **D:** Marginal posterior PDF of $\theta$. **E:** Marginal posterior PDF of $J_{\max}$. **F:** Marginal posterior PDF of $T_{p\max}$. For all marginal PDFs (panels A to F), the green density shows the PhotoBayes posterior, the orange dashed vertical line marks the corresponding parameter coordinate of the joint MAP estimate, and the dark gray dotted vertical line marks the PhoTorch estimate. **G:** Fitted $CO_2$ response (left) and light response (right). Green circles represent the experimental observations, orange dashed curves show predictions from the joint MAP estimate, and violet dotted curves show the PhoTorch fits. Blue shading shows pointwise posterior response intervals calculated from 10,000 joint posterior draws, with darker shading indicating narrower central intervals and outer boundaries enclosing the central 95% (P2.5–P97.5). PhoTorch is represented by a single fitted curve without an uncertainty band.

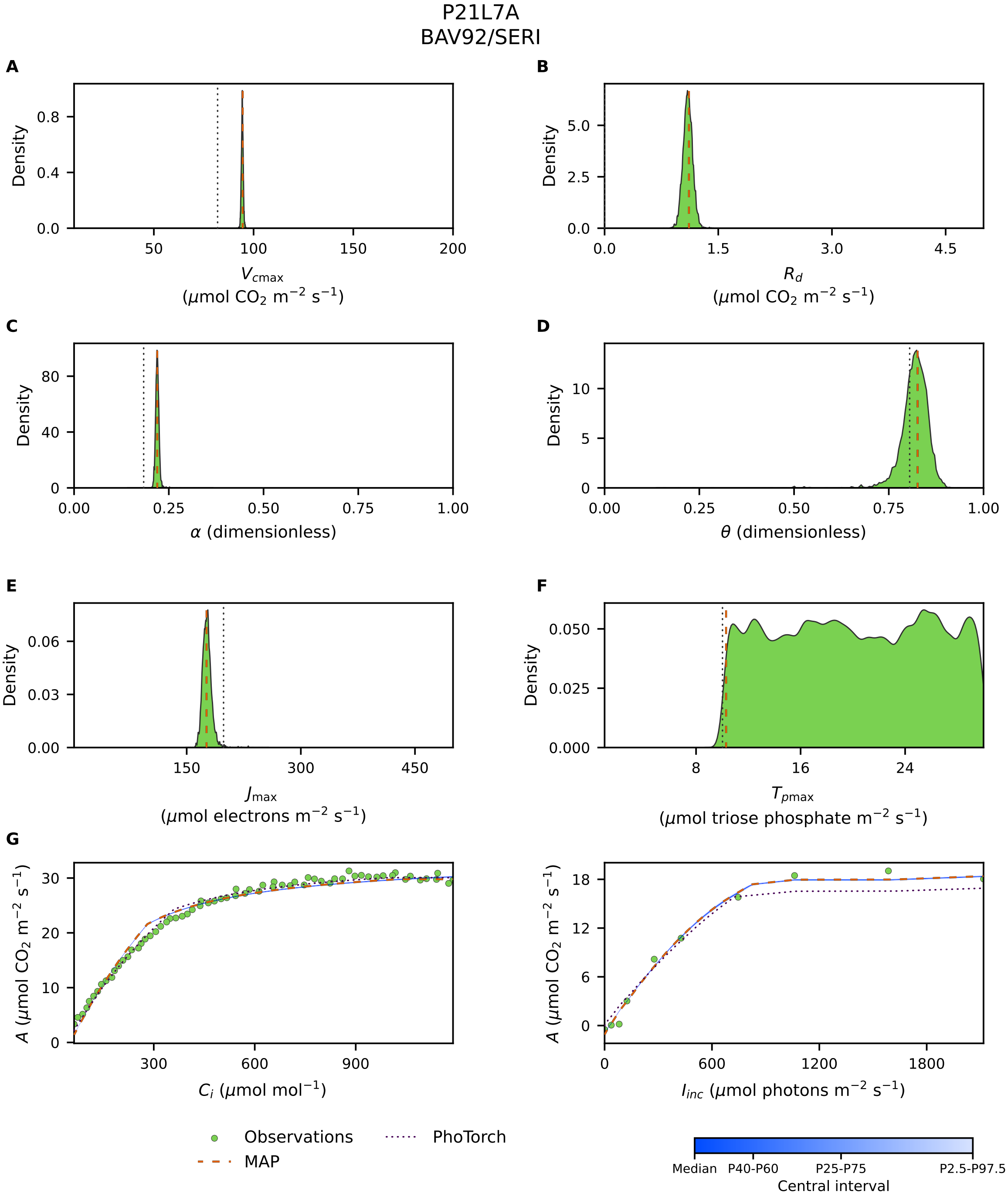



Figure S18: **Joint estimation of six photosynthetic parameters for wheat cultivar BAV92/SERI, plant `P21L7A`, using PhotoBayes and PhoTorch.** Both methods use the same RACiR $CO_2$-response and light-response observations. The joint maximum a posteriori (MAP) estimate is the retained PhotoBayes parameter vector with the highest posterior density. **A:** Marginal posterior probability density function (PDF) of $V_{c\,\mathrm{max}}$. **B:** Marginal posterior PDF of $R_d$. **C:** Marginal posterior PDF of $\alpha$. **D:** Marginal posterior PDF of $\theta$. **E:** Marginal posterior PDF of $J_{\mathrm{max}}$. **F:** Marginal posterior PDF of $T_{p\,\mathrm{max}}$. For all marginal PDFs (panels A to F), the green density shows the PhotoBayes posterior, the orange dashed vertical line marks the corresponding parameter coordinate of the joint MAP estimate, and the dark gray dotted vertical line marks the PhoTorch estimate. **G:** Fitted $CO_2$ response (left) and light response (right). Green circles represent the experimental observations, orange dashed curves show predictions from the joint MAP estimate, and violet dotted curves show the PhoTorch fits. Blue shading shows pointwise posterior response intervals calculated from 10,000 joint posterior draws, with darker shading indicating narrower central intervals and outer boundaries enclosing the central 95% (P2.5–P97.5). PhoTorch is represented by a single fitted curve without an uncertainty band.

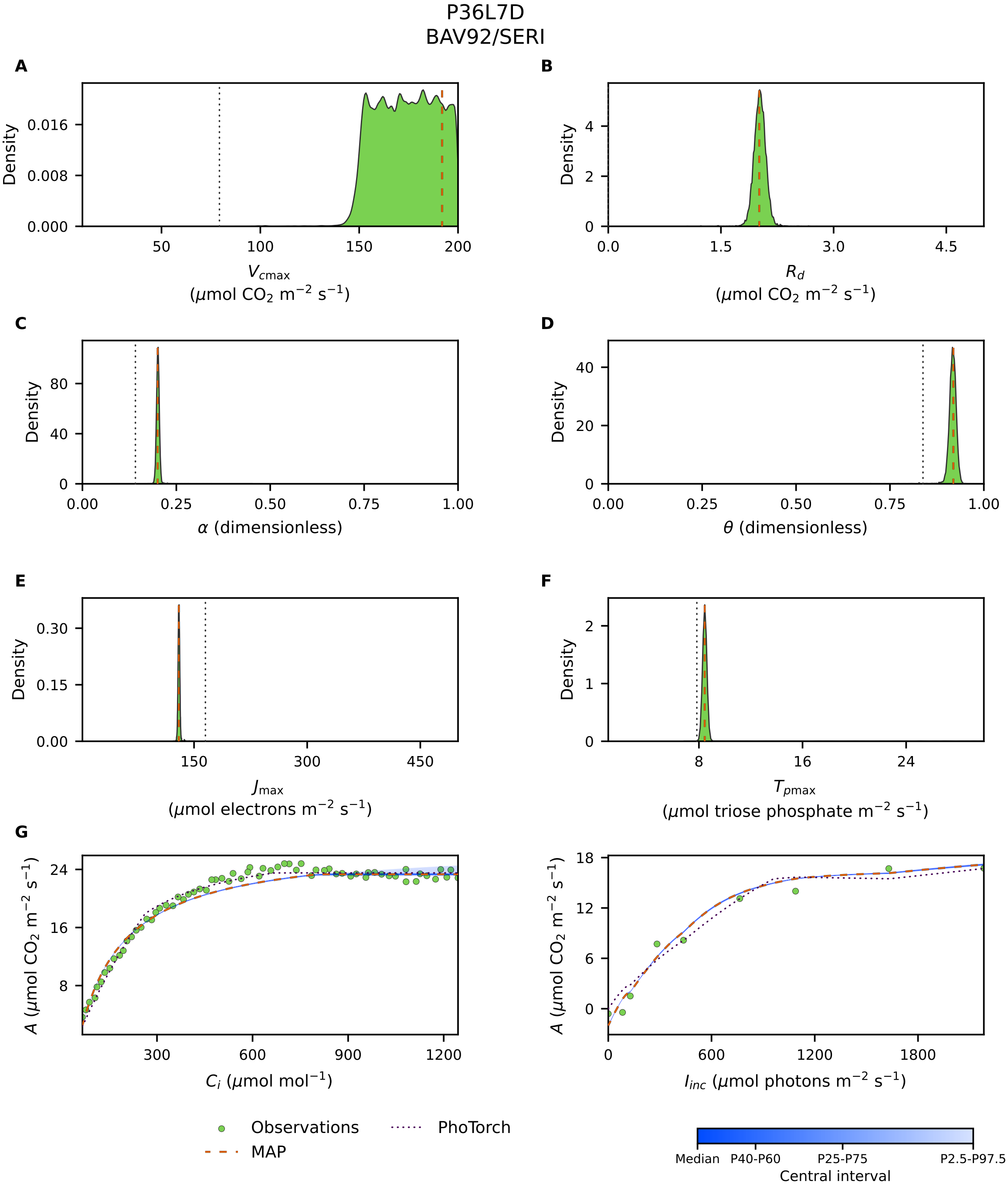


Figure S19: **Joint estimation of six photosynthetic parameters for wheat cultivar BAV92/SERI, plant `P36L7D`, using PhotoBayes and PhoTorch.** Both methods use the same RACiR $CO_2$-response and light-response observations. The joint maximum a posteriori (MAP) estimate is the retained PhotoBayes parameter vector with the highest posterior density. **A:** Marginal posterior probability density function (PDF) of $V_{c\,\text{max}}$. **B:** Marginal posterior PDF of $R_d$. **C:** Marginal posterior PDF of $\alpha$. **D:** Marginal posterior PDF of $\theta$. **E:** Marginal posterior PDF of $J_{\text{max}}$. **F:** Marginal posterior PDF of $T_{p\,\text{max}}$. For all marginal PDFs (panels A to F), the green density shows the PhotoBayes posterior, the orange dashed vertical line marks the corresponding parameter coordinate of the joint MAP estimate, and the dark gray dotted vertical line marks the PhoTorch estimate. **G:** Fitted $CO_2$ response (left) and light response (right). Green circles represent the experimental observations, orange dashed curves show predictions from the joint MAP estimate, and violet dotted curves show the PhoTorch fits. Blue shading shows pointwise posterior response intervals calculated from 10,000 joint posterior draws, with darker shading indicating narrower central intervals and outer boundaries enclosing the central 95% (P2.5–P97.5). PhoTorch is represented by a single fitted curve without an uncertainty band.

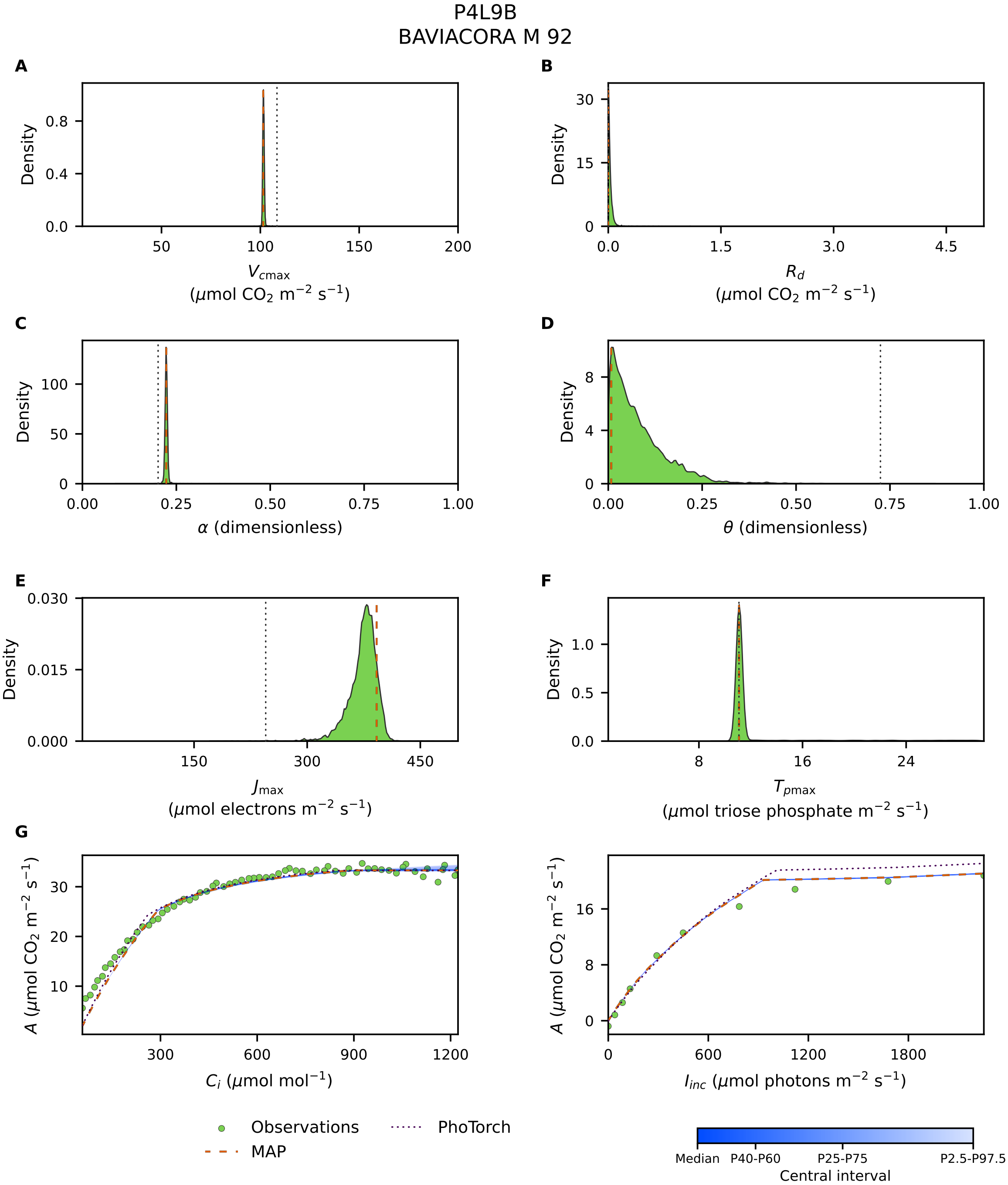



Figure S20: **Joint estimation of six photosynthetic parameters for wheat cultivar BAVIACORA M 92, plant `P4L9B`, using PhotoBayes and PhoTorch.** Both methods use the same RACiR $CO_2$-response and light-response observations. The joint maximum a posteriori (MAP) estimate is the retained PhotoBayes parameter vector with the highest posterior density. **A:** Marginal posterior probability density function (PDF) of $V_{c\,\mathrm{max}}$. **B:** Marginal posterior PDF of $R_d$. **C:** Marginal posterior PDF of $\alpha$. **D:** Marginal posterior PDF of $\theta$. **E:** Marginal posterior PDF of $J_{\mathrm{max}}$. **F:** Marginal posterior PDF of $T_{p\,\mathrm{max}}$. For all marginal PDFs (panels A to F), the green density shows the PhotoBayes posterior, the orange dashed vertical line marks the corresponding parameter coordinate of the joint MAP estimate, and the dark gray dotted vertical line marks the PhoTorch estimate. **G:** Fitted $CO_2$ response (left) and light response (right). Green circles represent the experimental observations, orange dashed curves show predictions from the joint MAP estimate, and violet dotted curves show the PhoTorch fits. Blue shading shows pointwise posterior response intervals calculated from 10,000 joint posterior draws, with darker shading indicating narrower central intervals and outer boundaries enclosing the central 95% (P2.5–P97.5). PhoTorch is represented by a single fitted curve without an uncertainty band.

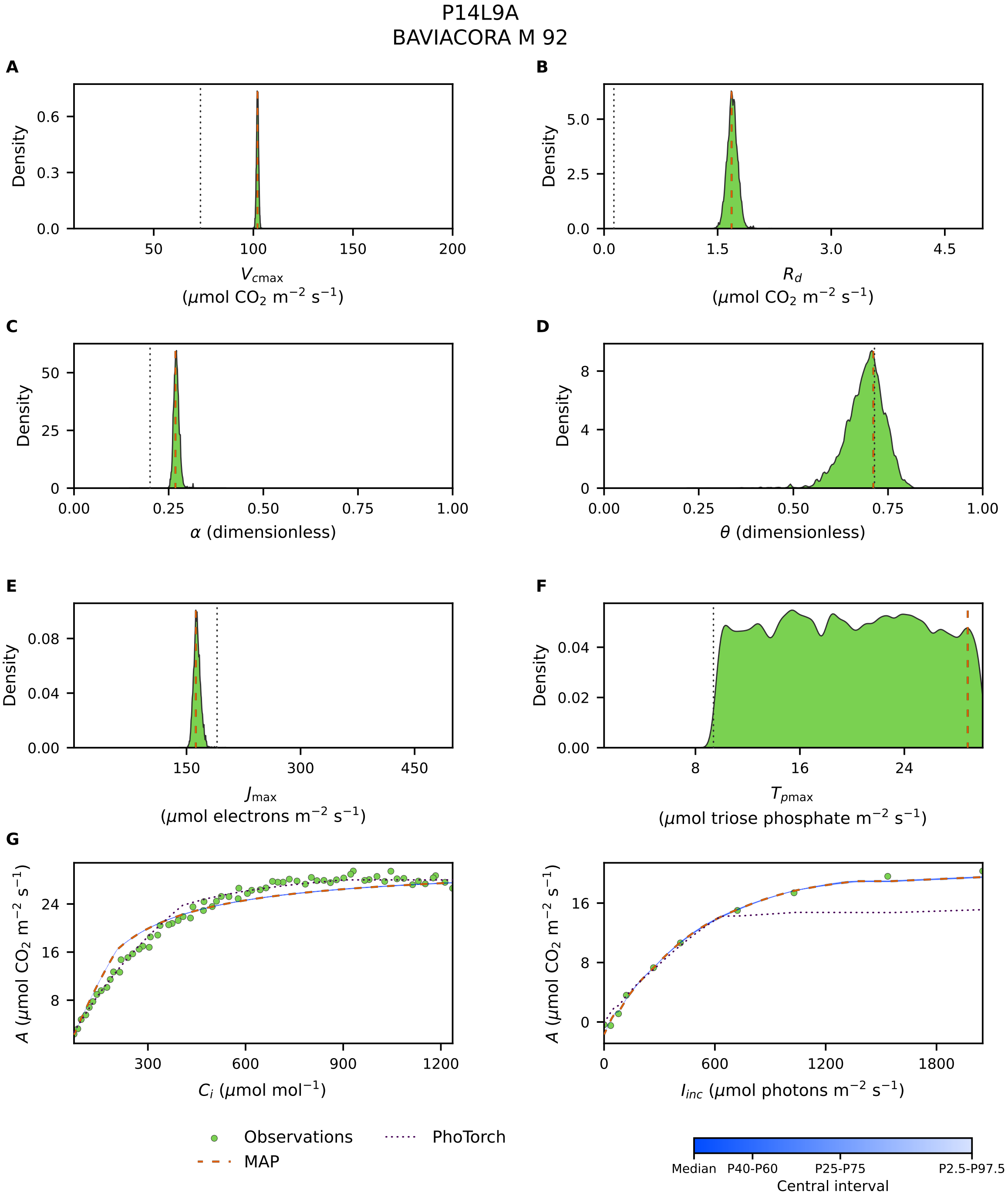


Figure S21: **Joint estimation of six photosynthetic parameters for wheat cultivar BAVIACORA M 92, plant `P14L9A`, using PhotoBayes and PhoTorch.** Both methods use the same RACiR $CO_2$-response and light-response observations. The joint maximum a posteriori (MAP) estimate is the retained PhotoBayes parameter vector with the highest posterior density. **A:** Marginal posterior probability density function (PDF) of $V_{c\,\mathrm{max}}$. **B:** Marginal posterior PDF of $R_d$. **C:** Marginal posterior PDF of $\alpha$. **D:** Marginal posterior PDF of $\theta$. **E:** Marginal posterior PDF of $J_{\mathrm{max}}$. **F:** Marginal posterior PDF of $T_{p\,\mathrm{max}}$. For all marginal PDFs (panels A to F), the green density shows the PhotoBayes posterior, the orange dashed vertical line marks the corresponding parameter coordinate of the joint MAP estimate, and the dark gray dotted vertical line marks the PhoTorch estimate. **G:** Fitted $CO_2$ response (left) and light response (right). Green circles represent the experimental observations, orange dashed curves show predictions from the joint MAP estimate, and violet dotted curves show the PhoTorch fits. Blue shading shows pointwise posterior response intervals calculated from 10,000 joint posterior draws, with darker shading indicating narrower central intervals and outer boundaries enclosing the central 95% (P2.5–P97.5). PhoTorch is represented by a single fitted curve without an uncertainty band.

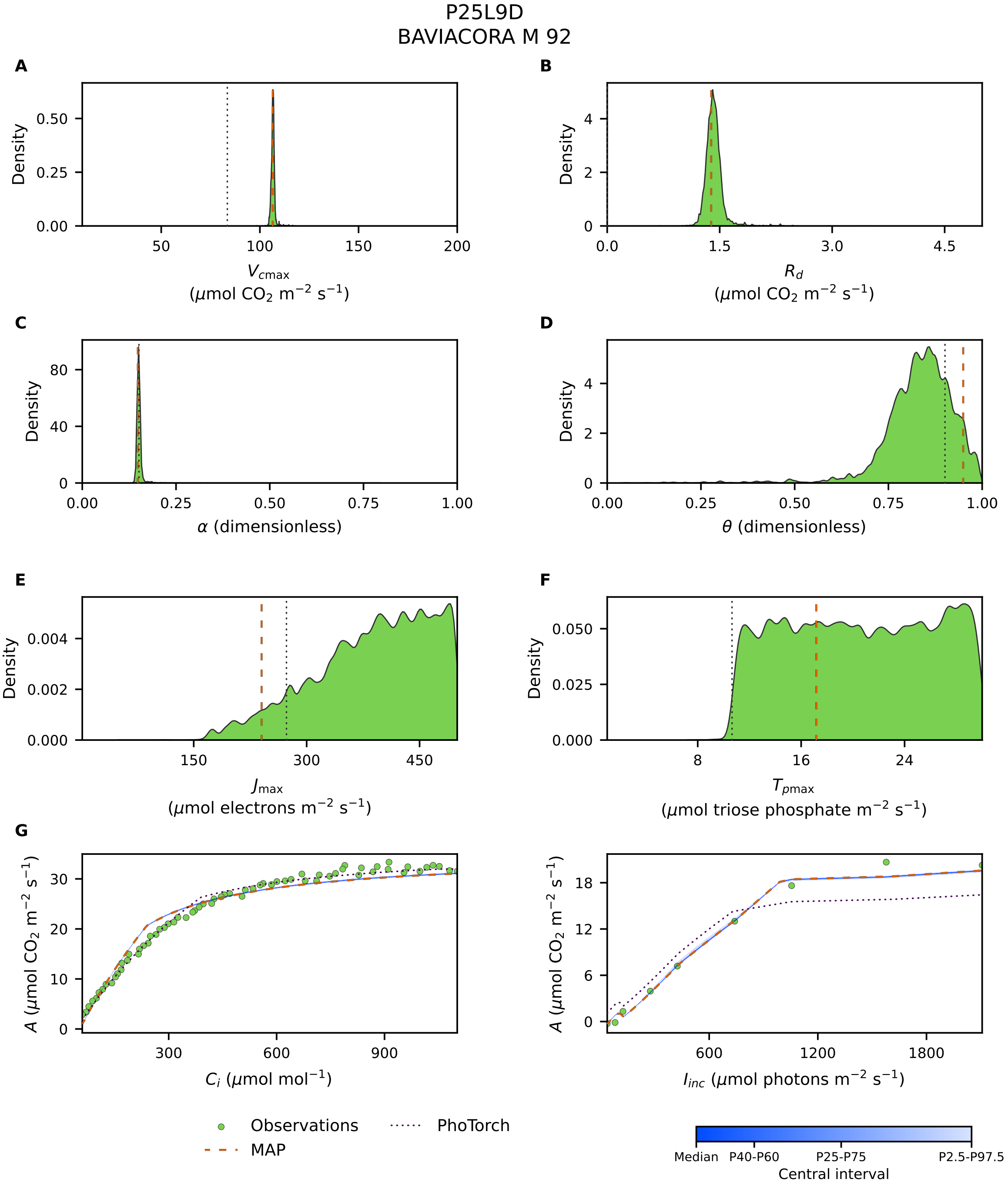


Figure S22: **Joint estimation of six photosynthetic parameters for wheat cultivar BAVIACORA M 92, plant `P25L9D`, using PhotoBayes and PhoTorch.** Both methods use the same RACiR $CO_2$-response and light-response observations. The joint maximum a posteriori (MAP) estimate is the retained PhotoBayes parameter vector with the highest posterior density. **A:** Marginal posterior probability density function (PDF) of $V_{c\,\mathrm{max}}$. **B:** Marginal posterior PDF of $R_d$. **C:** Marginal posterior PDF of $\alpha$. **D:** Marginal posterior PDF of $\theta$. **E:** Marginal posterior PDF of $J_{\mathrm{max}}$. **F:** Marginal posterior PDF of $T_{p\,\mathrm{max}}$. For all marginal PDFs (panels A to F), the green density shows the PhotoBayes posterior, the orange dashed vertical line marks the corresponding parameter coordinate of the joint MAP estimate, and the dark gray dotted vertical line marks the PhoTorch estimate. **G:** Fitted $CO_2$ response (left) and light response (right). Green circles represent the experimental observations, orange dashed curves show predictions from the joint MAP estimate, and violet dotted curves show the PhoTorch fits. Blue shading shows pointwise posterior response intervals calculated from 10,000 joint posterior draws, with darker shading indicating narrower central intervals and outer boundaries enclosing the central 95% (P2.5–P97.5). PhoTorch is represented by a single fitted curve without an uncertainty band.

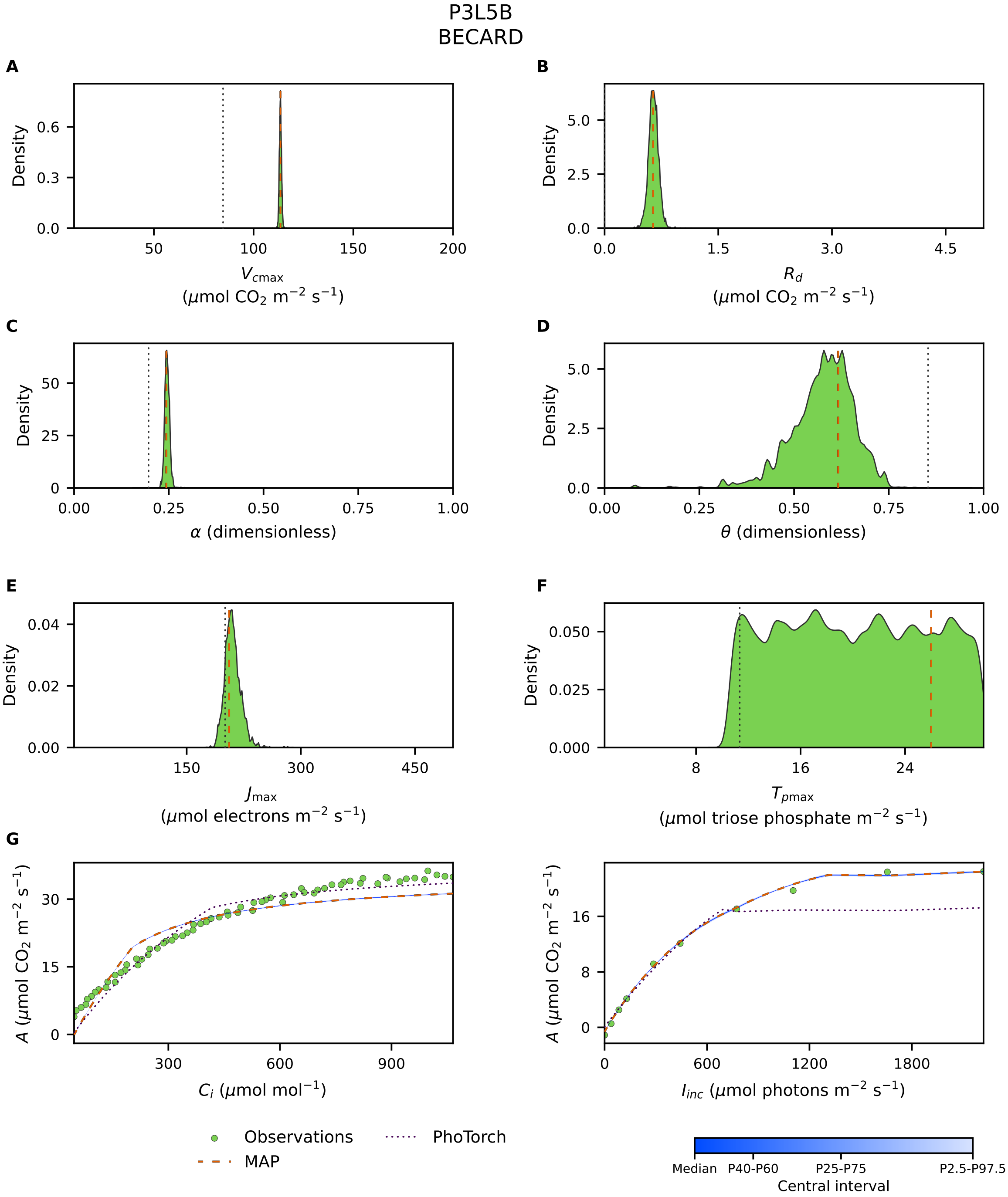


Figure S23: **Joint estimation of six photosynthetic parameters for wheat cultivar BECARD, plant `P3L5B`, using PhotoBayes and PhoTorch.** Both methods use the same RACiR $CO_2$-response and light-response observations. The joint maximum a posteriori (MAP) estimate is the retained PhotoBayes parameter vector with the highest posterior density. **A:** Marginal posterior probability density function (PDF) of $V_{c\,\max}$. **B:** Marginal posterior PDF of $R_d$. **C:** Marginal posterior PDF of $\alpha$. **D:** Marginal posterior PDF of $\theta$. **E:** Marginal posterior PDF of $J_{\max}$. **F:** Marginal posterior PDF of $T_{p\,\max}$. For all marginal PDFs (panels A to F), the green density shows the PhotoBayes posterior, the orange dashed vertical line marks the corresponding parameter coordinate of the joint MAP estimate, and the dark gray dotted vertical line marks the PhoTorch estimate. **G:** Fitted $CO_2$ response (left) and light response (right). Green circles represent the experimental observations, orange dashed curves show predictions from the joint MAP estimate, and violet dotted curves show the PhoTorch fits. Blue shading shows pointwise posterior response intervals calculated from 10,000 joint posterior draws, with darker shading indicating narrower central intervals and outer boundaries enclosing the central 95% (P2.5–P97.5). PhoTorch is represented by a single fitted curve without an uncertainty band.

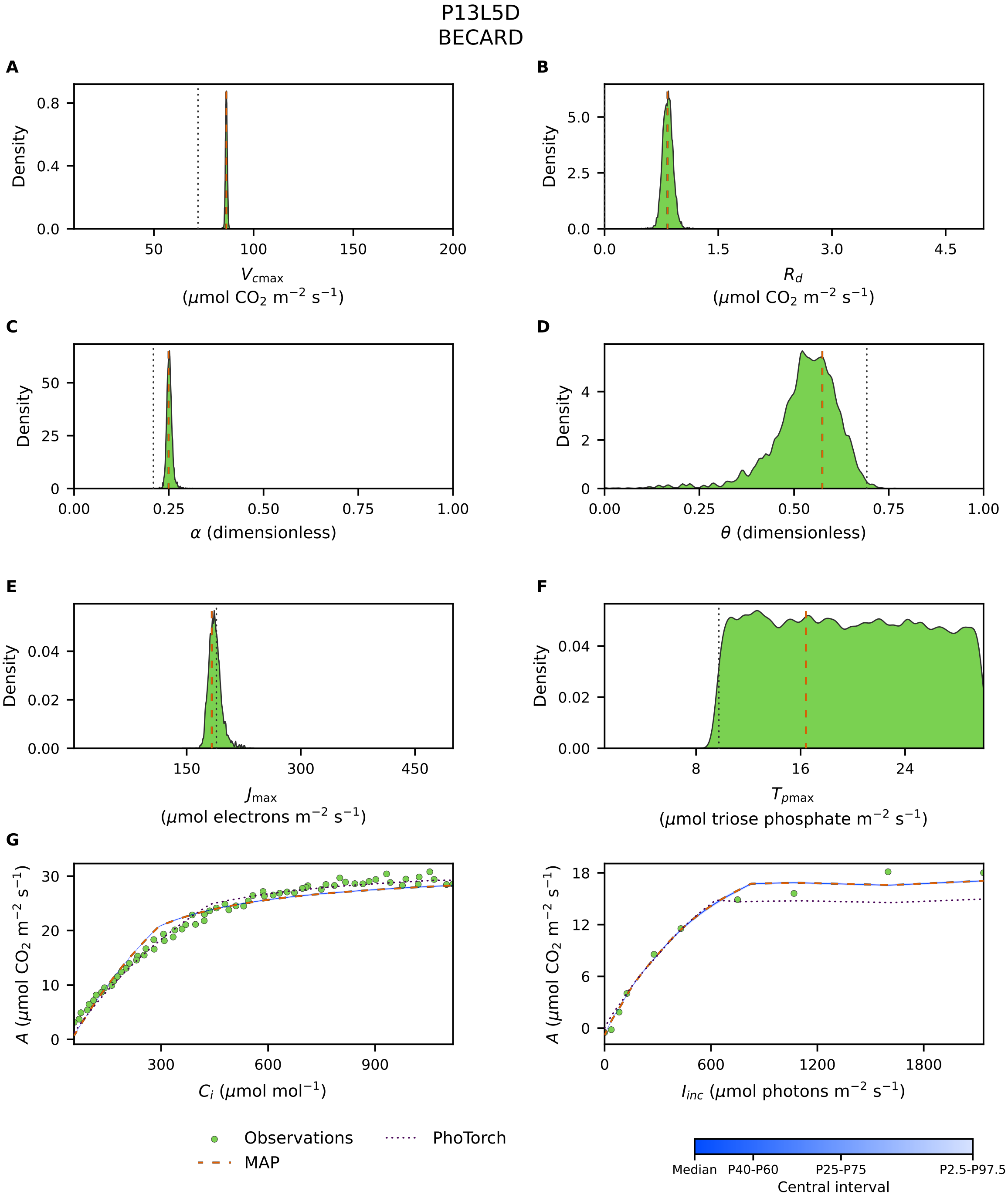



Figure S24: **Joint estimation of six photosynthetic parameters for wheat cultivar BECARD, plant `P13L5D`, using PhotoBayes and PhoTorch.** Both methods use the same RACiR $CO_2$-response and light-response observations. The joint maximum a posteriori (MAP) estimate is the retained PhotoBayes parameter vector with the highest posterior density. **A:** Marginal posterior probability density function (PDF) of $V_{c\,\text{max}}$. **B:** Marginal posterior PDF of $R_d$. **C:** Marginal posterior PDF of $\alpha$. **D:** Marginal posterior PDF of $\theta$. **E:** Marginal posterior PDF of $J_{\text{max}}$. **F:** Marginal posterior PDF of $T_{p\,\text{max}}$. For all marginal PDFs (panels A to F), the green density shows the PhotoBayes posterior, the orange dashed vertical line marks the corresponding parameter coordinate of the joint MAP estimate, and the dark gray dotted vertical line marks the PhoTorch estimate. **G:** Fitted $CO_2$ response (left) and light response (right). Green circles represent the experimental observations, orange dashed curves show predictions from the joint MAP estimate, and violet dotted curves show the PhoTorch fits. Blue shading shows pointwise posterior response intervals calculated from 10,000 joint posterior draws, with darker shading indicating narrower central intervals and outer boundaries enclosing the central 95% (P2.5–P97.5). PhoTorch is represented by a single fitted curve without an uncertainty band.

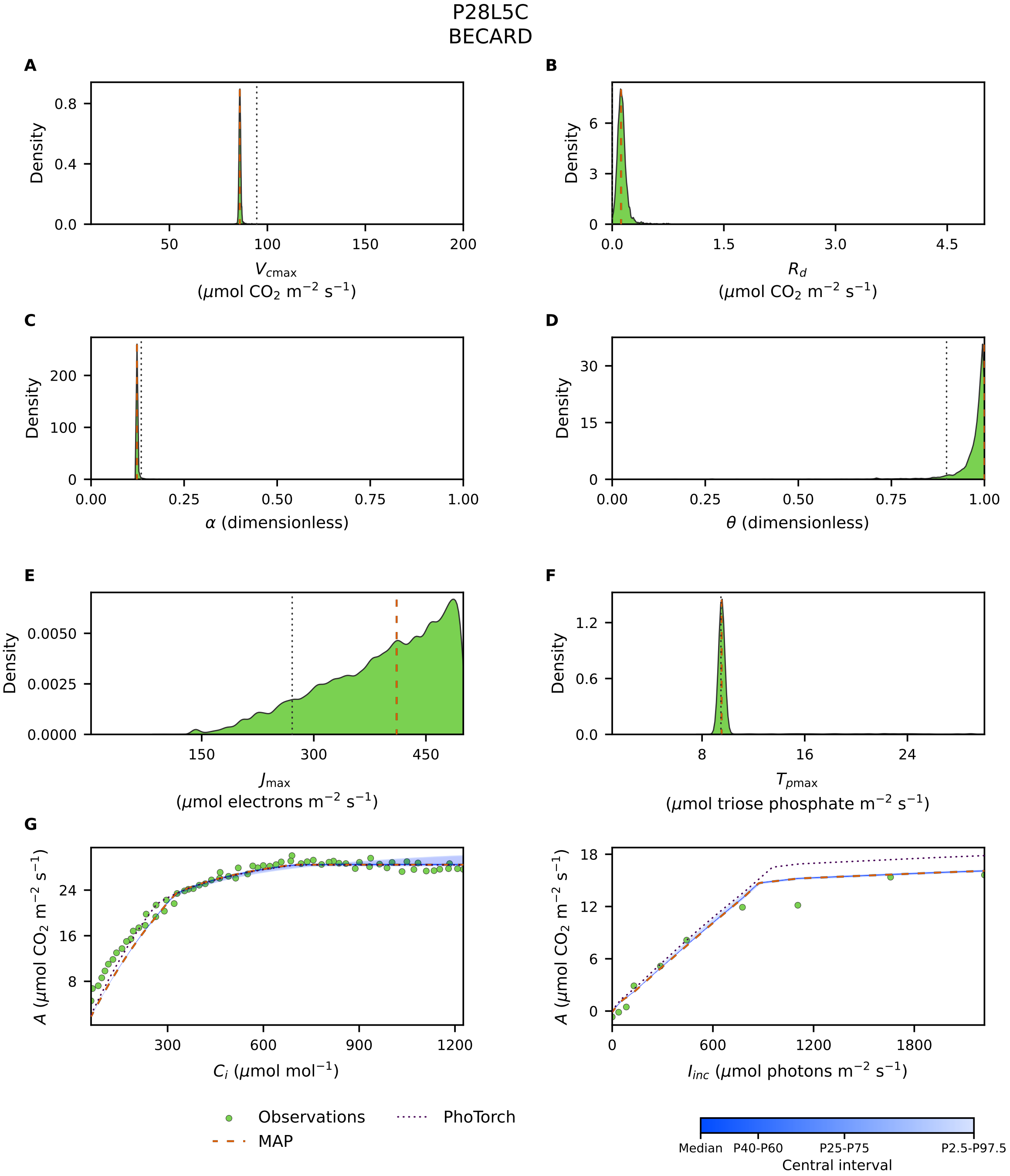


Figure S25: **Joint estimation of six photosynthetic parameters for wheat cultivar BECARD, plant `P28L5C`, using PhotoBayes and PhoTorch.** Both methods use the same RACiR $CO_2$-response and light-response observations. The joint maximum a posteriori (MAP) estimate is the retained PhotoBayes parameter vector with the highest posterior density. **A:** Marginal posterior probability density function (PDF) of $V_{c\max}$. **B:** Marginal posterior PDF of $R_d$. **C:** Marginal posterior PDF of $\alpha$. **D:** Marginal posterior PDF of $\theta$. **E:** Marginal posterior PDF of $J_{\max}$. **F:** Marginal posterior PDF of $T_{p\max}$. For all marginal PDFs (panels A to F), the green density shows the PhotoBayes posterior, the orange dashed vertical line marks the corresponding parameter coordinate of the joint MAP estimate, and the dark gray dotted vertical line marks the PhoTorch estimate. **G:** Fitted $CO_2$ response (left) and light response (right). Green circles represent the experimental observations, orange dashed curves show predictions from the joint MAP estimate, and violet dotted curves show the PhoTorch fits. Blue shading shows pointwise posterior response intervals calculated from 10,000 joint posterior draws, with darker shading indicating narrower central intervals and outer boundaries enclosing the central 95% (P2.5–P97.5). PhoTorch is represented by a single fitted curve without an uncertainty band.

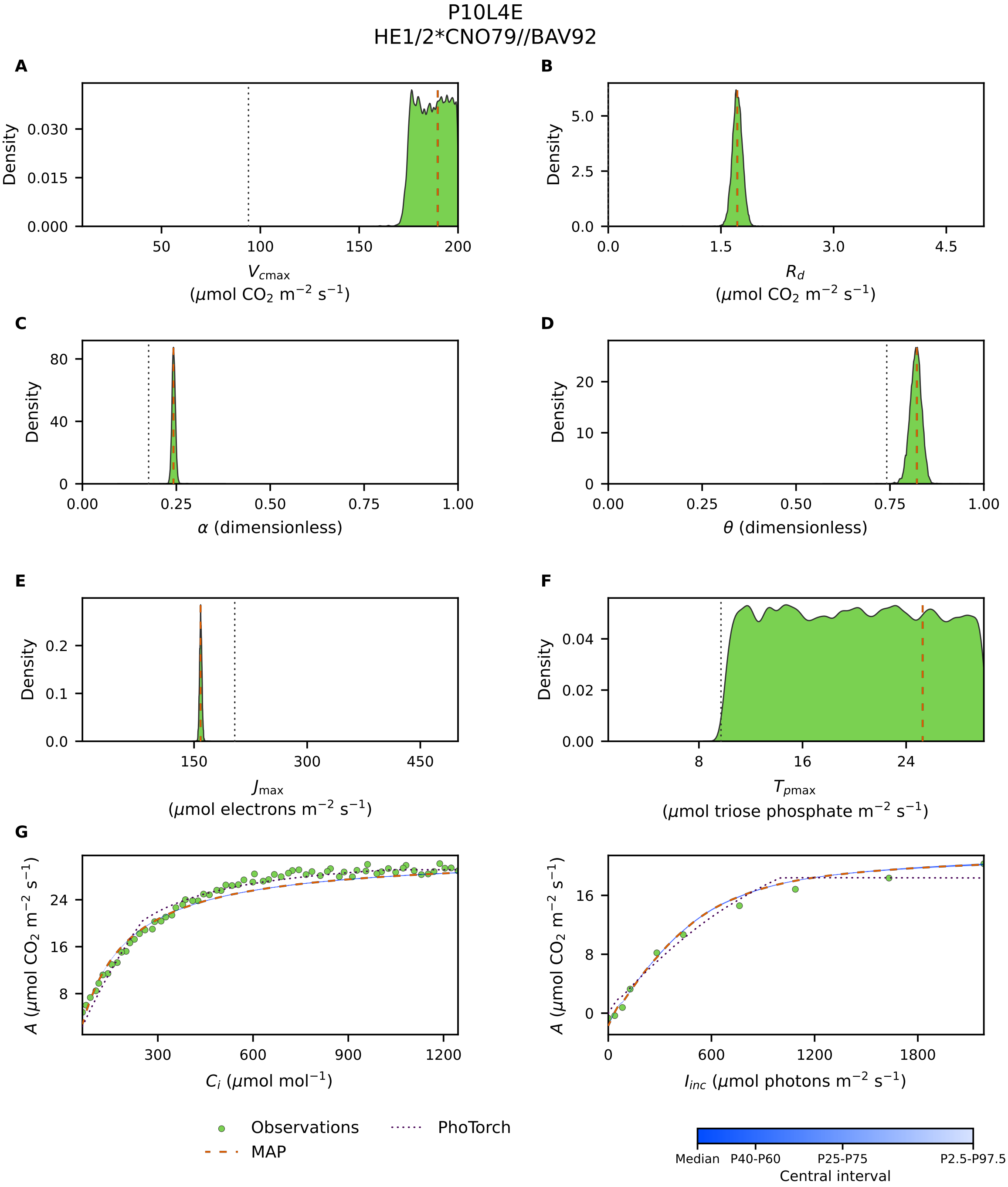



Figure S26: **Joint estimation of six photosynthetic parameters for wheat cultivar HE1/2*CNO79//BAV92, plant `P10L4E`, using PhotoBayes and PhoTorch.** Both methods use the same RACiR $CO_2$-response and light-response observations. The joint maximum a posteriori (MAP) estimate is the retained PhotoBayes parameter vector with the highest posterior density. **A:** Marginal posterior probability density function (PDF) of $V_{c\max}$. **B:** Marginal posterior PDF of $R_d$. **C:** Marginal posterior PDF of $\alpha$. **D:** Marginal posterior PDF of $\theta$. **E:** Marginal posterior PDF of $J_{\max}$. **F:** Marginal posterior PDF of $T_{p\max}$. For all marginal PDFs (panels A to F), the green density shows the PhotoBayes posterior, the orange dashed vertical line marks the corresponding parameter coordinate of the joint MAP estimate, and the dark gray dotted vertical line marks the PhoTorch estimate. **G:** Fitted $CO_2$ response (left) and light response (right). Green circles represent the experimental observations, orange dashed curves show predictions from the joint MAP estimate, and violet dotted curves show the PhoTorch fits. Blue shading shows pointwise posterior response intervals calculated from 10,000 joint posterior draws, with darker shading indicating narrower central intervals and outer boundaries enclosing the central 95% (P2.5–P97.5). PhoTorch is represented by a single fitted curve without an uncertainty band.

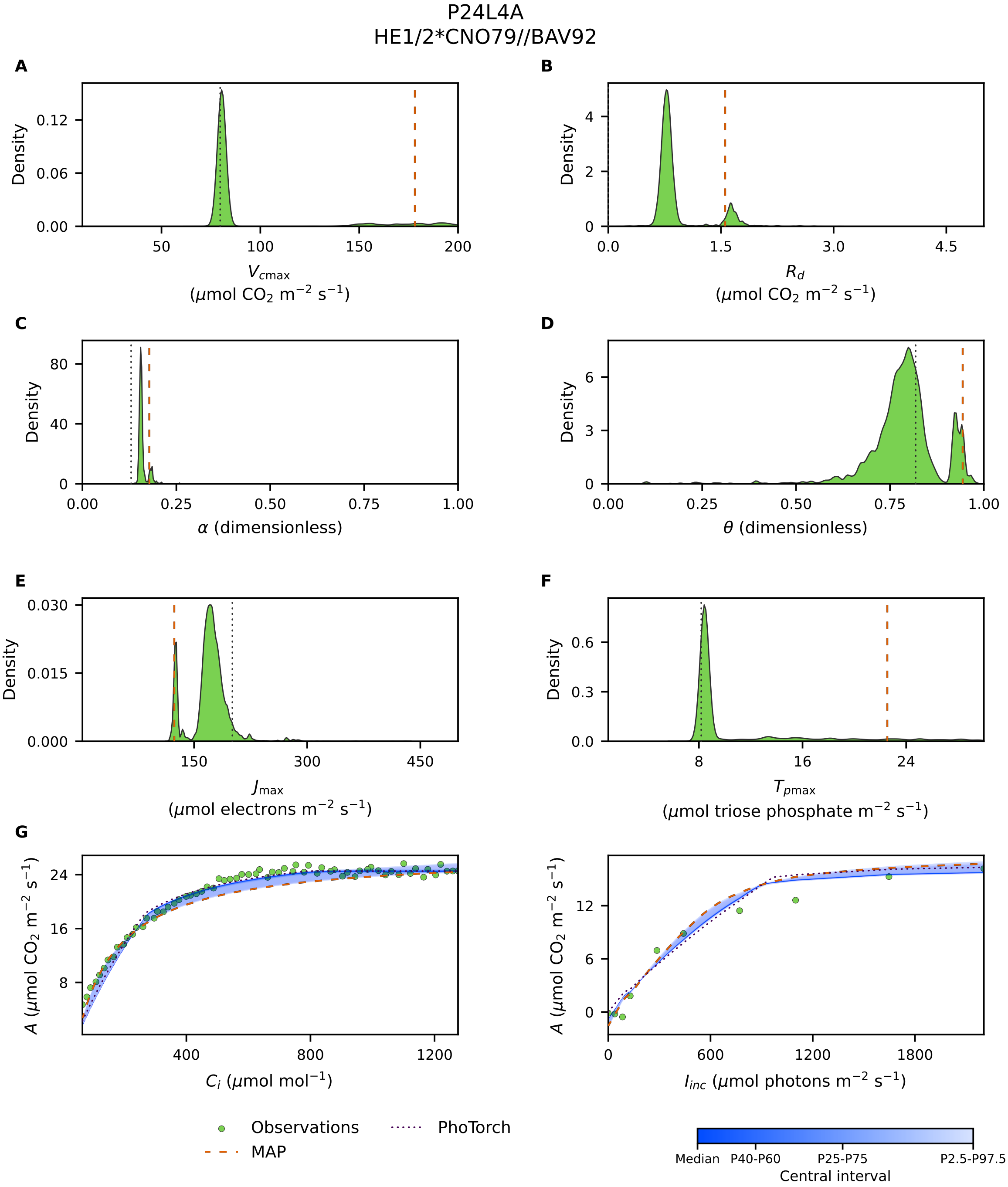


Figure S27: **Joint estimation of six photosynthetic parameters for wheat cultivar HE1/2*CNO79//BAV92, plant `P24L4A`, using PhotoBayes and PhoTorch.** Both methods use the same RACiR $CO_2$-response and light-response observations. The joint maximum a posteriori (MAP) estimate is the retained PhotoBayes parameter vector with the highest posterior density. **A:** Marginal posterior probability density function (PDF) of $V_{c\,\mathrm{max}}$. **B:** Marginal posterior PDF of $R_d$. **C:** Marginal posterior PDF of $\alpha$. **D:** Marginal posterior PDF of $\theta$. **E:** Marginal posterior PDF of $J_{\mathrm{max}}$. **F:** Marginal posterior PDF of $T_{p\,\mathrm{max}}$. For all marginal PDFs (panels A to F), the green density shows the PhotoBayes posterior, the orange dashed vertical line marks the corresponding parameter coordinate of the joint MAP estimate, and the dark gray dotted vertical line marks the PhoTorch estimate. **G:** Fitted $CO_2$ response (left) and light response (right). Green circles represent the experimental observations, orange dashed curves show predictions from the joint MAP estimate, and violet dotted curves show the PhoTorch fits. Blue shading shows pointwise posterior response intervals calculated from 10,000 joint posterior draws, with darker shading indicating narrower central intervals and outer boundaries enclosing the central 95% (P2.5–P97.5). PhoTorch is represented by a single fitted curve without an uncertainty band.

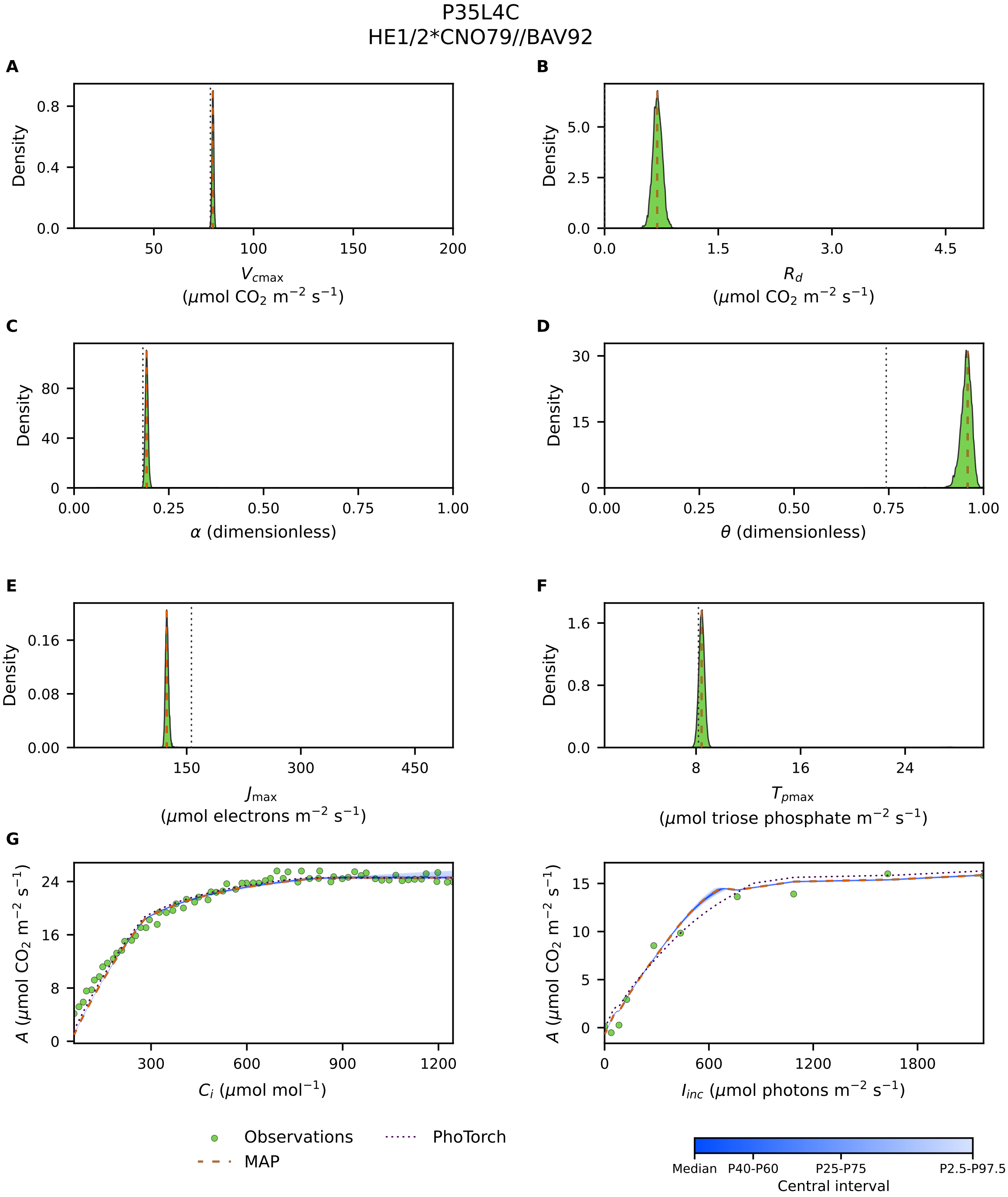


Figure S28: **Joint estimation of six photosynthetic parameters for wheat cultivar HE1/2*CNO79//BAV92, plant `P35L4C`, using PhotoBayes and PhoTorch.** Both methods use the same RACiR $CO_2$-response and light-response observations. The joint maximum a posteriori (MAP) estimate is the retained PhotoBayes parameter vector with the highest posterior density. **A:** Marginal posterior probability density function (PDF) of $V_{c\,\mathrm{max}}$. **B:** Marginal posterior PDF of $R_d$. **C:** Marginal posterior PDF of $\alpha$. **D:** Marginal posterior PDF of $\theta$. **E:** Marginal posterior PDF of $J_{\mathrm{max}}$. **F:** Marginal posterior PDF of $T_{p\,\mathrm{max}}$. For all marginal PDFs (panels A to F), the green density shows the PhotoBayes posterior, the orange dashed vertical line marks the corresponding parameter coordinate of the joint MAP estimate, and the dark gray dotted vertical line marks the PhoTorch estimate. **G:** Fitted $CO_2$ response (left) and light response (right). Green circles represent the experimental observations, orange dashed curves show predictions from the joint MAP estimate, and violet dotted curves show the PhoTorch fits. Blue shading shows pointwise posterior response intervals calculated from 10,000 joint posterior draws, with darker shading indicating narrower central intervals and outer boundaries enclosing the central 95% (P2.5–P97.5). PhoTorch is represented by a single fitted curve without an uncertainty band.

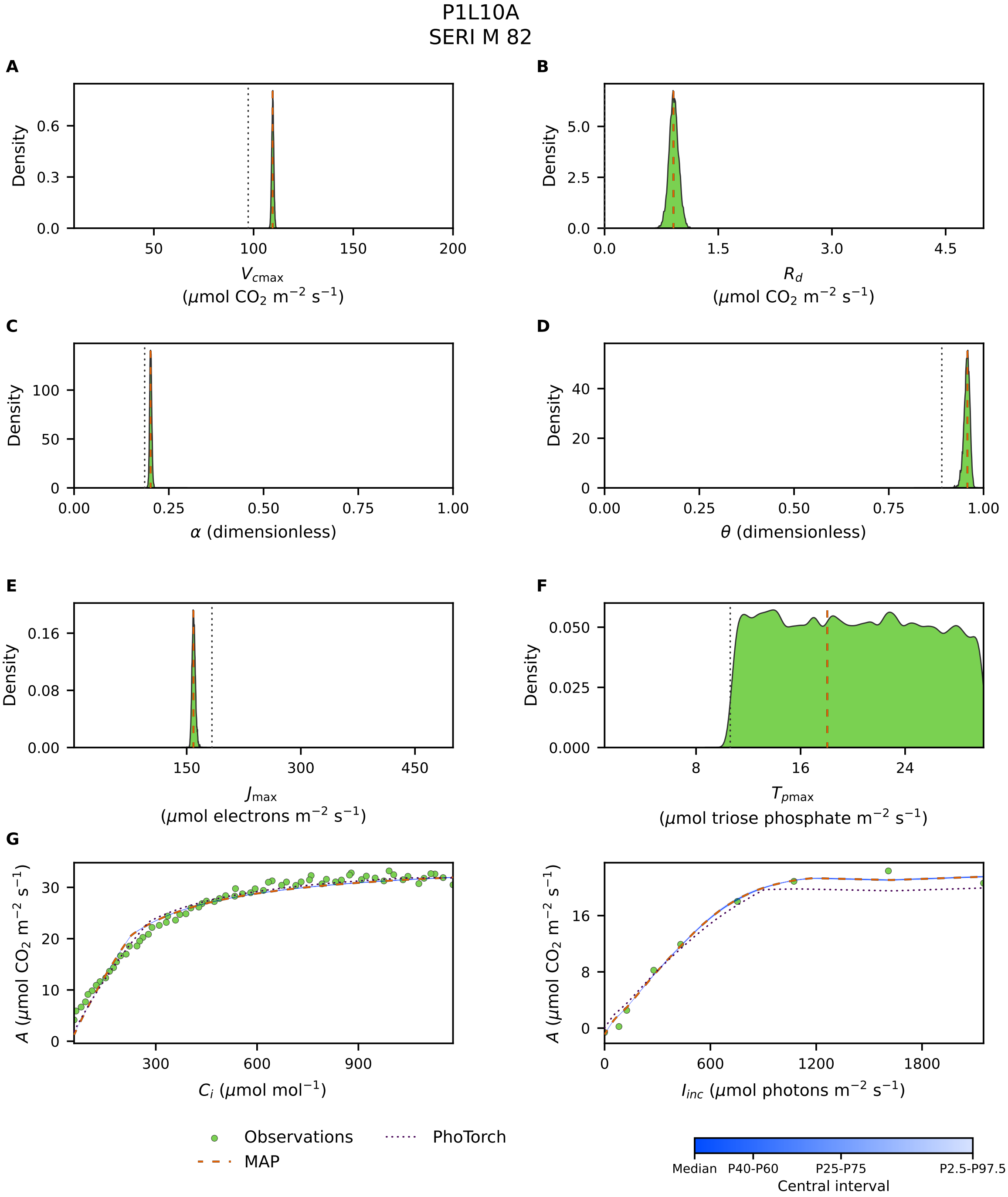



Figure S29: **Joint estimation of six photosynthetic parameters for wheat cultivar SERI M 82, plant `P1L10A`, using PhotoBayes and PhoTorch.** Both methods use the same RACiR $CO_2$-response and light-response observations. The joint maximum a posteriori (MAP) estimate is the retained PhotoBayes parameter vector with the highest posterior density. **A:** Marginal posterior probability density function (PDF) of $V_{c\,\mathrm{max}}$. **B:** Marginal posterior PDF of $R_d$. **C:** Marginal posterior PDF of $\alpha$. **D:** Marginal posterior PDF of $\theta$. **E:** Marginal posterior PDF of $J_{\mathrm{max}}$. **F:** Marginal posterior PDF of $T_{p\,\mathrm{max}}$. For all marginal PDFs (panels A to F), the green density shows the PhotoBayes posterior, the orange dashed vertical line marks the corresponding parameter coordinate of the joint MAP estimate, and the dark gray dotted vertical line marks the PhoTorch estimate. **G:** Fitted $CO_2$ response (left) and light response (right). Green circles represent the experimental observations, orange dashed curves show predictions from the joint MAP estimate, and violet dotted curves show the PhoTorch fits. Blue shading shows pointwise posterior response intervals calculated from 10,000 joint posterior draws, with darker shading indicating narrower central intervals and outer boundaries enclosing the central 95% (P2.5–P97.5). PhoTorch is represented by a single fitted curve without an uncertainty band.

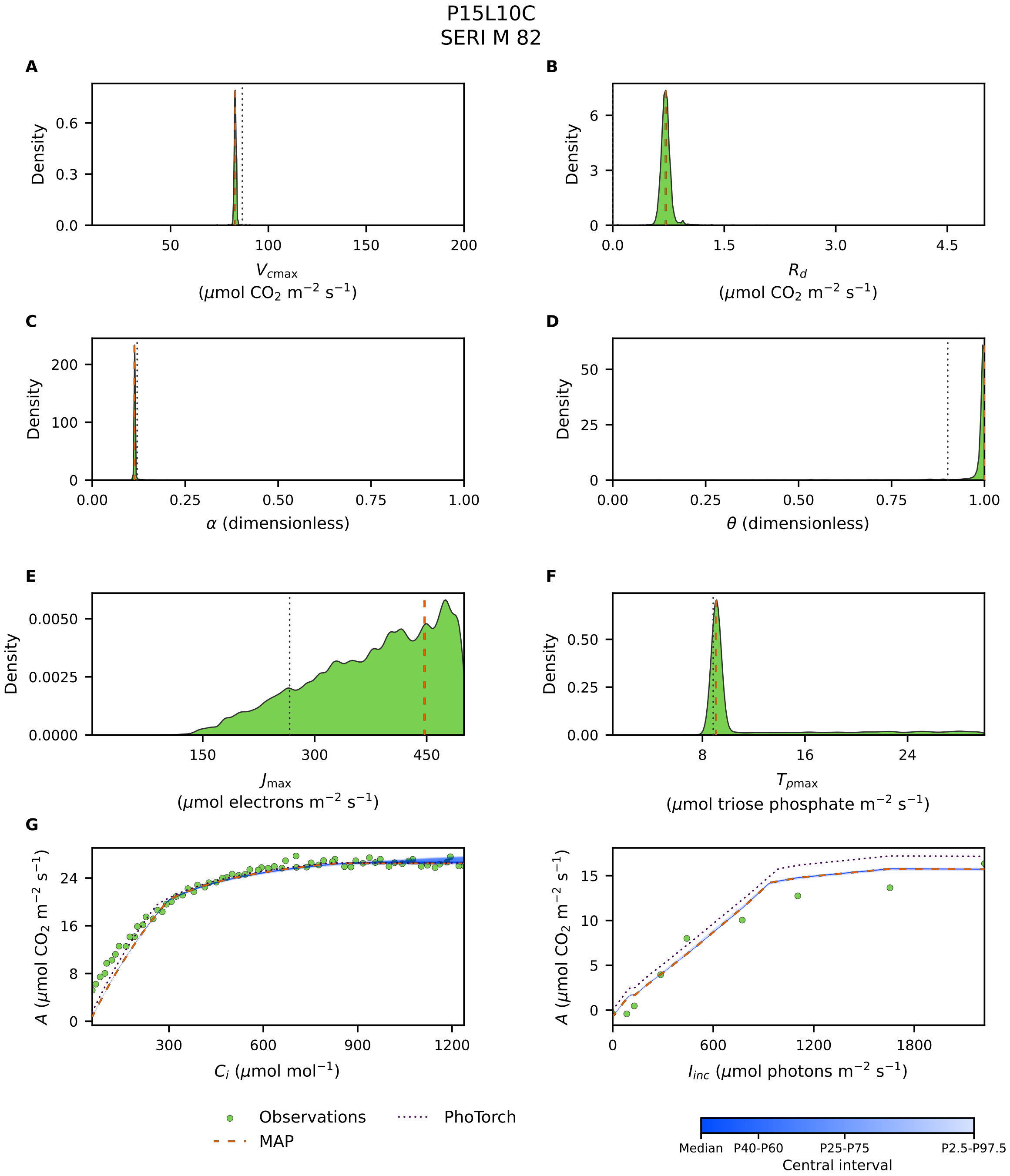


Figure S30: **Joint estimation of six photosynthetic parameters for wheat cultivar SERI M 82, plant `P15L10C`, using PhotoBayes and PhoTorch.** Both methods use the same RACiR $CO_2$-response and light-response observations. The joint maximum a posteriori (MAP) estimate is the retained PhotoBayes parameter vector with the highest posterior density. **A:** Marginal posterior probability density function (PDF) of $V_{c\max}$. **B:** Marginal posterior PDF of $R_d$. **C:** Marginal posterior PDF of $\alpha$. **D:** Marginal posterior PDF of $\theta$. **E:** Marginal posterior PDF of $J_{\max}$. **F:** Marginal posterior PDF of $T_{p\max}$. For all marginal PDFs (panels A to F), the green density shows the PhotoBayes posterior, the orange dashed vertical line marks the corresponding parameter coordinate of the joint MAP estimate, and the dark gray dotted vertical line marks the PhoTorch estimate. **G:** Fitted $CO_2$ response (left) and light response (right). Green circles represent the experimental observations, orange dashed curves show predictions from the joint MAP estimate, and violet dotted curves show the PhoTorch fits. Blue shading shows pointwise posterior response intervals calculated from 10,000 joint posterior draws, with darker shading indicating narrower central intervals and outer boundaries enclosing the central 95% (P2.5–P97.5). PhoTorch is represented by a single fitted curve without an uncertainty band.

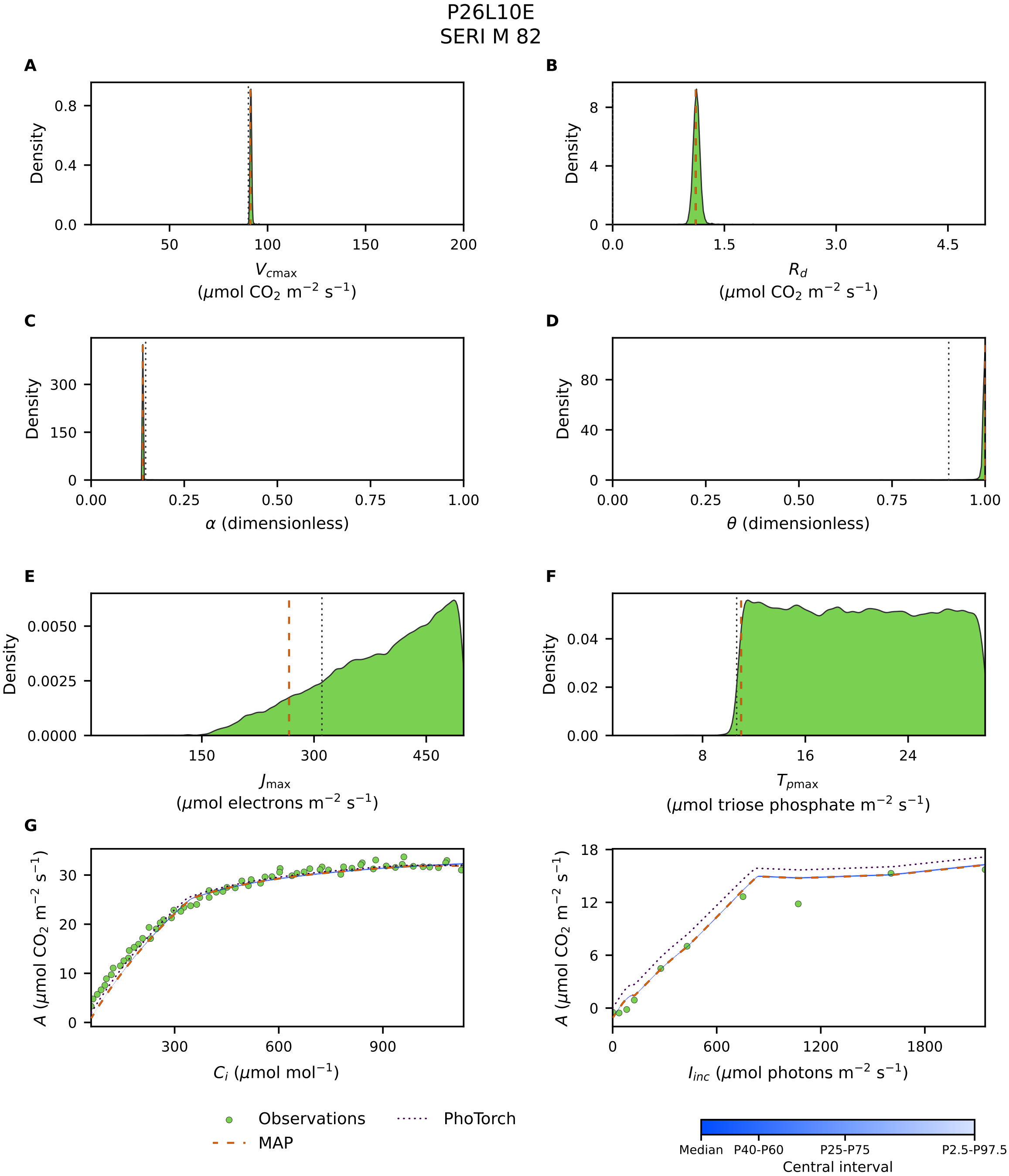


Figure S31: **Joint estimation of six photosynthetic parameters for wheat cultivar SERI M 82, plant `P26L10E`, using PhotoBayes and PhoTorch.** Both methods use the same RACiR $CO_2$-response and light-response observations. The joint maximum a posteriori (MAP) estimate is the retained PhotoBayes parameter vector with the highest posterior density. **A:** Marginal posterior probability density function (PDF) of $V_{c\max}$. **B:** Marginal posterior PDF of $R_d$. **C:** Marginal posterior PDF of $\alpha$. **D:** Marginal posterior PDF of $\theta$. **E:** Marginal posterior PDF of $J_{\max}$. **F:** Marginal posterior PDF of $T_{p\max}$. For all marginal PDFs (panels A to F), the green density shows the PhotoBayes posterior, the orange dashed vertical line marks the corresponding parameter coordinate of the joint MAP estimate, and the dark gray dotted vertical line marks the PhoTorch estimate. **G:** Fitted $CO_2$ response (left) and light response (right). Green circles represent the experimental observations, orange dashed curves show predictions from the joint MAP estimate, and violet dotted curves show the PhoTorch fits. Blue shading shows pointwise posterior response intervals calculated from 10,000 joint posterior draws, with darker shading indicating narrower central intervals and outer boundaries enclosing the central 95% (P2.5–P97.5). PhoTorch is represented by a single fitted curve without an uncertainty band.

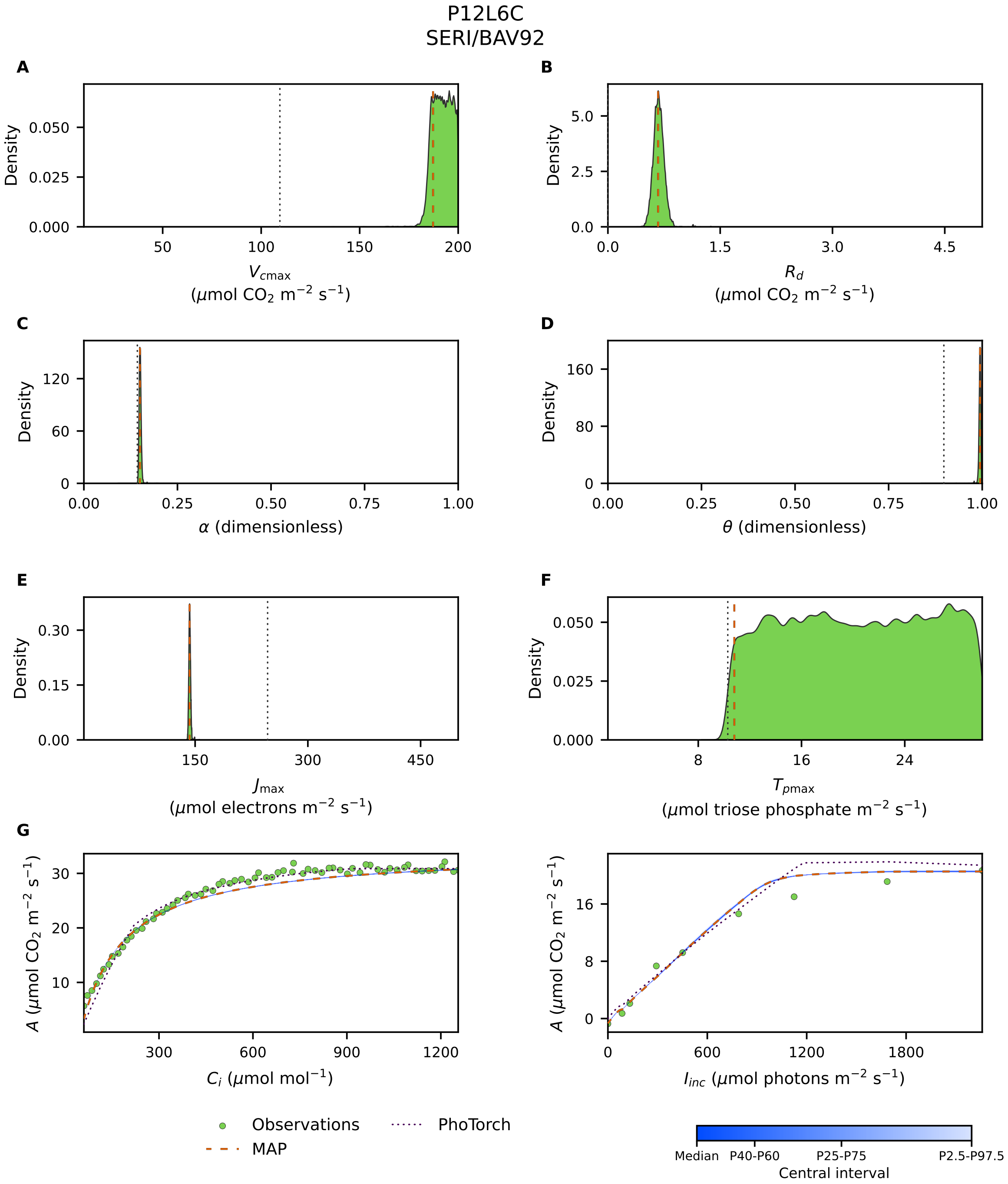


Figure S32: **Joint estimation of six photosynthetic parameters for wheat cultivar SERI/BAV92, plant `P12L6C`, using PhotoBayes and PhoTorch.** Both methods use the same RACiR $CO_2$-response and light-response observations. The joint maximum a posteriori (MAP) estimate is the retained PhotoBayes parameter vector with the highest posterior density. **A:** Marginal posterior probability density function (PDF) of $V_{c\max}$. **B:** Marginal posterior PDF of $R_d$. **C:** Marginal posterior PDF of $\alpha$. **D:** Marginal posterior PDF of $\theta$. **E:** Marginal posterior PDF of $J_{\max}$. **F:** Marginal posterior PDF of $T_{p\max}$. For all marginal PDFs (panels A to F), the green density shows the PhotoBayes posterior, the orange dashed vertical line marks the corresponding parameter coordinate of the joint MAP estimate, and the dark gray dotted vertical line marks the PhoTorch estimate. **G:** Fitted $CO_2$ response (left) and light response (right). Green circles represent the experimental observations, orange dashed curves show predictions from the joint MAP estimate, and violet dotted curves show the PhoTorch fits. Blue shading shows pointwise posterior response intervals calculated from 10,000 joint posterior draws, with darker shading indicating narrower central intervals and outer boundaries enclosing the central 95% (P2.5–P97.5). PhoTorch is represented by a single fitted curve without an uncertainty band.

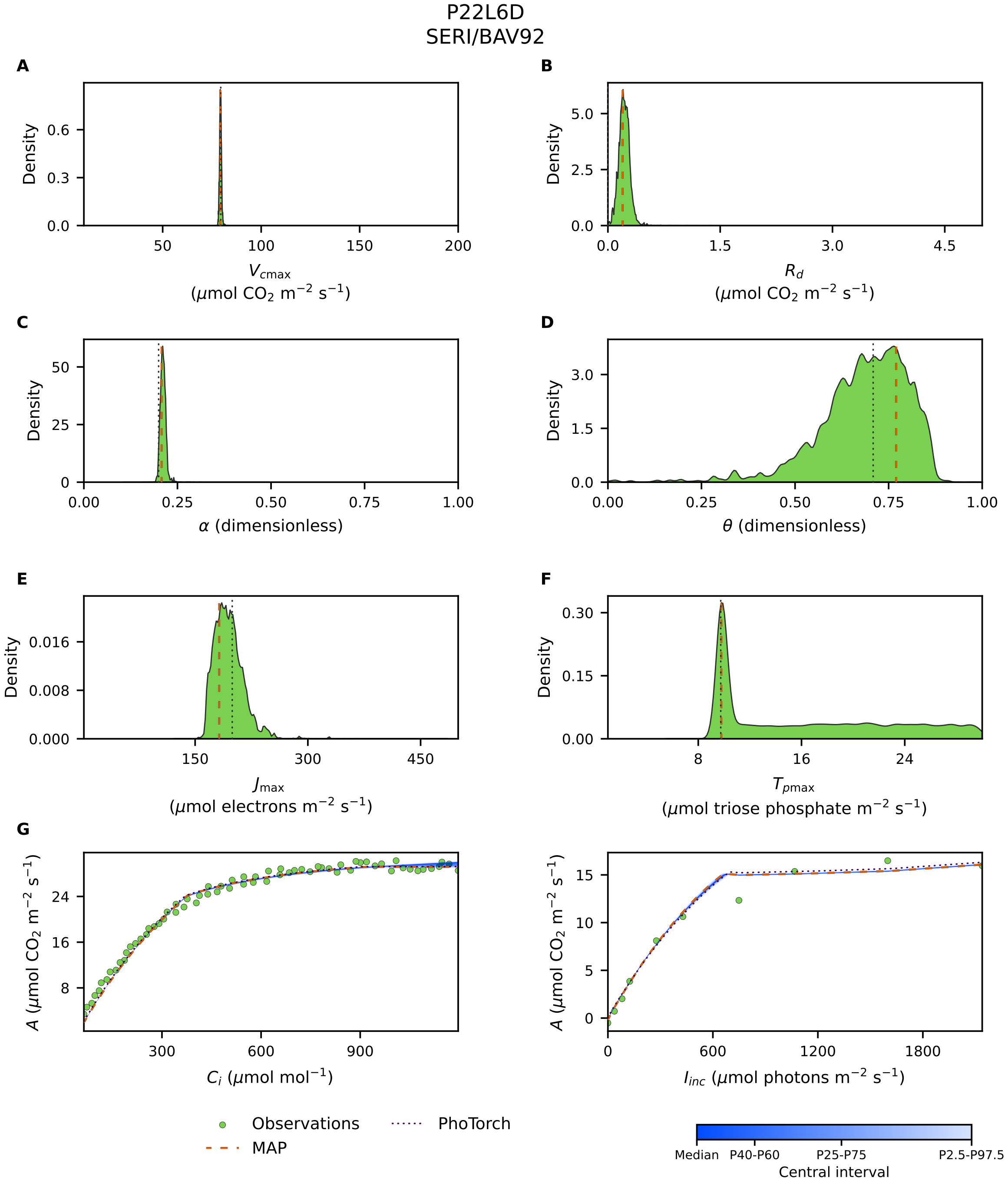


Figure S33: **Joint estimation of six photosynthetic parameters for wheat cultivar SERI/BAV92, plant `P22L6D`, using PhotoBayes and PhoTorch.** Both methods use the same RACiR $CO_2$-response and light-response observations. The joint maximum a posteriori (MAP) estimate is the retained PhotoBayes parameter vector with the highest posterior density. **A:** Marginal posterior probability density function (PDF) of $V_{c\,\mathrm{max}}$. **B:** Marginal posterior PDF of $R_d$. **C:** Marginal posterior PDF of $\alpha$. **D:** Marginal posterior PDF of $\theta$. **E:** Marginal posterior PDF of $J_{\mathrm{max}}$. **F:** Marginal posterior PDF of $T_{p\,\mathrm{max}}$. For all marginal PDFs (panels A to F), the green density shows the PhotoBayes posterior, the orange dashed vertical line marks the corresponding parameter coordinate of the joint MAP estimate, and the dark gray dotted vertical line marks the PhoTorch estimate. **G:** Fitted $CO_2$ response (left) and light response (right). Green circles represent the experimental observations, orange dashed curves show predictions from the joint MAP estimate, and violet dotted curves show the PhoTorch fits. Blue shading shows pointwise posterior response intervals calculated from 10,000 joint posterior draws, with darker shading indicating narrower central intervals and outer boundaries enclosing the central 95% (P2.5–P97.5). PhoTorch is represented by a single fitted curve without an uncertainty band.

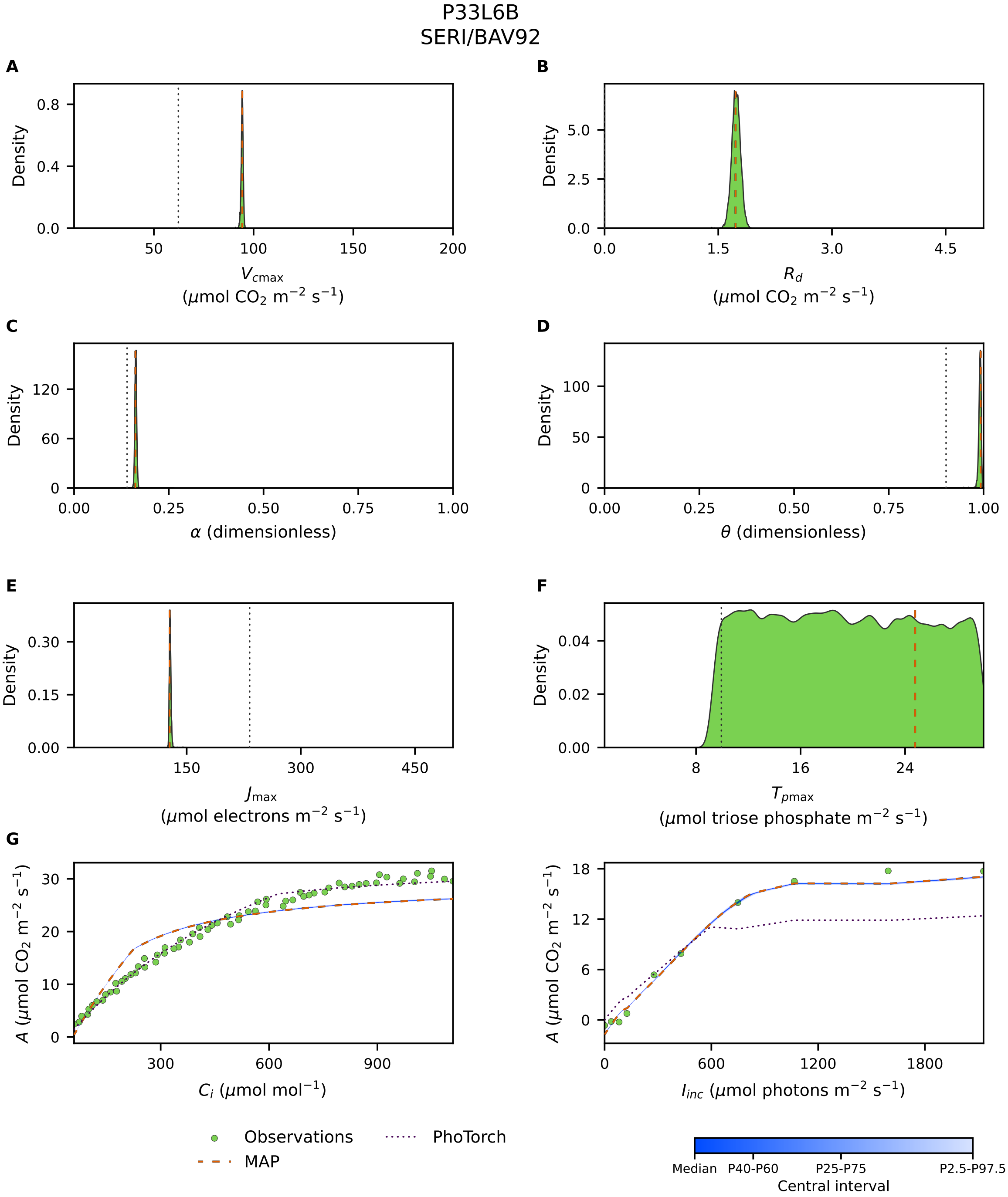


Figure S34: **Joint estimation of six photosynthetic parameters for wheat cultivar SERI/BAV92, plant `P33L6B`, using PhotoBayes and PhoTorch.** Both methods use the same RACiR $CO_2$-response and light-response observations. The joint maximum a posteriori (MAP) estimate is the retained PhotoBayes parameter vector with the highest posterior density. **A:** Marginal posterior probability density function (PDF) of $V_{c\,\mathrm{max}}$. **B:** Marginal posterior PDF of $R_d$. **C:** Marginal posterior PDF of $\alpha$. **D:** Marginal posterior PDF of $\theta$. **E:** Marginal posterior PDF of $J_{\mathrm{max}}$. **F:** Marginal posterior PDF of $T_{p\,\mathrm{max}}$. For all marginal PDFs (panels A to F), the green density shows the PhotoBayes posterior, the orange dashed vertical line marks the corresponding parameter coordinate of the joint MAP estimate, and the dark gray dotted vertical line marks the PhoTorch estimate. **G:** Fitted $CO_2$ response (left) and light response (right). Green circles represent the experimental observations, orange dashed curves show predictions from the joint MAP estimate, and violet dotted curves show the PhoTorch fits. Blue shading shows pointwise posterior response intervals calculated from 10,000 joint posterior draws, with darker shading indicating narrower central intervals and outer boundaries enclosing the central 95% (P2.5–P97.5). PhoTorch is represented by a single fitted curve without an uncertainty band.

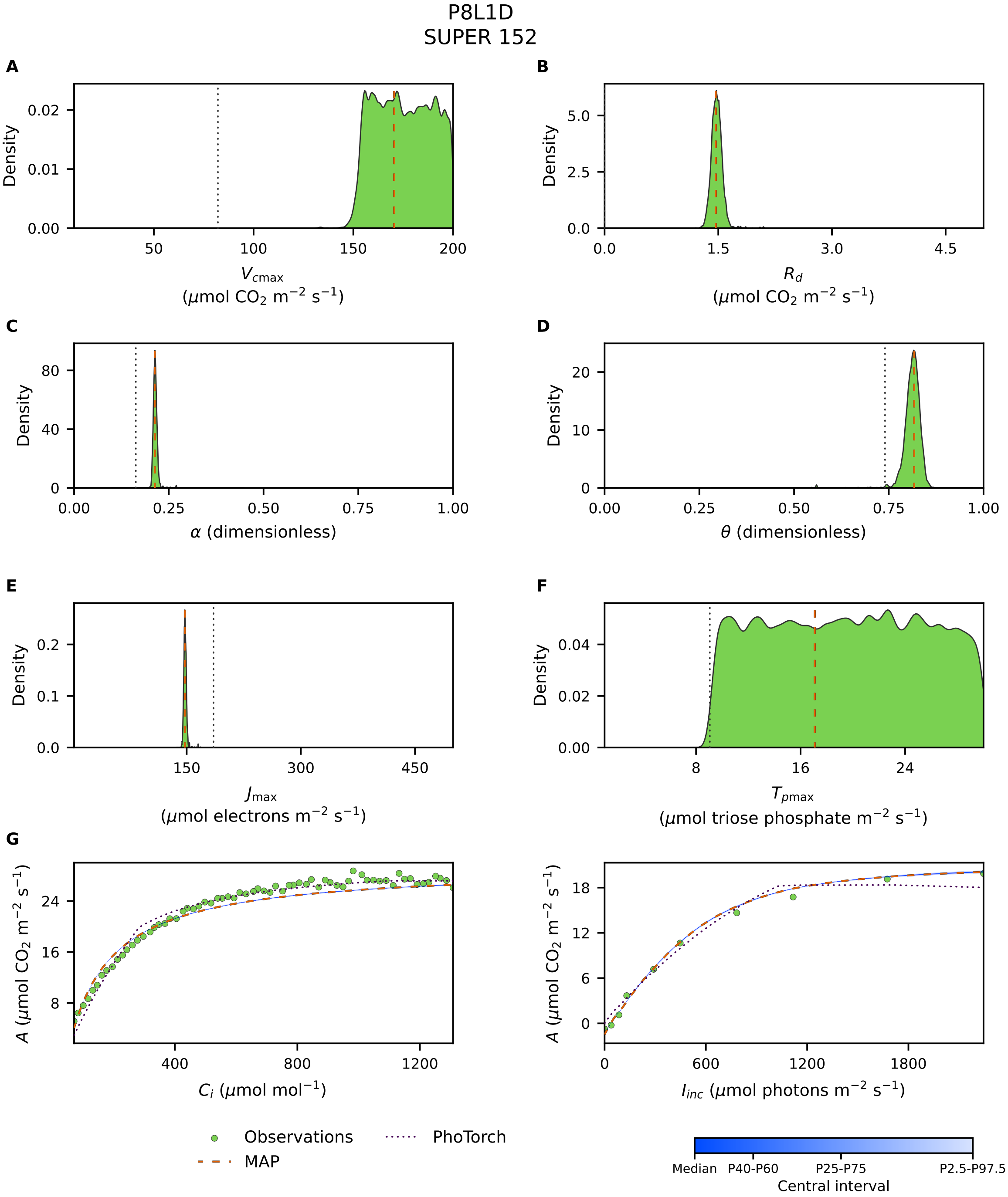



Figure S35: **Joint estimation of six photosynthetic parameters for wheat cultivar SUPER 152, plant `P8L1D`, using PhotoBayes and PhoTorch.** Both methods use the same RACiR $CO_2$-response and light-response observations. The joint maximum a posteriori (MAP) estimate is the retained PhotoBayes parameter vector with the highest posterior density. **A:** Marginal posterior probability density function (PDF) of $V_{c\,\mathrm{max}}$. **B:** Marginal posterior PDF of $R_d$. **C:** Marginal posterior PDF of $\alpha$. **D:** Marginal posterior PDF of $\theta$. **E:** Marginal posterior PDF of $J_{\mathrm{max}}$. **F:** Marginal posterior PDF of $T_{p\,\mathrm{max}}$. For all marginal PDFs (panels A to F), the green density shows the PhotoBayes posterior, the orange dashed vertical line marks the corresponding parameter coordinate of the joint MAP estimate, and the dark gray dotted vertical line marks the PhoTorch estimate. **G:** Fitted $CO_2$ response (left) and light response (right). Green circles represent the experimental observations, orange dashed curves show predictions from the joint MAP estimate, and violet dotted curves show the PhoTorch fits. Blue shading shows pointwise posterior response intervals calculated from 10,000 joint posterior draws, with darker shading indicating narrower central intervals and outer boundaries enclosing the central 95% (P2.5–P97.5). PhoTorch is represented by a single fitted curve without an uncertainty band.

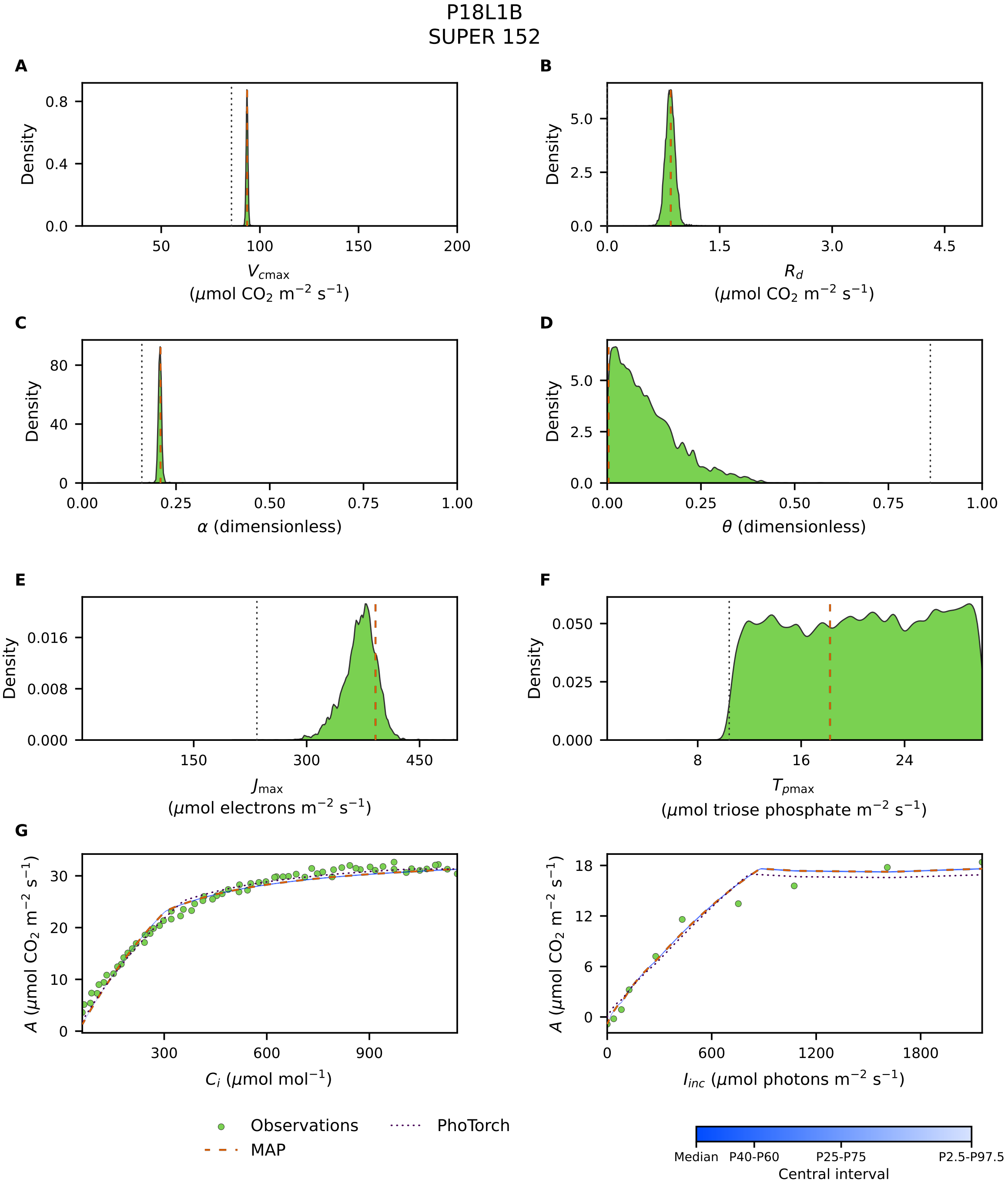


Figure S36: **Joint estimation of six photosynthetic parameters for wheat cultivar SUPER 152, plant `P18L1B`, using PhotoBayes and PhoTorch.** Both methods use the same RACiR $CO_2$-response and light-response observations. The joint maximum a posteriori (MAP) estimate is the retained PhotoBayes parameter vector with the highest posterior density. **A:** Marginal posterior probability density function (PDF) of $V_{c\max}$. **B:** Marginal posterior PDF of $R_d$. **C:** Marginal posterior PDF of $\alpha$. **D:** Marginal posterior PDF of $\theta$. **E:** Marginal posterior PDF of $J_{\max}$. **F:** Marginal posterior PDF of $T_{p\max}$. For all marginal PDFs (panels A to F), the green density shows the PhotoBayes posterior, the orange dashed vertical line marks the corresponding parameter coordinate of the joint MAP estimate, and the dark gray dotted vertical line marks the PhoTorch estimate. **G:** Fitted $CO_2$ response (left) and light response (right). Green circles represent the experimental observations, orange dashed curves show predictions from the joint MAP estimate, and violet dotted curves show the PhoTorch fits. Blue shading shows pointwise posterior response intervals calculated from 10,000 joint posterior draws, with darker shading indicating narrower central intervals and outer boundaries enclosing the central 95% (P2.5–P97.5). PhoTorch is represented by a single fitted curve without an uncertainty band.

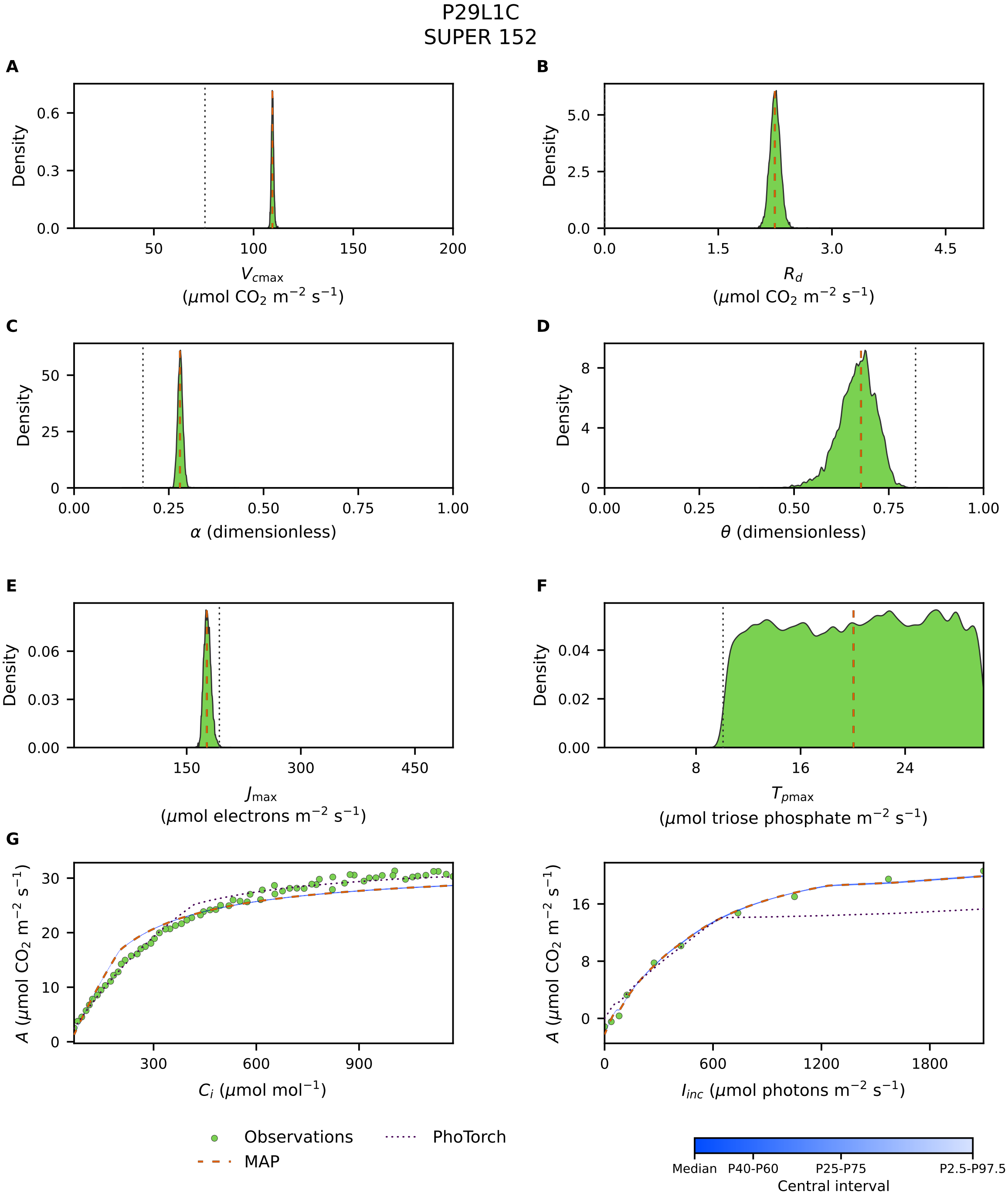


Figure S37: **Joint estimation of six photosynthetic parameters for wheat cultivar SUPER 152, plant `P29L1C`, using PhotoBayes and PhoTorch.** Both methods use the same RACiR $CO_2$-response and light-response observations. The joint maximum a posteriori (MAP) estimate is the retained PhotoBayes parameter vector with the highest posterior density. **A:** Marginal posterior probability density function (PDF) of $V_{c\,\mathrm{max}}$. **B:** Marginal posterior PDF of $R_d$. **C:** Marginal posterior PDF of $\alpha$. **D:** Marginal posterior PDF of $\theta$. **E:** Marginal posterior PDF of $J_{\mathrm{max}}$. **F:** Marginal posterior PDF of $T_{p\,\mathrm{max}}$. For all marginal PDFs (panels A to F), the green density shows the PhotoBayes posterior, the orange dashed vertical line marks the corresponding parameter coordinate of the joint MAP estimate, and the dark gray dotted vertical line marks the PhoTorch estimate. **G:** Fitted $CO_2$ response (left) and light response (right). Green circles represent the experimental observations, orange dashed curves show predictions from the joint MAP estimate, and violet dotted curves show the PhoTorch fits. Blue shading shows pointwise posterior response intervals calculated from 10,000 joint posterior draws, with darker shading indicating narrower central intervals and outer boundaries enclosing the central 95% (P2.5–P97.5). PhoTorch is represented by a single fitted curve without an uncertainty band.

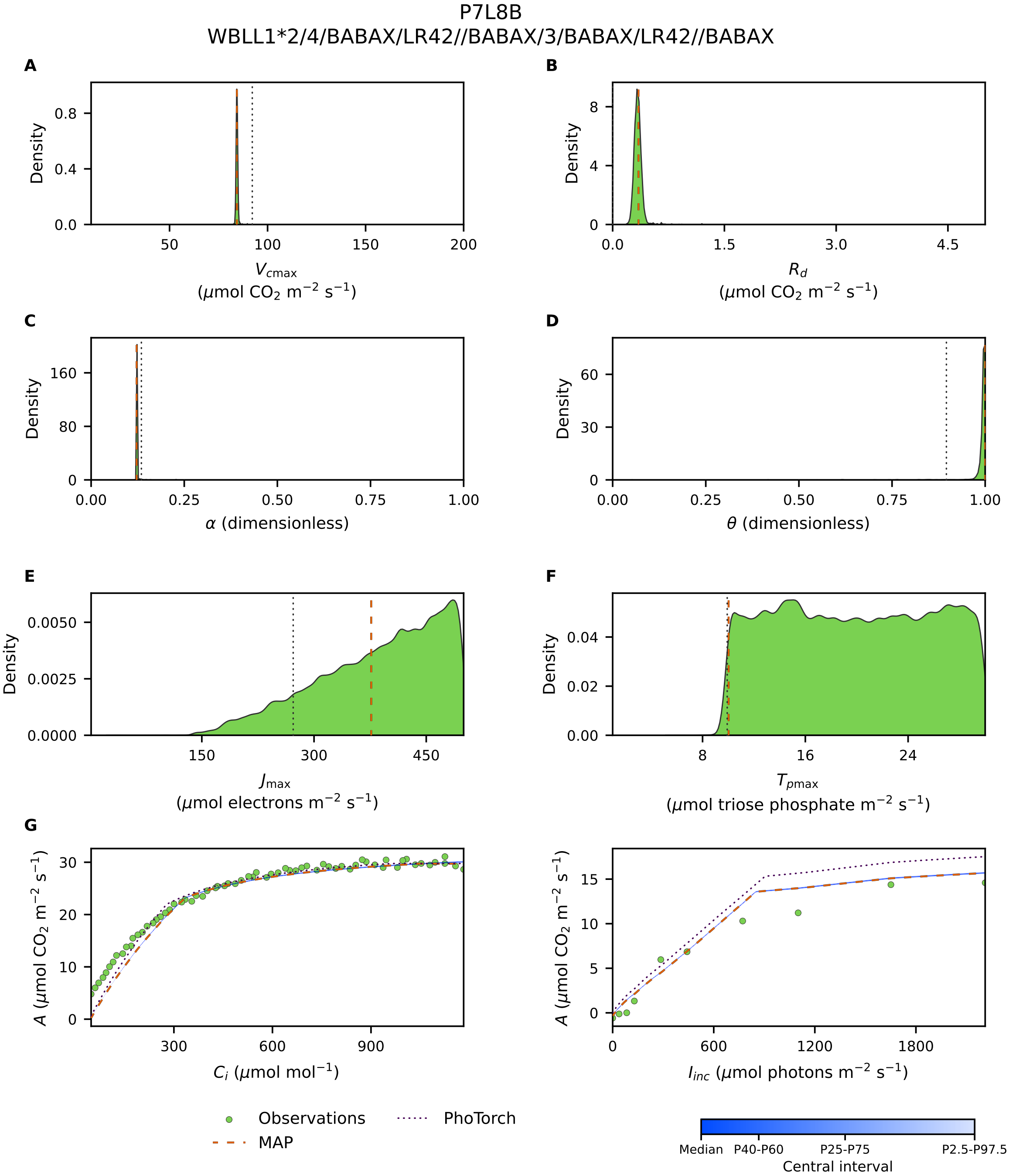



Figure S38: **Joint estimation of six photosynthetic parameters for wheat cultivar WBLL1*2/4/BABAX/LR42//BABAX/3/BABAX/LR42//BABAX, plant `P7L8B`, using PhotoBayes and PhoTorch.** Both methods use the same RACiR $CO_2$-response and light-response observations. The joint maximum a posteriori (MAP) estimate is the retained PhotoBayes parameter vector with the highest posterior density. **A:** Marginal posterior probability density function (PDF) of $V_{c\max}$. **B:** Marginal posterior PDF of $R_d$. **C:** Marginal posterior PDF of $\alpha$. **D:** Marginal posterior PDF of $\theta$. **E:** Marginal posterior PDF of $J_{\max}$. **F:** Marginal posterior PDF of $T_{p\max}$. For all marginal PDFs (panels A to F), the green density shows the PhotoBayes posterior, the orange dashed vertical line marks the corresponding parameter coordinate of the joint MAP estimate, and the dark gray dotted vertical line marks the PhoTorch estimate. **G:** Fitted $CO_2$ response (left) and light response (right). Green circles represent the experimental observations, orange dashed curves show predictions from the joint MAP estimate, and violet dotted curves show the PhoTorch fits. Blue shading shows pointwise posterior response intervals calculated from 10,000 joint posterior draws, with darker shading indicating narrower central intervals and outer boundaries enclosing the central 95% (P2.5–P97.5). PhoTorch is represented by a single fitted curve without an uncertainty band.

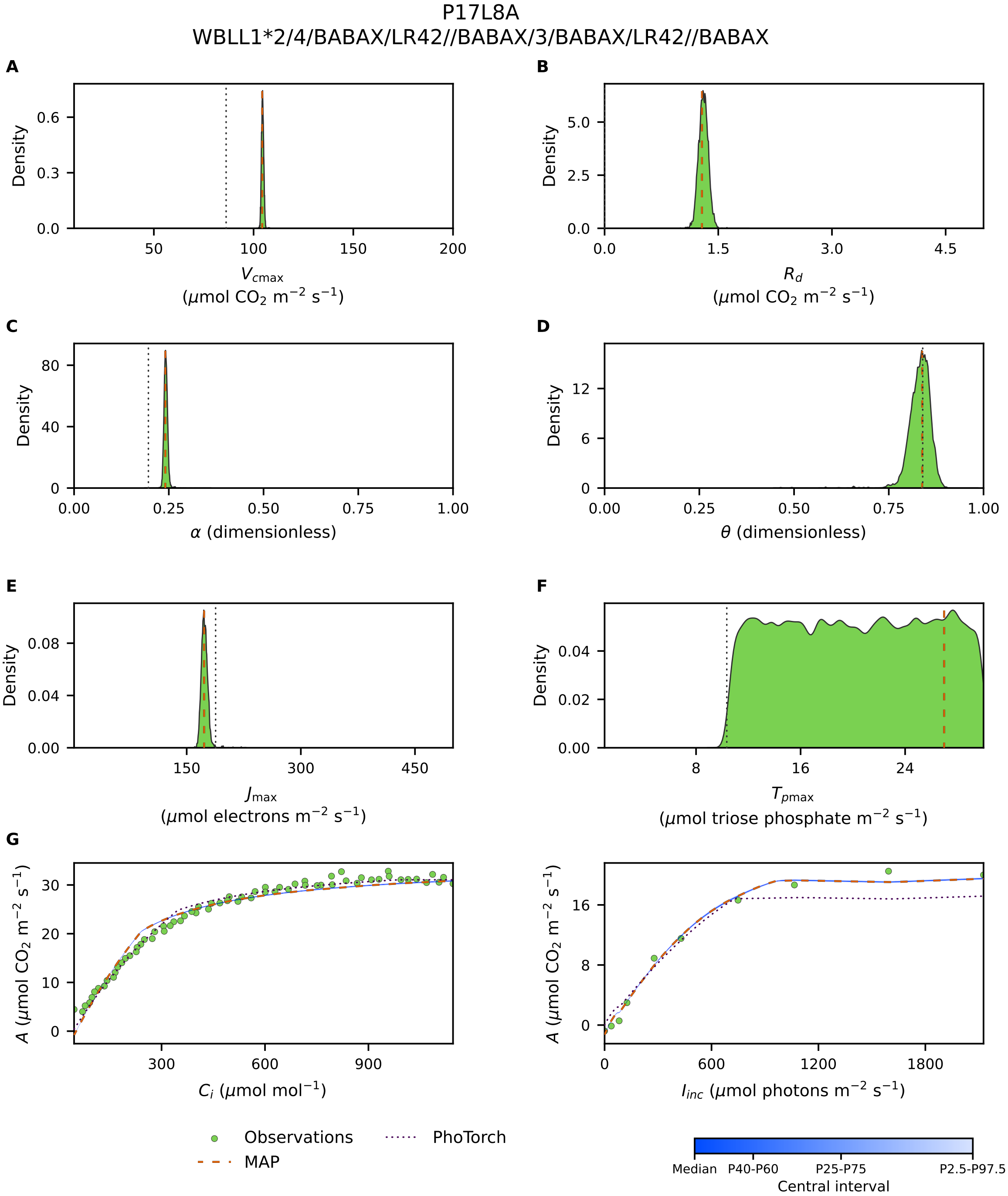



Figure S39: **Joint estimation of six photosynthetic parameters for wheat cultivar WBLL1*2/4/BABAX/LR42//BABAX/3/BABAX/LR42//BABAX, plant `P17L8A`, using PhotoBayes and PhoTorch.** Both methods use the same RACiR $CO_2$-response and light-response observations. The joint maximum a posteriori (MAP) estimate is the retained PhotoBayes parameter vector with the highest posterior density. **A:** Marginal posterior probability density function (PDF) of $V_{c\,max}$. **B:** Marginal posterior PDF of $R_d$. **C:** Marginal posterior PDF of $\alpha$. **D:** Marginal posterior PDF of $\theta$. **E:** Marginal posterior PDF of $J_{max}$. **F:** Marginal posterior PDF of $T_{p\,max}$. For all marginal PDFs (panels A to F), the green density shows the PhotoBayes posterior, the orange dashed vertical line marks the corresponding parameter coordinate of the joint MAP estimate, and the dark gray dotted vertical line marks the PhoTorch estimate. **G:** Fitted $CO_2$ response (left) and light response (right). Green circles represent the experimental observations, orange dashed curves show predictions from the joint MAP estimate, and violet dotted curves show the PhoTorch fits. Blue shading shows pointwise posterior response intervals calculated from 10,000 joint posterior draws, with darker shading indicating narrower central intervals and outer boundaries enclosing the central 95% (P2.5–P97.5). PhoTorch is represented by a single fitted curve without an uncertainty band.

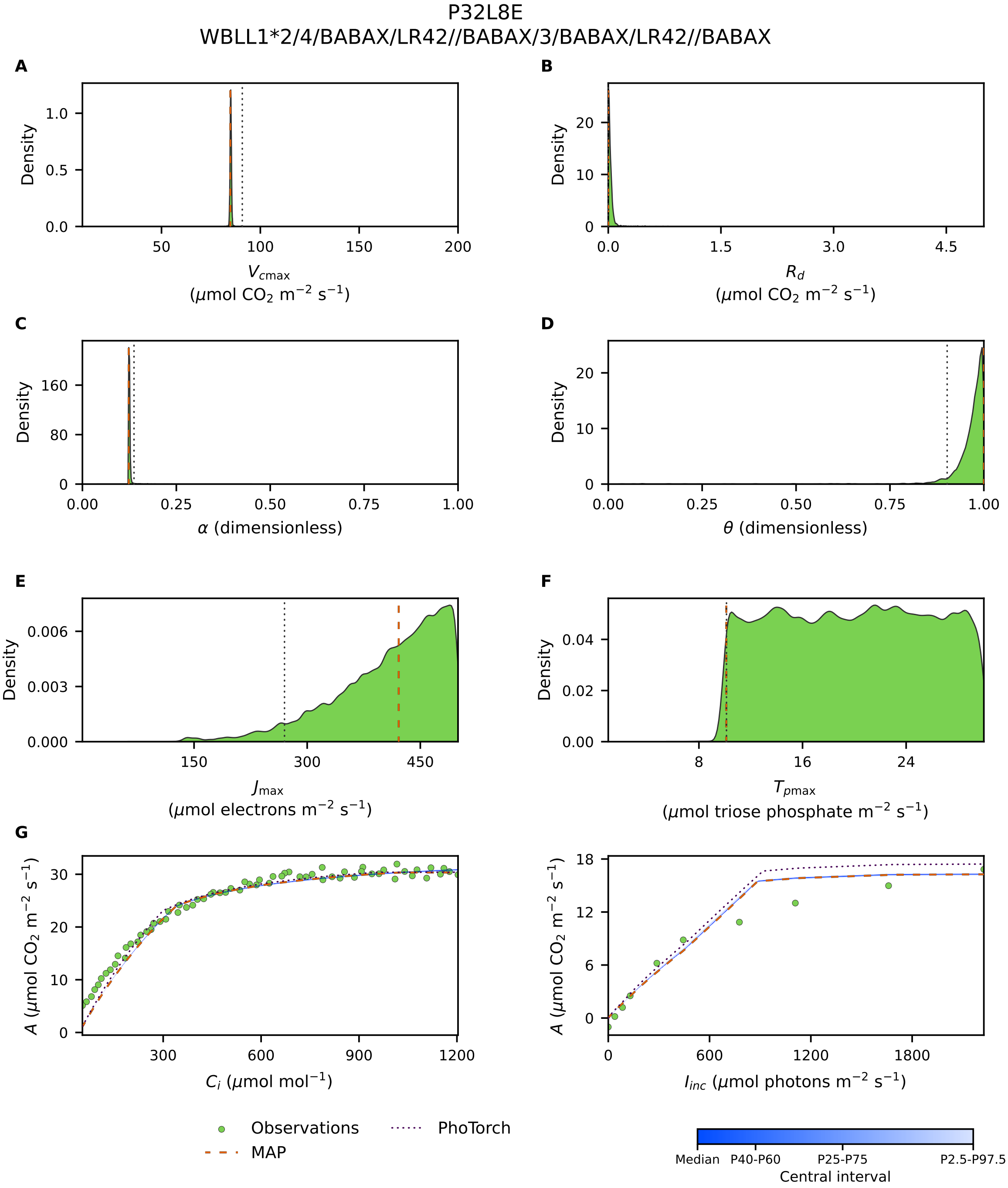


Figure S40: **Joint estimation of six photosynthetic parameters for wheat cultivar WBLL1*2/4/BABAX/LR42//BABAX/3/BABAX/LR42//BABAX, plant `P32L8E`, using PhotoBayes and PhoTorch.** Both methods use the same RACiR $CO_2$-response and light-response observations. The joint maximum a posteriori (MAP) estimate is the retained PhotoBayes parameter vector with the highest posterior density. **A:** Marginal posterior probability density function (PDF) of $V_{c\,\text{max}}$. **B:** Marginal posterior PDF of $R_d$. **C:** Marginal posterior PDF of $\alpha$. **D:** Marginal posterior PDF of $\theta$. **E:** Marginal posterior PDF of $J_{\text{max}}$. **F:** Marginal posterior PDF of $T_{p\,\text{max}}$. For all marginal PDFs (panels A to F), the green density shows the PhotoBayes posterior, the orange dashed vertical line marks the corresponding parameter coordinate of the joint MAP estimate, and the dark gray dotted vertical line marks the PhoTorch estimate. **G:** Fitted $CO_2$ response (left) and light response (right). Green circles represent the experimental observations, orange dashed curves show predictions from the joint MAP estimate, and violet dotted curves show the PhoTorch fits. Blue shading shows pointwise posterior response intervals calculated from 10,000 joint posterior draws, with darker shading indicating narrower central intervals and outer boundaries enclosing the central 95% (P2.5–P97.5). PhoTorch is represented by a single fitted curve without an uncertainty band.
